# Efficient search brings accessible protein design to the laptop

**DOI:** 10.64898/2026.12.06.771165

**Authors:** Thomas J. Fryer, Lena Kiesewetter, Sergey Ovchinnikov, James J. Collins

## Abstract

Designing proteins with new functions could transform biology, medicine and biotechnology, but the computational resources and technical expertise required remain barriers to widespread use. We sought to address both barriers by making protein design efficient enough to run on a laptop and, by focusing on M-series Macs, integrating these methods into a single application, iProteinStudio, with an intuitive graphical interface that requires no programming experience. We reasoned that existing state-of-the-art generative models could be used more efficiently by treating their outputs as starting points for further refinement. By iteratively redesigning sequences, predicting the resulting structures and advancing several of the highest-scoring candidates at each round (beam search), we substantially increased the throughput of protein design. Combining RFdiffusion4 (RFD4-Proteina) with ESMFold2-Full in this way increased design throughput per GPU-hour by a geometric mean of 7.4-fold over native RFD4 sampling across 4 protein targets, as assessed by both ESMFold2-Full and AlphaFold 3 (AF3). Our beam search also outperformed BindCraft2, BoltzGen and Proteina-Complexa by 24–457-fold in AF3-confirmed design throughput. Beam search also proved useful for challenging design problems, yielding 18 candidate minibinders against the TNFα trimer that passed both predictors, whereas RFD4’s native beam search and the three other pipelines yielded none. This efficiency enabled us to obtain 241 candidate PD-L1 binders per workflow hour on a MacBook Pro that passed both predictors, outperforming the AF3-confirmed native output of BindCraft2 and BoltzGen on NVIDIA RTX 5090 GPUs by 25.8- and 38.2-fold, respectively. We could even design 23 candidate nanobodies against α-bungarotoxin on the laptop that passed both predictors, whereas native sampling, fixed-backbone redesign and iterative refinement yielded none. As our search relies solely on forward passes through pretrained models, the models and selection criteria can be readily exchanged to suit different design problems. We exploited this modularity to design candidate binders against flexible peptide tags, specific allergen epitopes and small molecules, and to investigate binding-site preorganisation. iProteinStudio combines efficient search, an integrated graphical interface and AI-assisted tools to support protein design on a laptop.

## Introduction

Designing proteins with new functions should ultimately be as routine as designing DNA constructs. The ability to specify the properties of a protein and design a sequence to fulfil them would change how we approach problems in biology, medicine and biotechnology. Recent advances in generative protein design have brought us closer to this possibility, enabling the design of proteins that recognise other proteins, small molecules and nucleic acids, as well as the scaffolding of complex binding and catalytic sites [1,2,3,4,5,6]. However, the computational resources and technical expertise required to use these methods remain barriers to their widespread adoption.

Protein design can still require substantial amounts of computation. For example, the BoltzGen study generated 60,000 nanobodies and 60,000 other protein binders for each of 10 novel targets [7]. At the reported runtime for a representative complex of 200 total residues, generating backbones, designing their sequences and refolding 60,000 candidates would require approximately 720 A100 GPU-hours, equivalent to about US$1,400 at the rental rate used here. Higher-compute ESMFold2 design campaigns reported approximately 2,400 and 7,700 H100 GPU-hours per target for minibinders and single-chain antibody fragments, respectively [8], equivalent to approximately US$10,300 and US$33,000 [9]. These illustrative estimates cover inference alone and use October 2026 rental rates (Supplementary Note 2). Although such campaigns demonstrate what is possible with large compute budgets, they are difficult to accommodate routinely in many laboratories.

We asked whether proteins could be designed more efficiently using existing models. Generative models such as RFdiffusion3 and RFdiffusion4 can rapidly generate protein structures around a specified binding site [3,5], whilst advances in structure prediction enable increasingly accurate assessment of the sequences designed to adopt these structures [10,11,12]. In a generate-and-filter pipeline, designs that do not meet the filtering criteria are typically discarded. Yet a low-confidence prediction need not mean that the starting structure has no potential: redesigning its sequence and allowing the backbone to adapt might yield a much better design. We wanted to determine when it would be more computationally efficient to improve existing designs than to generate new ones.

The joint optimisation of sequence and structure can be achieved through gradient-based methods, such as mBER, Germinal, BindCraft2 and BoltzDesign1 [13,14,15,16], or through repeated cycles of sequence design and structure prediction. Protein Hunter demonstrated that structures hallucinated by a structure predictor could be improved by such cycling [4]; neural iterative selection–expansion (NISE) used predicted ligand binding confidence to guide the design of experimentally validated drug-binding proteins [17]. The benefits of these approaches need not be tied to the models with which they were originally developed. Furthermore, rather than advancing a single sequence at each round of redesign, retaining several promising alternatives might allow us to explore more of the sequence and structure space accessible from an individual starting backbone. Such downstream search complements approaches that search within generative trajectories, such as RFD4-Proteina and Proteina-Complexa, and gradient-guided proposal and verification strategies such as ProteoCraft [5,6,18,19].

For this approach to be broadly useful, the criteria used to select designs must be adaptable to the intended function of the protein. De novo binders have already neutralised snake neurotoxins and protected mice from lethal challenge [20], whilst inconsistent application-specific validation [21,22] and documented problems in vendor verification images [23,24] motivate the development of small, sequence-defined alternatives to commercial antibodies. The design requirements can be very different: a therapeutic protein may need to recognise a specific epitope, as illustrated by allergen-specific nanobodies that reduce IgE binding and basophil activation [25], whereas a laboratory reagent may need to recognise a short, flexible peptide. For small molecules conjugated to reporters or solid supports, the design must also account for how the linker exits the binding pocket. We therefore developed a method in which the models used to generate, redesign and predict structures, as well as the criteria used for selection, could be changed independently, without additional model training or the need to differentiate through the predictor.

Alongside improving the efficiency of protein design, we wanted to make these methods accessible to scientists without computational expertise. ColabFold greatly simplified access to structure prediction [26], and ProteinDJ and BinderFlow integrated tools for protein design [27,28]. However, running design pipelines such as BoltzGen and BindCraft locally still involves configuring their software environments and accessing sufficient GPU computing power [7,12]. Recent work has also explored AI-assisted protein engineering and campaign orchestration, including ProteinMCP, T-REX, Chaperone and BindClaw [29,30,31,32]. The computational power and unified memory of recent Apple computers [33,34] led us to investigate whether these advances could be brought together to perform sophisticated design campaigns on a laptop.

Here, we describe iProteinStudio, a native application for Apple silicon that combines efficient protein design with graphical and AI-assisted control of the design process (Fig. 1). We investigate how best to combine existing generative models and structure predictors, and find that beam search, particularly when combining RFdiffusion4 with ESMFold2-Full, substantially increases the rate at which high-confidence designs can be obtained. The gains are sufficient for our laptop-based pipeline to outperform established design workflows running on dedicated GPUs in our computational benchmarks. We explore the utility of these approaches for designing minibinders, nanobodies and small-molecule-binding proteins, and demonstrate how the selection criteria can be tailored to different molecular design problems.

**Figure 1.**
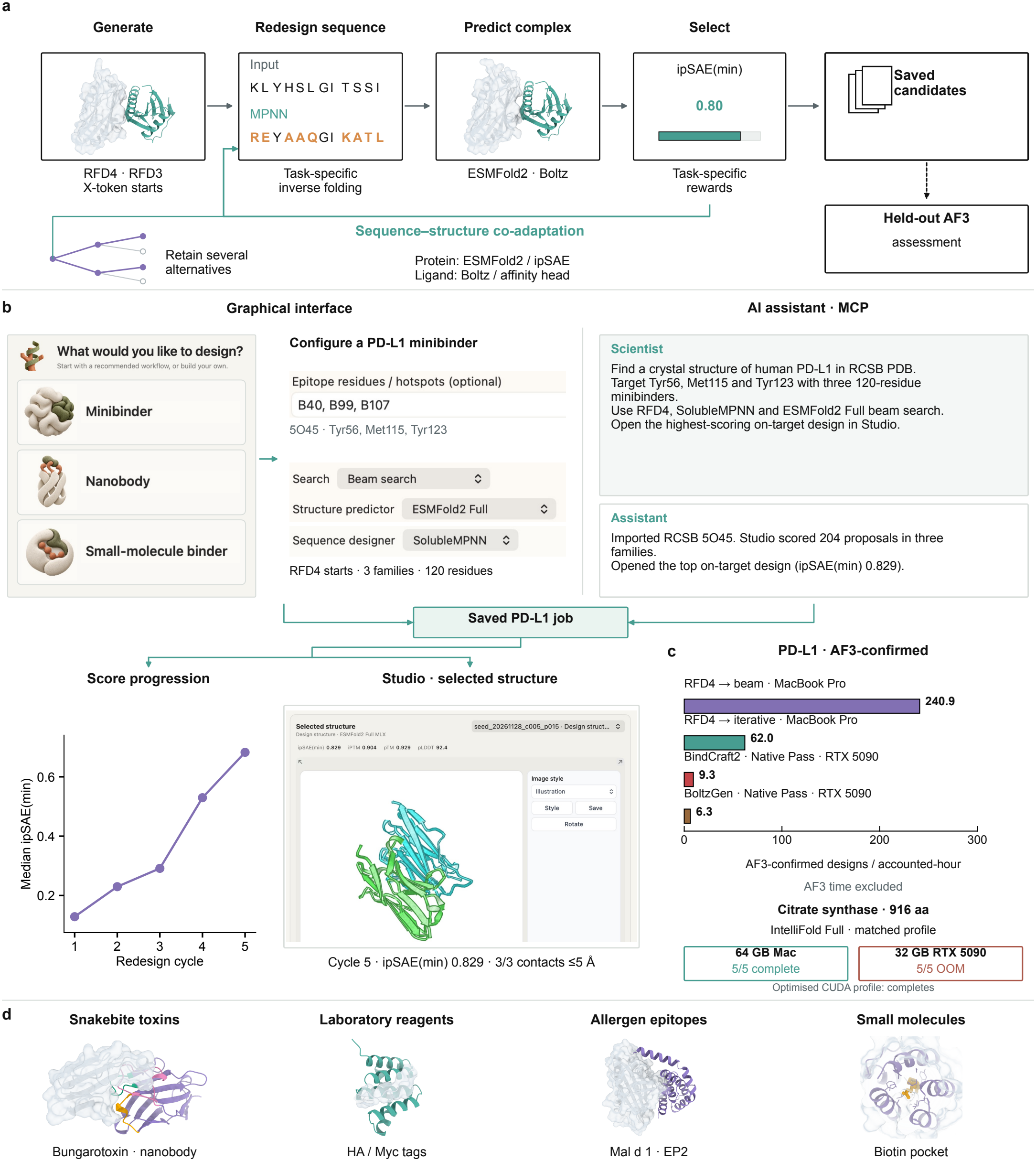
Efficient search and an integrated local platform for protein design. **a,** Modular sequence–structure search, illustrated by a PD-L1 starting design and its first redesigned candidate (copper letters, substitutions). **b,** Native Design presets and graphical controls (left) and an abridged MCP exchange (right) specify the same PD-L1 minibinder workflow. The MCP-submitted job produced 204 proposals in 3 families. The plot shows median ipSAE(min) over 5 cycles; the Studio viewer shows the highest-scoring complex contacting all 3 requested sites (PD-L1, green; minibinder, cyan). **c,** AF3-confirmed PD-L1 design throughput on the MacBook Pro and RTX 5090, and citrate synthase prediction completion or failure with comparable IntelliFold Full settings. The Native Pass rows assess BindCraft2 Accepted designs and BoltzGen native-filter passes directly with AF3 at native pipeline cost. The Mac routes require both ESMFold2-Full and AF3. Separate AF3 time is excluded. **d,** Predicted candidates for bungarotoxin, peptide tags, Mal d 1 and biotin. Binding remains untested.

## Results

### Iterative sequence and structure refinement

We first asked whether it was better to design several sequences for a fixed backbone or to allow the backbone to adapt as the sequence was redesigned. We generated starting structures using RFdiffusion3 (RFD3) or the Boltz-2 X-token hallucination method described in Protein Hunter [3,4]. In both cases, we designed sequences with SolubleMPNN and predicted their structures in complex with the target. In fixed-backbone sampling, all sequences were designed against the original backbone, whereas in iterative refinement the predicted structure from each round was used for the next round of sequence design (Fig. 2a).

**Figure 2.**
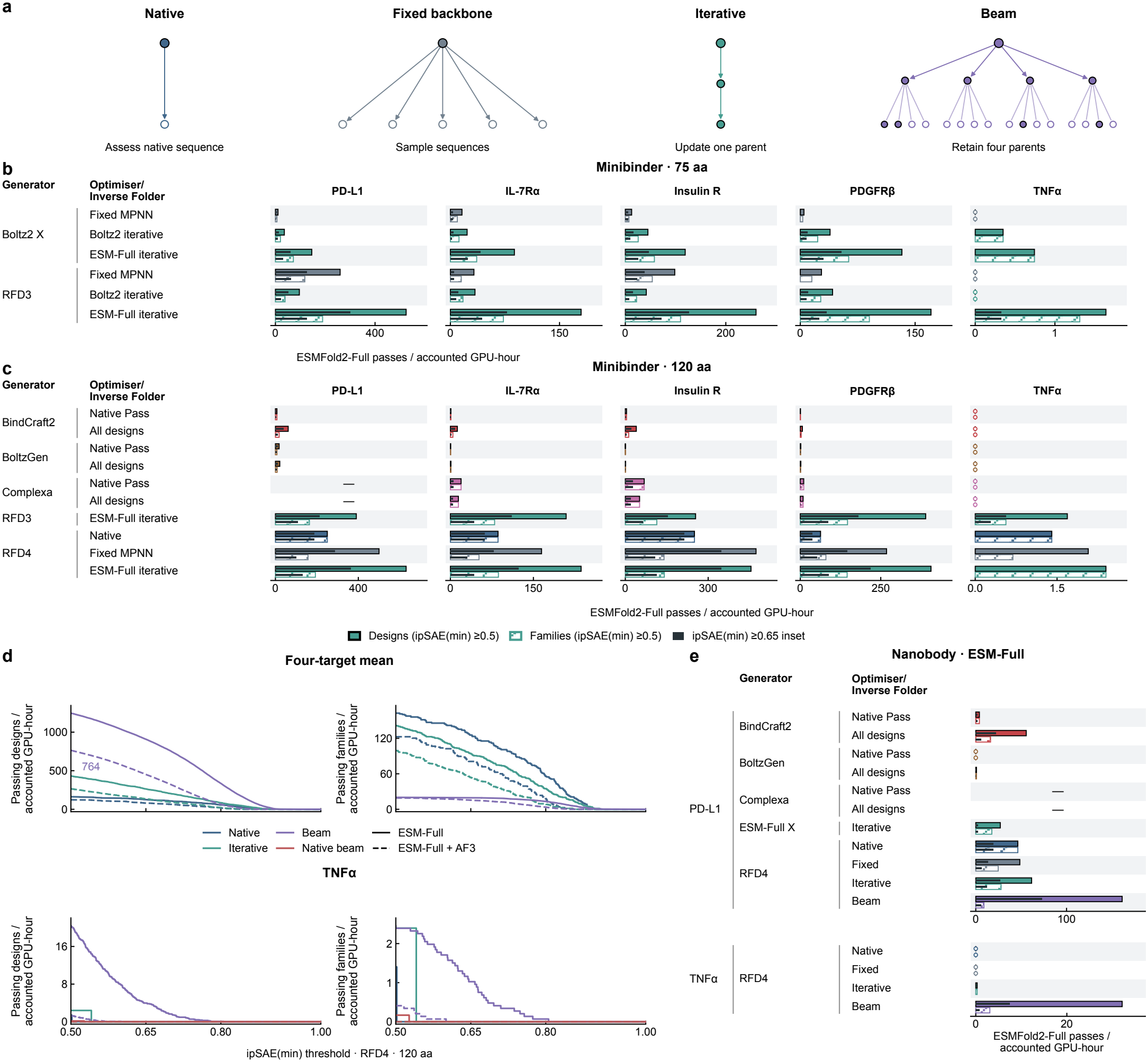
Efficient inference-time search across generators and binder formats. **a,** Native assessment, fixed-backbone sampling, iterative refinement and beam search. Filled terminal nodes are advanced to the next cycle; open nodes remain eligible as outputs. **b,** 75-residue minibinder design from Boltz-2 X-token and RFD3 backbones. **c,** 120-residue minibinder comparisons across 5 targets. **d,** Design and productive-family throughput across ipSAE(min) thresholds, averaged across the 4 monomeric targets (top) and shown separately for TNFα (bottom). At ≥0.5, beam search yielded 469–1,159 jointly qualifying designs per accounted GPU-hour across the 4 monomers. Solid curves use ESMFold2-Full; dashed curves require both ESMFold2-Full and AF3. **e,** Nanobody design from ESMFold2-Full CDR X-token or RFD4 starts, compared with native selections and all available designs from BindCraft2 and BoltzGen. ESM-Full denotes ESMFold2-Full. Filled and hatched bars show distinct passing sequences and productive starting families, respectively. Panels b, c and e show ESMFold2-Full passes at ipSAE(min) ≥0.5 (outer bars) and ≥0.65 (insets), with the specified epitope contacts. In c and e, Native Pass rows show ESMFold2-Full passes among each method’s native selections, charged at native pipeline cost; All designs rows also include the common ESMFold2-Full assessment time. Proteina-Complexa had no eligible PD-L1 minibinder run or nanobody campaign. Dashes denote untested conditions. AF3 qualification requires 3 of 5 predictions to pass the score and contact criteria. Rates exclude separate AF3 assessment. Sampling budgets, upstream filters and timing conventions are described in the Online Methods.

We ran the main benchmarks on a workstation with NVIDIA RTX 5090 GPUs so that we could compare methods on the same hardware, including those that had not yet been ported to Apple silicon (Supplementary Table S1). For the protein interfaces in these benchmarks, we defined a design that passed ESMFold2-Full as one with an interface-confidence score, ipSAE(min), of at least 0.5 and contact with every specified target residue (hotspot); we also applied a stricter threshold of 0.65. The workflow time included generation, all attempts at sequence design and structure prediction, and, where applicable, assessment with ESMFold2-Full. We reused the predictions made during ESMFold2-Full-guided search. Separate AlphaFold 3 (AF3) assessment time was excluded from throughput comparisons, as we used AF3 for held-out computational assessment rather than to score designs during the search.

In addition to counting distinct sequences that passed our filters, we wanted to know how many of the original backbones could be developed into promising designs. We refer to a starting backbone and its descendants as a family, and to a family containing at least 1 passing design as a productive family. The number of productive families measures ancestry rather than structural diversity. We report both the number of passing sequences and the number of productive families per workflow hour.

Allowing the structure to adapt between rounds improved the fraction of starting backbones that yielded a passing design. For 75-residue binders against PD-L1, IL-7Rα, insulin receptor and PDGFRβ, this fraction increased from 2–6% with fixed-backbone sampling to 23–40% with iteration for Boltz X-token starts, and from 6–30% to 30–48% for RFD3 starts (Supplementary Fig. S1a). We next asked whether this improvement justified the additional computation.

Across the 4 monomeric targets, iterative refinement of 75-residue RFD3 backbones using ESMFold2-Full yielded 2.0–6.2 times as many passing sequences per hour as fixed-backbone sampling (Fig. 2b; Supplementary Fig. S2a). The choice of structure predictor also made a large difference: on identical Boltz X-token backbones, using ESMFold2-Full instead of Boltz-2 increased the throughput 2.7–4.1-fold. Combining generation with RFD3 and refinement with ESMFold2-Full gave a 4.4–14.7-fold improvement over Boltz X-token generation and Boltz-2 refinement. RFD3 followed by ESMFold2-Full produced the most passing sequences and productive families per hour at ≥0.5 across all 5 targets, including the more challenging TNFα trimer. At the stricter threshold, the only exception was PDGFRβ, for which Boltz X-token generation followed by ESMFold2-Full refinement yielded 53.7 designs per hour versus 34.1 for RFD3 (a 1.57-fold advantage).

When comparing our approach with other design pipelines, we were interested in both the designs that each pipeline would normally select for further characterisation and those that could be recovered by using different criteria for selection. We therefore assessed the native selections of BindCraft2, BoltzGen and Proteina-Complexa, as well as their full sets of available designs, with ESMFold2-Full where applicable. For the native selections, we used the time taken by the original design pipeline, whereas when screening all designs we also included the cost of the common ESMFold2-Full assessment (Methods).

For 75-residue binders against the 4 monomers, the RFD3–ESMFold2-Full combination yielded 55–179-fold more sequences per GPU-hour that passed ESMFold2-Full at ≥0.5 than were obtained by assessing BindCraft2’s Accepted designs, and 2.7–22.4-fold more than were obtained by assessing the Proteina-Complexa outputs (Supplementary Fig. S2a; Supplementary Table S1). It also yielded passing designs against TNFα, whereas neither BindCraft2 nor Proteina-Complexa did. We excluded the 75-residue BoltzGen runs because they produced ubiquitin-like sequences and structures rather than usable designs for these comparisons.

Before extending the benchmarks, we compared binder lengths (Supplementary Fig. S2b). After 5 refinement cycles, 120-residue designs yielded passing sequences from a greater number of starting families than 75-residue designs on all 4 monomers, and more families per hour on 3. The 150-residue designs did not lead in either sequence or family throughput on any target at ≥0.5. Shorter designs remained fastest on PD-L1 and TNFα, whereas 150-residue binders performed best at the stricter PD-L1 threshold. We therefore chose 120 residues for subsequent comparisons.

### Combining RFdiffusion4 and ESMFold2

The success of our iterative refinement of RFD3 backbones led us to investigate whether similar improvements could be achieved with RFdiffusion4 (RFD4-Proteina; hereafter RFD4) [5]. This was of interest because RFD4 directly generates sequences intended to adopt the structures it produces, without requiring subsequent sequence prediction. Given the individual strengths of RFD4 and ESMFold2-Full, we tested combining both models. Replacing RFD3 with RFD4 increased the rate of iterative design on every monomeric target, to 236–631 passing sequences per GPU-hour (Fig. 2c). Iteration also outperformed direct assessment of native RFD4 sequences on all 4 monomers, although fixed-backbone redesign was marginally faster on insulin receptor. Direct sampling of native sequences still yielded more productive families per hour on PD-L1 and insulin receptor.

Because we were selecting sequences using ESMFold2-Full, an important question was whether another structure predictor would recognise these improvements. We assessed the designs with AF3, which was not used for generation or selection [11]. We calculated both the fraction of designs passing the ESMFold2-Full screen that also met the corresponding confidence and binding-site criteria in AF3 (confirmation) and the number of designs passing both predictors per original workflow hour. For 120-residue designs from BindCraft2, BoltzGen and Proteina-Complexa, we also assessed each method’s native selections directly with AF3, without requiring them to pass ESMFold2-Full. This allowed us to compare the ability of the different screening strategies to identify designs that would pass the same AF3 criteria (Supplementary Fig. S3).

AF3 confirmed 45–71% of the passing RFD3 iterative designs across the 4 monomers. With RFD4, AF3 confirmation after iteration was 38–72%, compared with 62–88% for native sequences and 33–76% after fixed-backbone redesign. Agreement after iteration was therefore lower than for native sequences, but similar to that after fixed-backbone redesign (differences of −6.2 to +4.5 percentage points; Supplementary Fig. S3a and Table S1). The reduction relative to native sequences raises the possibility that we are optimising properties specific to ESMFold2-Full, so we compared this level of disagreement against other pipelines.

We observed wide variation in the agreement between the native filters of other design pipelines and AF3 (Supplementary Fig. S3a,b). BindCraft2’s Accepted designs showed strong agreement: AF3 confirmed 45 of 56 sequences (80%) across the eligible campaigns. However, many designs that did not make it into the Accepted set also passed both ESMFold2-Full and AF3. For PD-L1, screening all designs with ESMFold2-Full yielded 179 sequences that also passed AF3, whereas only 33 sequences were in the Accepted set, 28 of which passed AF3. Whilst the native filters may select for desirable properties that are not captured by our screens, retaining the designs they discard can be useful.

In contrast, of the 951 designs that passed BoltzGen’s native filters across the 5 targets, just 31 (3.3%) passed AF3. These comprised 29 of 387 designs against PD-L1 and 2 of 108 against IL-7Rα, with no passes against the other 3 targets. Screening all the BoltzGen designs against PD-L1 with ESMFold2-Full instead identified 108 sequences, 31 of which (29%) passed AF3, compared with 7.5% of the native-filter passes. Thus, we recovered slightly more AF3-confirmed designs whilst assessing considerably fewer sequences with AF3. The enrichment was not accompanied by an increase in yield on IL-7Rα, where the corresponding counts were 1 of 6 and 2 of 108. Neither screen yielded AF3-confirmed designs against insulin receptor or PDGFRβ. For Proteina-Complexa, AF3 confirmed 341 of 3,047 native-selected designs (11.2%). Screening all designs with ESMFold2-Full enriched for AF3 passes on each of the 3 evaluable monomers (24–60% confirmation compared with 2.5–23.6% for native selections), but yielded fewer AF3-confirmed designs on each of these targets.

Across the monomers, AF3 confirmed 25–92% of the designs passing ESMFold2-Full for BindCraft2 and 0–29% for BoltzGen. The confirmation fractions following RFD3 or RFD4 iterative refinement were therefore considerably higher than those observed for BoltzGen and within the range observed for the other design pipelines. The enrichment of BoltzGen designs for AF3 passes using ESMFold2-Full is notable given that these sequences had not been optimised using ESMFold2-Full.

Although iterative refinement reduced agreement with AF3 relative to native RFD4 sampling, it yielded 137–453 sequences per GPU-hour that passed both predictors. To avoid requiring the other design pipelines to use our choice of structure predictor, we compared these rates with those obtained by assessing their native selections directly with AF3, charging the full native pipeline time. The geometric-mean improvements over native RFD4 sampling (assessed with both predictors), BindCraft2, BoltzGen and Proteina-Complexa were 2.4-, 122-, 154.5- and 7.25-fold, respectively (Supplementary Fig. S4b). The BoltzGen comparison covers PD-L1 and IL-7Rα, the only 2 of the 5 targets with AF3-confirmed native-filter passes (6.30 and 0.413 designs per GPU-hour, respectively). We excluded the 120-residue PD-L1 Proteina-Complexa run because it returned copies of the target as the binder chain. Iteration outperformed fixed-backbone redesign on 3 of the 4 monomers; insulin receptor was again the exception. No iterative TNFα designs passed both predictors.

### Improving design efficiency through beam search

We next tested whether advancing only a single sequence at each round restricted the search. Different sequences designed for the same backbone may adopt different structures upon refolding, providing several opportunities for subsequent refinement. We implemented beam search to explore these alternatives simultaneously, retaining up to 4 of the highest-scoring new sequences and their predicted structures at each round for further redesign (Fig. 2a). We also tested greedy search, in which several sequences are evaluated but only the best is advanced (Supplementary Fig. S4 and Table S1).

An increase in the scores of the selected sequences is an expected consequence of selecting the highest-scoring designs. We were more interested in whether the sequences generated from them also improved with successive rounds of redesign. We therefore calculated the mean ESMFold2-Full ipSAE(min) of all newly generated designs, including those discarded at each round and those predicted to bind away from the intended epitope (Supplementary Fig. S1b). Across the 4 monomers, the family-weighted mean increased by 0.049–0.207 from cycle 1 to cycle 5 of iterative refinement. With RFD4 beam search, the mean increased from 0.198–0.361 in cycle 1 to 0.605–0.701 in cycle 7, with improvements in 88–98 of the 100 starting families per target. The largest improvements occurred early, but the scores of all newly generated designs, as well as those of the designs selected for further redesign, continued to increase through the final cycles. Even on TNFα, the mean score across all newly generated sequences rose from 0.019 to 0.288. Overall, 88–100% of the original RFD4 backbones for the 4 monomers yielded at least 1 passing design after beam search, compared with 43–71% after iteration and 15–49% from the native sequences (Supplementary Fig. S1a).

Beam search requires many more predictions per starting backbone than iteration, so we wanted to know whether the improvements in design scores would more than compensate for the additional computation. At ipSAE(min) ≥0.65, RFD4 beam search yielded 581–1,187 sequences per GPU-hour that passed the ESMFold2-Full confidence threshold and contacted the intended epitope, compared with 123–365 sequences per GPU-hour after iteration. Its advantage persisted at ≥0.75 on all 4 monomers (Fig. 2d; Supplementary Fig. S4d). On PD-L1, 73% of the beam designs passing the broader screen also met the stricter criterion, compared with 58% after iteration. Another advantage of this approach is that sequences not selected for further redesign can still be useful: including them gave 2.8–3.1 times as many passing designs at ≥0.5 as when we considered only the retained sequences, at no additional prediction cost.

Given the extent to which we were now optimising ESMFold2-Full scores, we tested whether agreement with AF3 would decrease further. Across the 4 monomers, AF3 confirmed 50–71% of the designs that passed ESMFold2-Full after beam search, compared with 38–72% after iteration. On PD-L1, agreement was essentially unchanged (71% compared with 72%), whilst on PDGFRβ it increased from 38% to 50%. The reductions of approximately 4 and 5 percentage points for IL-7Rα and insulin receptor, respectively, had family-bootstrap intervals spanning 0 (Supplementary Fig. S3a,b). Thus, despite the more extensive optimisation, the confirmation fractions remained within the range observed for the other established design pipelines and exceeded those of BoltzGen on every monomer, whether its native filters or ESMFold2-Full were used to select designs for AF3 assessment.

The improvements in computational efficiency were also evident when we assessed the designs with AF3. Across the 4 monomers, beam search yielded 469–1,159 sequences per GPU-hour that passed both predictors at ipSAE(min) ≥0.5 (Fig. 2d; Supplementary Fig. S4b,d). Compared with native RFD4 sampling, the geometric-mean improvement was 7.4-fold. Compared with direct AF3 assessment of native selections from BindCraft2, BoltzGen and Proteina-Complexa, the corresponding improvements were 374-, 457- and 23.5-fold, respectively. The advantage in sequence throughput persisted when we screened all available designs from these three methods with ESMFold2-Full before AF3 (Supplementary Fig. S4b,d). We calculated fold improvements only where at least one native selection passed AF3. This included all 4 monomers for BindCraft2, PD-L1 and IL-7Rα for BoltzGen, and the 3 evaluable monomers for Proteina-Complexa.

The more pronounced trade-off for beam search was in the number of productive families per hour. Although beam search developed passing sequences from a greater fraction of its starting backbones, native sampling or iteration yielded more productive families per hour on all 4 monomers at ≥0.5 (Fig. 2d; Supplementary Fig. S4d).

Beam search was especially effective on challenging targets. For the TNFα trimer, none of the designs generated by BindCraft2, BoltzGen or Proteina-Complexa passed our computational filters. Starting from the same 100 RFD3 backbones, iterative, greedy and beam search yielded 1.69, 14.49 and 40.40 sequences per GPU-hour passing ESMFold2-Full, respectively, with corresponding productive family rates of 0.56, 3.20 and 3.42 per GPU-hour (Supplementary Table S1). In total, 87 of the designs generated through beam search passed both ESMFold2-Full and AF3 at ipSAE(min) ≥0.5, whereas none of the designs obtained through iterative refinement did (Supplementary Fig. S4b). We were also interested in whether searching over successive rounds of sequence and structure optimisation offered any advantages over searching within the generative trajectories themselves. RFD4’s native beam search generated 74 distinct sequences from 25 initial trajectories, none of which passed both predictors. In contrast, beam search combining RFD4-generated backbones with ESMFold2-Full-guided refinement yielded 18 designs passing both predictors at a rate of 1.23 per GPU-hour (Fig. 2d; Supplementary Fig. S4b). Beam search therefore improves design efficiency and recovers promising designs against targets that are otherwise difficult to address computationally.

### Design of nanobodies

We extended the search to nanobodies, whose complementarity-determining regions (CDRs) are crucial for target recognition. Protein Hunter demonstrated that CDR structures could be hallucinated by replacing their residues with X tokens within a fixed antibody framework sequence [4]. We tested this approach with additional structure predictors, including ESMFold2-Full, and used the resulting structures for sequence redesign and branching search.

We surveyed the use of X-token generation and refinement with 8 prediction profiles for minibinders and 9 for nanobodies (Supplementary Fig. S5; Supplementary Note 1). We chose AbMPNN for subsequent nanobody campaigns after comparing it with AntiFold on SUMO: of the 1,125 designs generated by each iterative method, 16 of the designs obtained with AbMPNN passed our filters, compared with 1 with AntiFold; with fixed-backbone sampling the corresponding numbers were 2 and 0 (Supplementary Fig. S5d).

We then compared nanobody design methods against PD-L1, generating 200 starting structures per framework-based method across 8 frameworks. As with minibinders, we assessed both the native selections and all available designs from BindCraft2 and BoltzGen using ESMFold2-Full (Fig. 2e). When both the hallucination of the CDRs and their refinement were performed with ESMFold2-Full, beam search yielded 138 passing sequences per hour, compared with 27 after iteration and 17 after fixed-backbone sampling. Of the beam designs, 43 per hour also passed AF3 (Supplementary Fig. S6a).

The ESMFold2 hallucination approach does not allow for explicit epitope conditioning. To direct the nanobodies towards a particular binding site, we therefore used RFD4 to generate the starting structures and ESMFold2-Full to guide their refinement. For PD-L1, beam search yielded 161 designs per hour that passed our computational filters, compared with 62 after iterative refinement and 46 from native RFD4 sequences. Of the designs generated through beam search, 73 per hour also passed the stricter screen (Fig. 2e; Supplementary Fig. S6a). As with minibinders, however, the increased sequence yield came at the expense of the rate at which productive families were obtained: beam search yielded 9 productive families per hour, compared with 28 through iterative refinement and 46 through native RFD4 sampling.

In contrast to what we observed for minibinders against the monomeric targets, we found a large reduction in agreement between ESMFold2-Full and AF3 when using beam search rather than iterative refinement to design nanobodies. For PD-L1, AF3 confirmed 38% of the RFD4-derived designs that passed ESMFold2-Full after beam search, compared with 63% after iterative refinement (difference of −24.8 percentage points; 95% family-bootstrap interval −37.8 to −9.1). Nevertheless, the greater sequence yield achieved through beam search meant that the number of designs passing both predictors increased from 39 to 61 per hour. Both the RFD4- and ESMFold2 X-token-started beam searches also yielded more sequences per GPU-hour passing both predictors than were obtained by screening all available BindCraft2 or BoltzGen nanobody designs in the same manner (Supplementary Fig. S6a).

Agreement between the predictors was poor for nanobodies designed against TNFα. Although beam search yielded 447 designs passing ESMFold2-Full, compared with 1 after iterative refinement and none from native or fixed-backbone sampling, only 3 of these designs also passed AF3, and none met the stricter criteria in both predictors (Supplementary Figs. S3a,b and S6a). The extent to which we can optimise the scores of one predictor whilst retaining agreement with another therefore appears to depend on both the target and the type of binding protein that we are designing.

The choice of nanobody framework also made a large difference. For PD-L1, beam search yielded designs passing both predictors from 83 of 200 starting RFD4 backbones, compared with 20 after iteration, and all 8 frameworks contributed (Supplementary Fig. S6b). However, 18 of 25 Gefurulimab-derived backbones yielded designs that passed the filters in both predictors after beam search, compared with only 2 of 25 Isecarosmab-derived backbones. It would be interesting to investigate whether screening the frameworks before allocating the bulk of the computational budget could further improve design efficiency.

### High-throughput protein design on a laptop

To establish whether full RFD4 and ESMFold2-Full design campaigns were practical on a laptop, we first measured the speed and memory use of structure predictors on Apple silicon and assessed how well they identified promising designs for experimental testing.

On a 64 GB M4 Max MacBook Pro, structure prediction was fast, even for large protein complexes (Fig. 3a). With the models already loaded, Protenix Mini took just 0.72 seconds to predict the structure of SUMO, whilst ESMFold2Fast-600M predicted the structure of a 916-residue citrate synthase dimer in 39.1 seconds, compared with 42.8 seconds for ESMFold2-Fast and 81.7 seconds for ESMFold2-Full (Fig. 3a; Supplementary Fig. S7a). The choice of structure predictor could even outweigh the speed advantage of a dedicated GPU: across all 4 benchmark proteins, ESMFold2-Fast running on the Mac was 1.06–1.70 times as fast as Boltz-2 running on an RTX 5090 (Supplementary Table S4).

**Figure 3.**
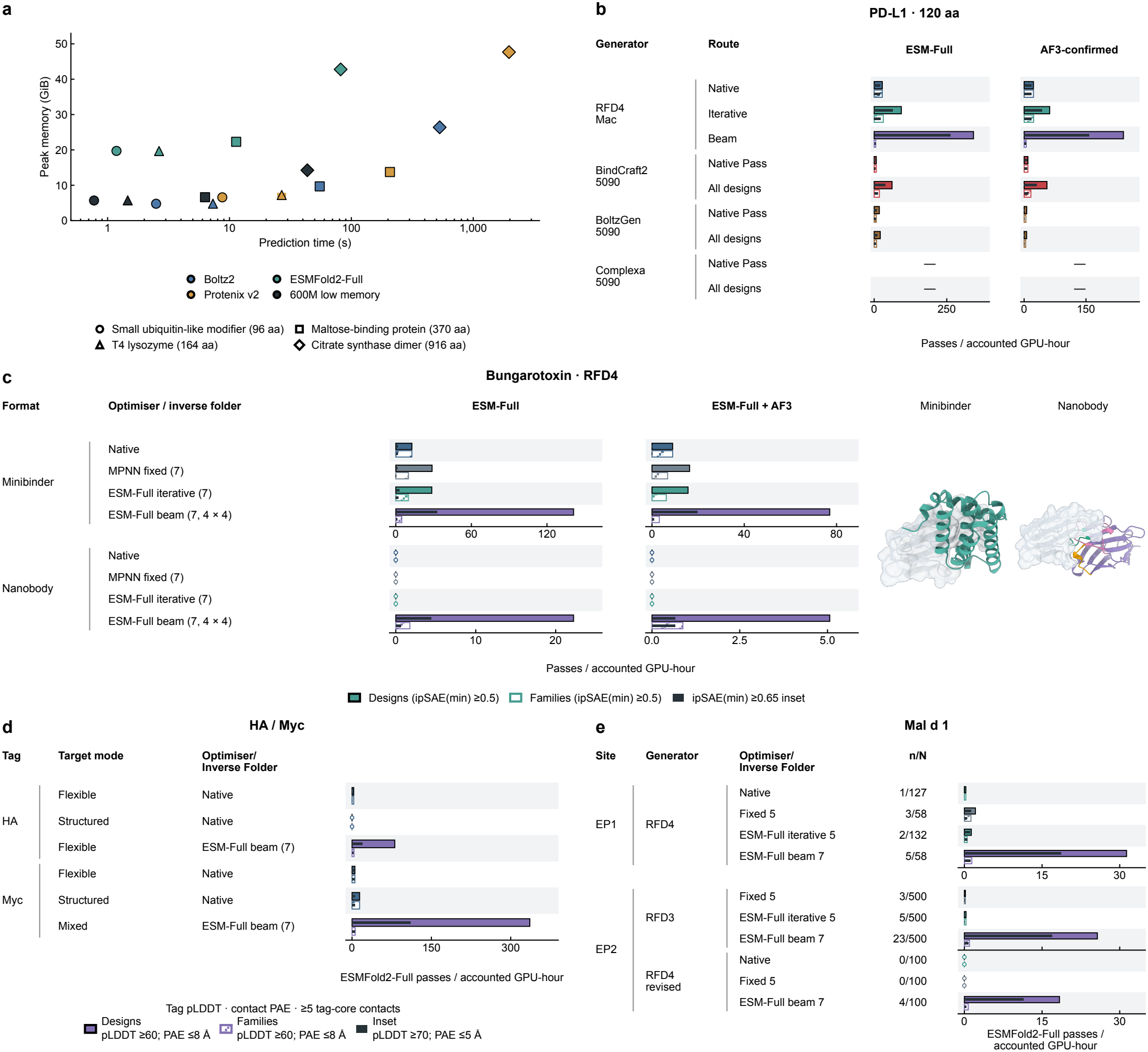
Local prediction and applied protein design. **a,** Prediction time and peak process memory on the M4 Max for 4 proteins (96–916 residues). Points show mean time and maximum peak footprint across 5 seeds; whiskers show time ±1 s.d. Colour identifies the model and shape the target; 600M denotes ESMFold2Fast-600M low memory. **b,** PD-L1 design from 50 shared RFD4 starting backbones on the Mac, compared with BindCraft2 and BoltzGen on RTX 5090 GPUs. **c,** RFD4 minibinder and nanobody design against α-bungarotoxin. **d,** HA and Myc tag design using flexible or structure-conditioned starts and confidence-guided beam search. **e,** Site-specific Mal d 1 design; n/N denotes productive/total starting families at ipSAE(min) ≥0.5. Filled and hatched bars show distinct passing sequences and productive families per workflow hour. Protein-interface filters (b,c,e) use ipSAE(min) ≥0.5 (insets ≥0.65) and the specified contacts. Tag filters (d) use pLDDT ≥60 and contact PAE ≤8 Å (insets ≥70 and ≤5 Å), with at least 5 contacting tag-core residues. In b, Native Pass rows report independent assessments of the native selections with ESMFold2-Full (left) or AF3 (right), charging only native pipeline time. All designs rows include ESMFold2-Full assessment time and require both predictors to pass in the AF3 column. The PD-L1 Proteina-Complexa run was excluded. Separate AF3 time is excluded. Structures are predictions.

Alongside prediction speed, we measured memory requirements, both to accommodate larger molecular complexes and to make these models accessible on Macs with less unified memory. Predicting the structure of the citrate synthase dimer with ESMFold2-Full and ESMFold2-Fast resulted in peak process footprints of 42.8 and 30.8 GiB, respectively, compared with just 19.5 GiB for ESMFold2Fast-600M. By adjusting the inference settings of the 600M model, we further reduced its peak footprint to 14.3 GiB, approximately one-third of that of ESMFold2-Full, whilst increasing the prediction time from just 39.1 to 43.5 seconds (Fig. 3a; Supplementary Table S4). These changes to the inference settings resulted in no observable difference in Cα RMSD to the experimental reference structures across the 4 benchmark proteins. In addition to reducing the memory requirements of individual models, we were able to exploit the unified memory architecture of Apple silicon to run more memory-intensive predictors. Both IntelliFold Full and Protenix Constraint successfully predicted the citrate synthase dimer on the Mac, whereas both exhausted the RTX 5090’s 32 GB of dedicated memory in all 5 attempts with comparable inference settings. Whilst separately optimised CUDA settings enabled IntelliFold Full to complete the prediction, Protenix Constraint still failed (Supplementary Fig. S7d–i).

Fast structure prediction is only useful if the resulting predictions can help us choose which proteins to test. We compared the ability of different predictors and interface scores to rank 563 previously tested designs, including 85 confirmed binders (Supplementary Fig. S8a). ESMFold2-Full ipSAE(min) gave the highest pooled average precision (0.475) among the ipSAE, ipTM and ipDAE metrics that we tested; 27 of its 50 highest-scoring designs were confirmed binders (Supplementary Fig. S8d). A score above 0.5 identified 66% of the known binders at 42% precision; increasing the cutoff to 0.65 increased precision to 51% at 45% recall. All 5 designs above 0.8 were confirmed binders (100% precision, 6% recall in this collection; Supplementary Fig. S8b,c). These retrospective results supported our choice of ESMFold2-Full ipSAE(min) to guide the search.

To compare the design strategies on the laptop, we used the same 50 RFD4 backbones against a specified PD-L1 epitope for direct assessment, iterative refinement and beam search (Fig. 3b). In addition to the interface-confidence threshold, we required contact with all 3 hotspots (Y40, M99 and Y107 in the target crop). Of the native sequences, 17 passed both ESMFold2-Full and AF3, corresponding to 22.7 designs per hour. Iteration yielded 67 such sequences from 25 families at a rate of 62.0 designs per hour, already 6.6- and 9.8-fold the rates obtained by assessing the native selections of BindCraft2 and BoltzGen directly with AF3 on RTX 5090 GPUs, respectively.

Beam search yielded 2,284 designs passing both ESMFold2-Full and AF3 from 49 of the 50 starting families, including 1,498 sequences from 43 families at the stricter threshold. The workflow took 9.48 hours on the MacBook Pro (excluding separate AF3 assessment), corresponding to 240.9 passing sequences per hour, a 10.6-fold improvement over native RFD4 sampling on the Mac. This was 25.8- and 38.2-fold the rates obtained by assessing the native selections of BindCraft2 and BoltzGen directly with AF3 on RTX 5090 GPUs, respectively (Fig. 3b). Even when we screened all the designs from these 2 pipelines with ESMFold2-Full before AF3, thereby recovering considerably more designs from BindCraft2, the corresponding rates on the RTX 5090 were 55.4 and 6.03 sequences per GPU-hour, including the additional ESMFold2-Full assessment. The Mac beam search thus yielded 4.35- and 40.0-fold more sequences per workflow hour under the common two-predictor screen. AF3 confirmed 70.4% of the beam designs that passed ESMFold2-Full, compared with 66.3% after iteration and 81.0% for native sequences. Iteration was still faster at identifying productive families (23.1 versus 5.2 per hour).

### Making protein design accessible through iProteinStudio

To address the other barrier to adoption—the technical expertise required to install, configure and run these models—we built a dedicated desktop application. By focusing on M-series Macs, which share a common processor architecture, we were able to bring together a range of protein design and structure prediction models within a single native application. In developing iProteinStudio, our aim was for scientists to be able to focus on the biological problem they wanted to solve, rather than on the technical aspects of running the underlying models.

The application provides workflows for minibinders, nanobodies and small-molecule binders, as well as standalone structure prediction. Users can choose from predefined design workflows or construct their own by combining compatible models for backbone generation, sequence design and structure prediction. They can also adjust the search settings and save their configurations. The application manages the software dependencies and model downloads, so that the supported workflows require neither the use of the command line nor the manual assembly of Python environments.

To design a protein against a particular epitope, the user can load a target structure and select the residues of interest directly on the three-dimensional representation of the protein, or provide a target sequence and use a structure prediction tool to generate the input protein to design against. For small-molecule design, linked chemical diagrams and structural views allow the user to select the atoms that should contact the binder or that should remain exposed, as well as the bond through which a linker is attached (Supplementary Fig. S11a–c). These selections are saved as constraints for the design.

During the design process, users can inspect the predicted structures, sequences and confidence scores without interrupting the search (Fig. 1b). Candidates are grouped by their starting backbone and the cycle of redesign, and the distribution of scores can be monitored as the campaign progresses. The predictions used during the search can be distinguished from those made during separate assessments. Since beam search can generate many related sequences from 1 starting structure, we also implemented a means of selecting a specified number of candidates from each family, balancing the predicted confidence of the designs with the representation of different backbones. Users can adjust the filtering and ranking criteria and export the selected sequences and scores without changing the original results. The saved settings and checkpoints allow interrupted jobs to be resumed.

We also wanted scientists to be able to interact with the application through AI assistants, and we implemented Model Context Protocol (MCP) servers for this purpose. An assistant can query the available models, prepare and submit jobs, monitor their progress, inspect the histories of the candidates and export their structures, sequences and scores. The graphical interface, standalone command line and MCP servers share a job execution system, so a campaign started through any of these interfaces can be inspected through the others. Users can grant access for inspection only or for the execution of jobs, and proposed jobs are validated before they run.

### Designing against toxins, peptide tags and allergens

We used iProteinStudio on a laptop to design binders for therapeutic and experimental applications, choosing targets with different structures and binding requirements (Fig. 3c–e).

Our earlier work demonstrated that de novo designed minibinders could neutralise three-finger snake toxins [20]. We were particularly interested in extending this work to α-bungarotoxin, a potent long-chain α-neurotoxin from the venom of the many-banded krait (*Bungarus multicinctus*), which causes paralysis by blocking nicotinic acetylcholine receptors [35]. In addition to its role in snakebite envenoming, α-bungarotoxin is a widely used molecular tool in the study of neuromuscular transmission and receptor biology [35,36]. Library-derived nanobodies targeting α-bungarotoxin have been reported, including in prototype diagnostic assays [37,38]. Computationally designed peptides have also been reported [39], but to our knowledge the successful de novo design of minibinders or nanobodies against this toxin has yet to be experimentally demonstrated. We therefore sought to design both classes of binding protein on the laptop.

In 3.76 hours, RFD4 beam search yielded 531 minibinder sequences that passed ESMFold2-Full and contacted the intended surface, from 18 families; 290 of these sequences, from 12 families, also passed AF3. At the stricter threshold in both predictors, beam search yielded 74 sequences compared with 1 from native sampling over roughly 4 hours. However, native sampling yielded passing designs from more families at the broader threshold (35 sequences from 35 families; Fig. 3c). Comparisons using RFD3 are shown in Supplementary Fig. S9a. Nanobody design was considerably more challenging: none of the designs obtained through native sampling, fixed-backbone redesign or iterative refinement passed our filters within the tested budgets. In contrast, beam search yielded 101 sequences in 4.54 hours that passed ESMFold2-Full, 23 of which, from 4 families, also passed AF3 (Fig. 3c; Supplementary Fig. S3a,b). Designing hundreds of candidate binders against a snake toxin in under 4 hours on a laptop is relevant to neglected tropical diseases, where low-cost computational design could make therapeutic discovery feasible with limited resources.

Another application of de novo protein design is to develop small, sequence-defined alternatives to widely used antibodies that can be expressed, fused to reporters or adapted for capture. We chose 2 commonly used peptide tags, HA and Myc. Unlike the globular protein targets in our earlier benchmarks, these short peptides need not adopt a well-defined conformation in isolation. We therefore evaluated both the predicted interface confidence and the predicted structural confidence of the peptide itself. Taking advantage of the modularity of our search strategy, we replaced ipSAE(min) with a reward function that combined the mean pLDDT of the tag with the predicted aligned error between the contacting residues of the tag and the binder (Methods). We also investigated whether it was more beneficial to allow the tag to change conformation during generation or to condition generation on a particular conformation of the tag (Fig. 3d). For Myc, structure conditioning yielded 11 passing native designs from 100 starts, compared with 4 from 100 flexible starts. For HA, none of the 100 structure-conditioned designs passed, whereas 9 passed in an expanded screen of 500 flexible starts (Supplementary Table S1). Subsequent beam search guided by our peptide-specific confidence reward yielded 1,194 Myc designs in 3.55 hours, including 392 from 19 families at the stricter threshold (Fig. 3d).

The ability to use selection criteria that do not require differentiation through the structure predictor also allowed us to directly optimise the chemistry of the binding interface. For short peptides, we tested explicitly rewarding the formation of hydrogen bonds with the peptide whilst penalising the burial of unsatisfied polar groups. We therefore compared beam searches guided by the confidence reward, a reward based on the chemistry of the interface, or both (Confidence + chemistry ×4 in Supplementary Fig. S10a,b). Across 10 shared starting families, combining confidence and chemistry yielded 69 designs from 5 families at the stricter threshold, compared with 48 from 3 families when selecting for confidence alone and 29 designs from 2 families when selecting for chemistry alone. Selecting solely on the chemistry of the interface reduced the number of buried unsatisfied polar sites, but also reduced the number of hydrogen-bond pairs. In this case, the combination of predicted confidence and explicit considerations of the chemistry of the interface proved more beneficial than optimising either alone.

We also took the opportunity to design proteins against the McIntosh apple allergen on an Apple Macintosh laptop. Mal d 1 also presented a useful design challenge: we chose to target 2 defined surface patches, motivated by prior work on IgE recognition of the allergen [40]. At epitope 1, RFD4 beam search yielded 31.3 passing designs per hour, compared with 2.13 for fixed-backbone sampling and 1.34 for iteration (Fig. 3e). Epitope 2 was more challenging. Starting with RFD3, beam search yielded 600 designs from 23 of the original 500 families, compared with 5 designs from 5 families after iteration (including the initial screen in both comparisons).

Initial attempts with RFD4 against epitope 2 were largely unsuccessful: direct beam search yielded no passing designs, and beam search following an expanded screen of 311 backbones yielded just 2 (Supplementary Fig. S9b). We then modified the generation settings, holding the target heavy atoms as a rigid group and specifying both hotspots (B46 and B71) at the whole-residue level. For the 100 new backbones, neither the native sequences nor those obtained through fixed-backbone redesign yielded passing designs. However, subsequent beam search yielded 98 passing sequences from 4 families, including 61 from 2 families at the stricter cutoff (Fig. 3e).

### Small-molecule binder design and motif scaffolding

Many of the small molecules for which it would be useful to design binding proteins are frequently used in conjugated form. Biotin and fluorescein, for example, can be conjugated to proteins, nucleic acids or solid supports. Designing a protein to recognise the free molecule is therefore not necessarily sufficient: we also need to consider how the molecule will be presented to the protein. As a starting point for small-molecule design (Fig. 4a), we integrated NISE’s sequence expansion, structure prediction and selection [17] with de novo pocket generation using Boltz X-token hallucination or RFD3, rather than preparing starting complexes by docking the ligand into a library of scaffolds [41].

**Figure 4.**
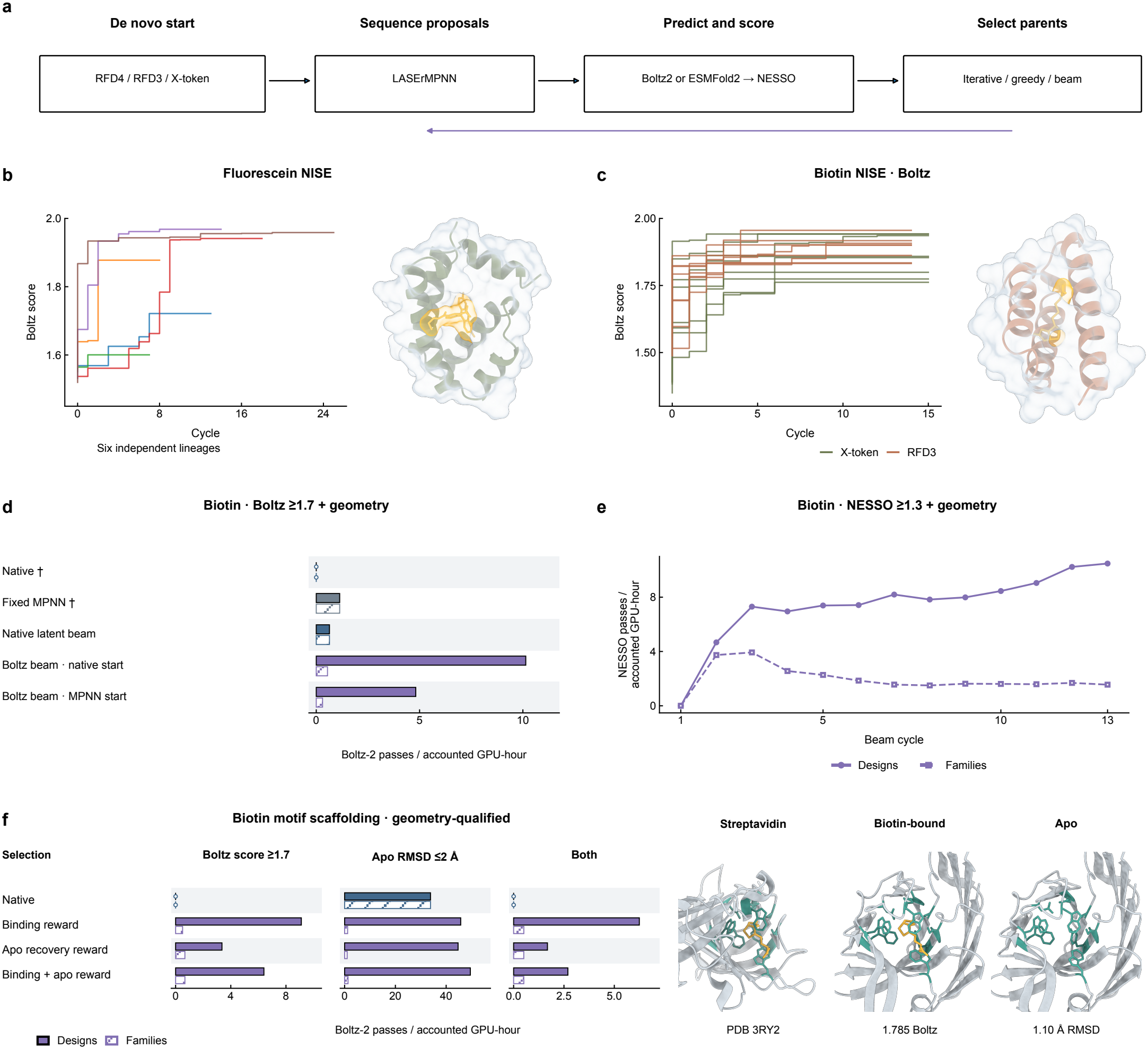
Interchangeable predictors and rewards for ligand design. **a,** Modular ligand search. **b,c,** NISE refinement of fluorescein and biotin binding proteins, showing the best geometry-eligible Boltz score at each cycle and example predicted complexes. **d,** RFD4 biotin design using native assessment, fixed-backbone redesign, native trajectory search or downstream Boltz-guided beam search. **e,** Cumulative design and productive-family throughput during RFD4 beam search with ESMFold2-Fast and NESSO. **f,** Streptavidin motif scaffolding with binding, apo motif recovery or combined rewards. At right, the experimental pocket (3RY2) and predicted holo and apo structures of a binding-only candidate (motif, teal; biotin, gold; apo motif RMSD 1.10 Å; Boltz score 1.785). Filled and hatched bars show distinct passing sequences and productive families. Boltz and NESSO qualification requires scores ≥1.7 and ≥1.3, respectively, with the specified geometry criteria. Motif recovery requires an apo RMSD ≤2 Å; all endpoints in f also require the holo geometry criteria. † Incomplete affinity assessment; unscored outputs are not counted as failures. Panels b–e used the M4 Max; f used RTX 5090 GPUs. The Boltz and NESSO thresholds and timings are not directly equivalent (Online Methods).

Using RDKit for chemical perception [42], we developed graphical tools that allow users to specify the chemical core to be recognised, the site at which the linker is attached, and which atoms should contact the protein or remain exposed (Supplementary Fig. S11a–c). This enables us to select for pockets that recognise the chemical core whilst leaving a viable path for the linker. Experimental streptavidin complexes illustrate an important distinction: the attachment atom can be buried within the binding pocket whilst still allowing the conjugated linker to reach the solvent (Supplementary Fig. S11d–f). We therefore evaluate the contacts, solvent exposure and the geometry of the linker exit separately.

Using this implementation of NISE, we observed improvements in the Boltz score (predicted binding probability plus ligand pLDDT/100) in all 6 fluorescein hydroxyethylamide families and in all 8 biotin families from each of the 2 generators (Fig. 4b,c).

We sought to build upon NISE by investigating how best to allocate computation between the exploration of different starting structures and the optimisation of individual designs. Whereas the original implementation of NISE concentrated extensive sequence sampling on a small number of promising starting structures [17], we were interested in whether it would be more computationally efficient to independently optimise a larger number of starting structures, sampling relatively few sequences from each structure at each round. We therefore compared native sampling, fixed-backbone sequence design, iterative refinement, greedy search and beam search for biotin using different generators and structure predictors (Fig. 4d,e). For the designs assessed using Boltz, we used a reward function combining the predicted binding probability and ligand pLDDT, and required a composite score ≥1.7, the specified pocket contacts and a viable linker exit for designs to pass our filters. Fixed-backbone sampling and 5 rounds of iterative refinement from Boltz X-token or RFD3 backbones yielded no passing designs. RFD3 greedy search yielded 3 sequences from 3 families, whereas 13 rounds of beam search yielded 184 sequences from 19 families (Supplementary Fig. S12a,b). As with TNFα, we were interested in whether our approach to beam search offered advantages over searching within the generative trajectories of RFD4 itself. Beam search within the generative trajectories of RFD4 yielded 1 passing design in 1.56 hours. Boltz-guided beam search starting from native RFD4 sequences yielded 205 passing designs from 11 families at 10.1 per hour, a 15.9-fold higher rate under the tested workflow budgets. Starting from MPNN-redesigned RFD4 sequences yielded 79 designs from 5 families at 4.8 per hour (Fig. 4d). The native search counted its final exported designs, while the downstream search counted all scored proposals. The beam search initiated from native sequences continued to improve substantially even in the later rounds: the final 3 rounds nearly doubled the number of passing sequences, from 106 to 205, and added 2 productive families (Supplementary Fig. S12b).

A further advantage of the modularity of our search strategy is that we need not use the same model for structure prediction and for scoring the properties that we wish to optimise. Rather than using Boltz for both tasks, we investigated whether we could improve the efficiency of the search by combining ESMFold2-Fast for structure prediction with NESSO, a protein–ligand affinity predictor [43], for scoring (Fig. 4e). Having first established that NESSO could be used to guide selection in NISE (Methods), we performed 13 rounds of beam search using the same 25 RFD4 starting families as in the Boltz-guided beam search (Fig. 4d). Using a reward function that combined the predicted binding probability with 1 minus the cropped protein–ligand entropy, we obtained 101 sequences from 15 families that met the geometry criteria and had a NESSO score ≥1.3, corresponding to 10.48 passing sequences and 1.56 productive families per hour. Although the scores from Boltz and NESSO are not directly comparable, this illustrates how readily we can incorporate new models for evaluating particular molecular properties without changing the underlying search strategy.

In addition to selecting for predicted ligand binding, we tested explicitly selecting for the preorganisation of a binding pocket in the absence of its ligand. To investigate this, we generated 10 RFD4 scaffolds containing 9 fixed residue identities from the biotin-binding pocket of streptavidin (Fig. 4f). We redesigned the surrounding sequences with LASErMPNN and used motif-template-guided Boltz predictions to provide structures for subsequent redesign. Separate, untemplated Boltz predictions were used to assess the confidence in ligand binding and the recovery of the pocket geometry in the absence of biotin. We retained 4 parents and evaluated 4 children per parent over 13 cycles, selecting either for binding confidence, apo motif recovery or an equally weighted combination of both. To pass our filters, designs were required to have a Boltz composite score ≥1.7, an apo motif RMSD ≤2 Å, contact within 6 Å of all 9 specified ligand atoms and a viable biotin linker exit.

Contrary to our expectations, selection based solely on predicted binding confidence yielded more designs satisfying both our apo and holo criteria than either of the searches that explicitly rewarded apo motif recovery. Selection for binding confidence yielded 37 passing sequences, compared with 10 when selecting for apo motif recovery alone and 16 when selecting for both properties, with each strategy yielding passing designs from 3 starting families. None of the native sequences passed our filters. Selection for binding confidence alone was also the most computationally efficient of the 3 strategies, yielding 6.24 passing sequences per GPU-hour, compared with 1.68 and 2.69 for apo motif recovery and the combined reward, respectively (Fig. 4f; Supplementary Fig. S12d). These results suggest that optimising for predicted ligand binding can also improve the predicted preorganisation of the binding pocket, without the need to explicitly reward it.

## Discussion

Recent advances in protein design have produced several powerful models with complementary strengths. Much of the progress in the field has understandably centred on the development of better models. Here, we have investigated how much can be achieved by combining existing models and changing how we use them. Combining RFD4 with ESMFold2-Full produced the largest gains. Despite the ability of RFD4 to rapidly generate sequences and structures, subsequent cycles of sequence redesign and structure prediction substantially increased the number of high-confidence designs obtained per unit of computation. The improvements were sufficient for our beam search pipeline running on a laptop to outperform established design workflows running on dedicated GPUs in our computational benchmarks.

An interesting question arising from this work is how best to allocate computational resources during a design campaign. Although beam search greatly increased the number of sequences that passed our computational filters, it often reduced the number of productive starting families obtained per hour. The relative merits of these approaches will depend, in part, on how the proteins are to be tested experimentally. A scientist able to test only a few dozen proteins may wish to prioritise designs from different starting structures, whereas one with the capacity to screen thousands of proteins may benefit from exploring sequence space more extensively around promising structures. It will be interesting to investigate whether computation can be dynamically allocated between the generation of new backbones and the refinement of existing ones, based on the progress of the campaign. Structural and sequence diversity should be measured directly, rather than inferred solely from the ancestry of the designs.

Changing the selection criteria during optimisation also offers room to improve protein design. Whilst we primarily used predicted interface confidence to guide the design of protein binders, the properties required of a protein are rarely limited to its ability to bind a target. It may be equally important that the protein binds a particular epitope, does not bind a closely related protein [44], adopts a particular conformation in the absence of its binding partner, or retains its function when fused to another molecule. The ability to incorporate such requirements into the search process without retraining the underlying models is a practical advantage. Our comparisons with BindCraft2, BoltzGen and Proteina-Complexa also suggest that there is value in separating the generation of designs from the criteria used to select them for further characterisation. In some cases, reassessing the full set of generated sequences recovered many designs that would otherwise have been discarded; in others, the native selections yielded more AF3-confirmed designs. Different properties may also be more usefully assessed at different stages of the search, allowing computationally expensive evaluations to be reserved for sequences that already satisfy simpler criteria. By building on Protein Hunter and NISE [4,17] and complementing search within generative trajectories [5,6,18,19], we can take advantage of improvements to the individual models as they become available.

The improvements we report here are computational and should be interpreted accordingly. Whilst the retrospective ranking of previously tested designs supported our choice of ESMFold2-Full interface confidence, and many of the gains observed during the search persisted under AF3 assessment, agreement between structure predictors does not establish that a protein will bind its target or perform its intended function. To investigate how these computational improvements translate into experimental success, we have ordered 14,346 designs across 8 molecular targets (PD-L1, TNFα, α-bungarotoxin, HA, Myc, Mal d 1, biotin and fluorescein) for experimental characterisation (Supplementary Table S5). These encompass minibinders, nanobodies and small-molecule-binding proteins generated using a range of models, search strategies and reward functions, including designs generated using BindCraft2 and BoltzGen. We aim to test whether the gains in computational efficiency achieved through beam search translate into a greater number of experimentally validated binders per unit of computation, and how best to select candidates for experimental testing from the large numbers of related sequences that can be generated through beam search. The experimental results will be reported in a subsequent version of this work.

Ultimately, we would like protein design to become a routine consideration when scientists are thinking about how to solve a biological problem. For many applications, particularly those for which there is little commercial incentive to develop new proteins, the ability to design proteins inexpensively could make new projects feasible. We developed iProteinStudio so that experimental scientists could use their findings to guide the next round of design. Its graphical interface, command line and MCP servers provide access to the same campaigns and complement approaches for AI-assisted campaign control and mechanism-specific assessment [30,32]. By making sophisticated protein design possible on a laptop without requiring the scientist to write code, we hope to increase the number of people using these technologies and broaden the range of problems to which they are applied.

## Data availability

The Paper v1 release provides the numerical data underlying every main and supplementary figure, together with anonymised design and starting-family identifiers, predictor scores, filter verdicts and timing records. It also provides access to the structures and ligand inputs for all 13 design targets. Supplementary Tables S1–S5 report campaign results and distinguish direct AF3 assessment of native selections from ESMFold2-Full screening of all designs followed by AF3 assessment.

## Code availability

iProteinStudio source code, installation instructions, documentation and software releases are available at https://github.com/t-j-fryer/iProteinStudio. iProteinStudio 0.2.50 provides graphical, command-line and AI-assisted interfaces. The Online Methods describe the model configurations used for the benchmarks. The repository specifies the terms for iProteinStudio and its third-party components. Model weights are subject to the terms of the originating projects. Scripts for reproducing benchmark rates and plotting selected figure panels are included in the versioned analysis package.

## Acknowledgements

We thank the developers who made the models and software used in this study available. We acknowledge the MIT Office of Research Computing and Data (ORCD) for providing high-performance computing resources through the Engaging cluster.

## Author contributions

T.J.F. conceived the study, developed iProteinStudio and the search methods, designed and ran the computational experiments, curated and analysed the data, performed computational validation, prepared the figures and wrote the original draft. L.K. contributed to the initial biotin binder designs and helped develop the linker-exit assessment. S.O. and J.J.C. supervised the research and reviewed the manuscript. J.J.C. secured project funding.

## Methods

Detailed design, assessment and timing procedures, statistical analyses and software implementation are provided in the Online Methods. We used AI assistants to help develop and test code and to draft and edit the manuscript. The authors take responsibility for the analyses, interpretation and final text.

