## Supplementary material for "Efficient search brings accessible protein design to the laptop": Online Methods

### Sequence–structure search and filtering

We combined pretrained models for backbone generation, sequence design and structure prediction, building on the iterative refinement described in Protein Hunter [4] and NISE [17], and related approaches in EvoPro [45], AF2cycler [46], HalluDesign [47] and RFOptimization [48]. We used the models without changing their weights or propagating gradients through them during the downstream searches.

| Search strategy | Sequence design and selection |
| --- | --- |
| Native | Assess the sequence returned by the generator. |
| Fixed-backbone sampling | Design multiple sequences against the original backbone without updating its structure. |
| Iterative refinement | Design 1 sequence, predict its structure and use that structure for the next round of sequence design. |
| Greedy search | Evaluate 4 new sequences per cycle and advance the highest-scoring candidate. |
| Beam search | Evaluate and retain 4 candidates in cycle 1. In subsequent cycles, evaluate 4 new sequences per retained parent and advance the 4 highest-scoring new candidates across the family. |

We defined a family as an original starting backbone and its descendants, rather than a cluster of structurally similar designs. Selection was performed independently within each family and, unless otherwise stated, only newly evaluated candidates could be advanced. Several selected candidates could descend from the same parent. With the standard beam of 4 parents and 4 proposals per parent, a complete search of T cycles evaluates $4 + 16(T - 1)$ candidates per starting backbone (100 over 7 cycles or 196 over 13 cycles). All scored candidates, including those not selected for further redesign, were eligible for inclusion in the reported yields. Search within the generative trajectories of RFD4 was analysed separately, counting the exported final designs rather than the intermediate states.

For protein interfaces, we ranked candidates by ipSAE(min), the lower of the 2 directional interface scores. The workstation ESMFold2-Full-guided searches used a 10 Å predicted aligned error (PAE) cutoff for ipSAE. Designs had to have ipSAE(min) ≥0.5 (≥0.65 for the stricter screen) and meet the specified binding-site contact criteria in the same prediction. The SUMO surveys instead used strict ipSAE(min) >0.5; peptide and ligand rewards and filters are defined below. Except in the SUMO surveys, we counted distinct passing sequences within each target, binder length and method, and counted each family with at least 1 passing design as productive. Yields from alternative methods sharing starting structures or sequences were not additive.

Designed minibinders used single-sequence inputs. We validated target multiple sequence alignments (MSAs) against the query sequence and supplied query-only inputs for chains specified without alignments, including in mixed aligned and unaligned complexes. Nanobody framework alignments are described below. Supplementary Table S1 reports the campaign budgets and outcomes.

### Workstation minibinder benchmarks

We compared the design strategies on NVIDIA RTX 5090 GPUs using PD-L1, IL-7Rα, insulin receptor, PDGFRβ and the TNFα trimer. Designs had to contact all specified hotspots within 8 Å. For TNFα, we scored the target chains together and accounted for trimer symmetry when mapping the hotspots.

| Generator | Binder length (residues) | Starting backbones per target | Search strategies and budgets |
| --- | --- | --- | --- |
| RFD3 or Boltz-2 X-token | 75 | 100 each | Fixed (5 sequences), iterative (5 cycles) |
| RFD3 (length comparison) | 75, 120, 150 | 100 per length | ESMFold2-Full iteration (5 cycles) |
| RFD4 (monomers) | 120 | 100 per method | Native, fixed (5), iterative (5), beam (7) |
| RFD4 (TNFα) | 120 | 100; 25 for iteration | Native, fixed (5), iterative (7), beam (7) |
| RFD3 (TNFα) | 120 | 100 shared | Iterative, greedy and beam (7 cycles each) |
| RFD4 native generative beam (TNFα, from noise) | 120 | 25 | 100 exported final designs before sequence deduplication |

| Target | PDB and source chain | Crop (PDB numbering) | Contact residues (PDB numbering) |
| --- | --- | --- | --- |
| PD-L1 | 5O45 A | 17–132 | 56, 115, 123 |
| IL-7Rα | 3DI3 B | 17–209 | 58, 80, 139 |
| Insulin receptor | 4ZXB E | 6–155 | 64, 88, 96 |
| PDGFRβ | 3MJG X | 124–312 | 207, 242, 267 |
| TNFα trimer | 1TNF A, B and C | 12–157 on each chain | A113 and C73 |

In the workstation input, the three TNFα chains were labelled B, C and D and numbered 1–146. The two contact residues correspond to B102 and D62.

For the 75-residue comparisons, fixed-backbone sampling and iteration shared the original backbones for each generator. Iteration used Boltz-2, epitope-conditioned Boltz-2 or ESMFold2-Full. The conditioned Boltz-2 searches supplied the hotspots at every refinement cycle; steering potentials were disabled in both Boltz-2 refinement conditions. Backbones at different binder lengths were independently generated. The 120-residue TNFα length comparison used the first 5 cycles of its 7-cycle iterative search. The offload and resident native RFD4 beam controls each used 25 TNFα starts and exported 100 end states, representing 27 and 28 distinct sequences, respectively. Each rate includes the full native search. The from-noise comparison used 25 independent starts.

SolubleMPNN used a sampling temperature of 0.1. The workstation ESMFold2-Full refinement and common assessment used 3 loops, 50 requested diffusion steps, fused kernels, chunk size 64 and an alignment depth cap of 128, with language-model dropout and masking and alignment-column masking disabled. Refinement used 1 sample and separate common assessment generated 5 samples.

### Comparator methods

| Method | Sampling budget | Definition of a starting family |
| --- | --- | --- |
| BindCraft2 v1.0.3 | Approximately 3 hours per target and binder length | Original trajectory |
| BoltzGen (120 residues) | 200 backbones and 5 inverse-folded sequences per backbone | Original backbone |
| Proteina-Complexa | Approximately 3 hours per target and binder length; 2 replicas per search group | Individual replica |

For each comparator, we distinguished the full set of available designs (including designs that did not pass native filters) from its native selections (labelled Native Pass in the figures). For BindCraft2, native selections comprised the final Accepted set, excluding internal passes absent from that set; we deduplicated ranked and refolded entries. For BoltzGen minibinders, we assessed all 1,000 candidates per target and separately considered native-filter passes, including those outside its final ranked set of 30. For Proteina-Complexa, we assessed both replicas per group and separately considered the native-selected replicas (Supplementary Figs. S2 and S4).

We excluded the 75-residue BoltzGen campaigns because they generated ubiquitin-like sequences and structures, and the 120-residue PD-L1 Proteina-Complexa campaign because it returned the target sequence and structure as the binder chain. Neither exclusion was counted as a zero-yield result.

### Common assessment and computational throughput

For workstation minibinder searches guided by ESMFold2-Full, we reused the search prediction for assessment. For other methods, we selected 1 of 5 common ESMFold2-Full predictions pseudorandomly (seed 20261023), using the first 64 bits of SHA256(seed|target|sequence_sha256) modulo 5. The selected sample was fixed across methods, cycles and thresholds and independent of score. Both confidence and contact criteria had to be satisfied in that prediction. The nanobody sampling rules differed, as described below.

Throughput was the number of distinct passing sequences or productive families per accounted hour. Workstation GPU-hours sum the intervals for which GPUs were reserved, including host work. Mac hours measure elapsed workflow time on one machine. We charged each workflow for generation and reused calculations, counted overlapping stages once, and included loading and orchestration unless specified otherwise. We excluded queue waits, separate qualification, retrospective analysis and held-out AF3 time. Cumulative rates use yield and cost through the same cycle.

For workstation methods not guided by ESMFold2-Full, we estimated the time for a single common assessment from the measured 5-to-1-sample runtime ratio, using 500 paired predictions for each of 15 target–length combinations. Only the prediction time was rescaled; other measured costs were unchanged. We did not extrapolate ratios between lengths. For 5 IL-7Rα BindCraft2 records at 75 residues, incomplete timing logs precluded rescaling and the original costs were retained. These are projected single-sample assessment costs rather than directly measured end-to-end single-sample campaigns.

The upstream filters and the inclusion of separate assessment costs differed between the reported comparisons:

| Comparison | Candidates and assessment | Workflow time |
| --- | --- | --- |
| Common ESMFold2-Full screen | All eligible outputs; common score and site filters, followed by AF3 where indicated | Generation, search and common assessment (reused or estimated as above) |
| Native selections → AF3 (120-residue minibinders) | BindCraft2 Accepted designs, BoltzGen native-filter passes or Proteina-Complexa selected replicas assessed directly with AF3; no ESMFold2-Full pass required | Complete native pipeline; separate assessment excluded |
| Native selections → ESMFold2-Full | ESMFold2-Full passes within each native subset | Complete native pipeline; separate assessment excluded |
| SUMO predictor surveys | Passing outputs, not necessarily distinct sequences | Initialisation and refinement, excluding separate common assessment |

For the 120-residue workstation minibinders, we compared each comparator's native selections with the candidates identified by applying the common ESMFold2-Full screen to all available designs (Supplementary Figs. S3 and S4). The Native Pass rows in Figs. 2c and 3b (ESMFold2-Full column) and Supplementary Fig. S4a show ESMFold2-Full passes within the native-selected subsets. In Fig. 1c, the AF3 column of Fig. 3b and Supplementary Fig. S4b,d, native-selection throughput instead counts direct AF3 passes irrespective of ESMFold2-Full. For the all-design comparisons, we included common ESMFold2-Full assessment time and required an ESMFold2-Full pass before AF3 qualification. We excluded separate AF3 time throughout. The 2 routes can yield overlapping sets of sequences, so their yields should not be added. For Supplementary Fig. S4c, we recalculated rates at the same ESMFold2-Full pass counts but excluded separate common assessment time. Nanobody and ligand comparisons are described separately below.

### Held-out AF3 assessment and statistical summaries

AF3 [11] provided a computational assessment held out from candidate generation and selection. The saved workstation PD-L1 nanobody and discarded-proposal backfill profiles used seed 101, 10 recycles, 200 diffusion steps and 5 samples, with target alignments capped at 128 rows, templates disabled and no epitope restraints during prediction. AF3 qualification required at least 3 of 5 predictions to satisfy both the specified ipSAE(min) threshold and the binding-site contact criteria in the same pose. Joint qualification additionally required an ESMFold2-Full pass. We assessed all ESMFold2-Full-qualified candidates, including discarded beam candidates. For the 120-residue minibinder comparator campaigns, each native-selected sequence also received 5 AF3 samples, irrespective of its ESMFold2-Full result. Unassessed candidates were not counted as failures. Holding out AF3 from the search does not imply independence of model training data or establish experimental binding.

We calculated sequence-level confirmation as the fraction of assessed, upstream-qualified distinct sequences that passed AF3. The upstream screen was either each comparator's native selection or the common ESMFold2-Full confidence and contact screen. We additionally calculated confirmation within each qualifying starting family and averaged the fractions with equal weight (Supplementary Fig. S3a,b). A zero denominator gave an undefined fraction. Pooled comparator counts in the Results sum the numbers of passing and assessed sequences across eligible target campaigns; these fractions weight sequences rather than targets or families. The comparator fractions and the shared-start Mac PD-L1 fractions are descriptive. Because AF3 was not applied to every generated sequence, these analyses measure conditional confirmation rather than the sensitivity or specificity of either upstream screen.

We calculated 95% percentile bootstrap intervals from 10,000 resamples of original starting-family components, including unproductive starts (base seed 20261104). Families sharing an identical sequence formed a single component, within which sequences were deduplicated. Undefined resamples were omitted and recorded. We suppressed intervals for boundary proportions and comparisons with fewer than 5 productive families or 3 productive components. Contrasts between methods used independent route resamples and were descriptive, without multiple-comparison adjustment.

The threshold curves (Fig. 2d; Supplementary Fig. S4d) are empirical step functions with inclusive thresholds. For joint qualification, the highest eligible cutoff was the lower of the contact-valid ESMFold2-Full score and the third-highest contact-valid AF3 score. For direct assessment of native selections, the curves vary only the AF3 cutoff. In Fig. 2d, we averaged the rates for the 4 monomeric targets with equal weight rather than pooling their counts and runtimes; TNFα was plotted separately. For the reported workstation fold improvements over the 3 comparator pipelines, we used their direct native-selection AF3 rates; the all-design, two-predictor rates are shown separately in Supplementary Fig. S4b,d. Geometric-mean fold improvements used matched targets, lengths and thresholds with positive comparator yields. Native RFD4 and BindCraft2 Accepted comparisons included all 4 monomers; BoltzGen included PD-L1 and IL-7Rα (the other 3 targets yielded no AF3-confirmed native passes); Proteina-Complexa included IL-7Rα, insulin receptor and PDGFRβ.

### Population progression and starting-family recovery

For Supplementary Fig. S1b we averaged all newly scored 120-residue proposals within each family at each cycle, then weighted families equally. This included discarded, repeated and off-epitope proposals. We calculated means for selected candidates separately. Cycle 1 was the first redesign. We resampled whole trajectories 2,000 times for pointwise 95% intervals and paired first-to-final changes (seed 20261108). Supplementary Fig. S1a gives the fraction of original starts with a passing descendant at each method’s full budget.

### Nanobody design

We generated starting CDR structures by replacing all CDR residues with X tokens in a fixed framework sequence, following Protein Hunter [4], or using epitope-conditioned RFD4 generation. ESMFold2 X-token initialisation did not supply explicit epitope conditioning. Subsequent sequence redesign used AbMPNN. Framework sequences and CDR lengths were preserved; nanobody MSAs retained framework information with the CDR columns masked and the query matched to each candidate. Alignments were supplied where supported.

For PD-L1, framework-based methods used 200 starts (25 per framework). BindCraft2 and BoltzGen yielded outputs from 163 and 128 starting structures, respectively. ESMFold2-Full-guided searches used their selected prediction from 5 samples, whereas for the other methods a majority of 5 common ESMFold2-Full predictions had to pass the score and contact criteria. For TNFα, we used 100 starts per method, 1 ESMFold2-Full sample per prediction, and compared native, fixed-backbone (5 proposals), iterative and beam search (7 cycles each). All ESMFold2-Full-qualified candidates received AF3 assessment. Runtimes included generation, search and common assessment as applicable (Supplementary Fig. S6a).

For the PD-L1 nanobody comparator rows in Fig. 2e, we assessed 24 distinct BindCraft2 Accepted designs and 128 final BoltzGen selections with the same ESMFold2-Full screen as the all-design rows. Native-subset rates use the 3.00-hour BindCraft2 budget or 2.02-hour BoltzGen runtime, whilst all-design rates also include common ESMFold2-Full assessment. Supplementary Fig. S6a reports joint ESMFold2-Full and AF3 results for the all-design comparator populations. Unlike the 120-residue minibinder comparisons, we do not report direct AF3 confirmation fractions for native-selected nanobodies. Proteina-Complexa was not evaluated for nanobody design.

The CDR ranges below are inclusive positions in the input scaffold sequence, counted from 1.

| Framework | PDB chain, if assigned | CDR1 | CDR2 | CDR3 |
| --- | --- | --- | --- | --- |
| Vobarilizumab | 7XL0 A | 26–33 | 51–57 | 97–110 |
| Caplacizumab | 7EOW B | 26–34 | 52–59 | 98–118 |
| Gefurulimab | 8COH A | 26–33 | 51–58 | 97–115 |
| Ozoralizumab ALB8 | 8Z8V B | 26–33 | 51–58 | 98–108 |
| Gontivimab | — | 26–32 | 52–57 | 100–116 |
| Isecarosmab | — | 26–32 | 52–57 | 99–108 |
| Sonelokimab | — | 26–30 | 50–55 | 97–111 |

| Framework | PDB chain, if assigned | CDR1 | CDR2 | CDR3 |
| --- | --- | --- | --- | --- |
| NbBcII10 FGLA | 3EAK A | 27–37 | 55–62 | 100–117 |

For TNFα, the first 4 frameworks in the table contributed 13 starts each and the remaining 4 contributed 12 each. For α-bungarotoxin, each framework contributed 29, 17, 17 and 3 starts for native, fixed-backbone, iterative and beam methods, respectively. Framework-specific recovery was the fraction of original starts yielding at least 1 passing design, using the target-specific filters with or without AF3 as indicated (Supplementary Fig. S6b).

### Structure predictors as X-token initialisers and refiners

#### SUMO minibinders and CDRs

We used the 96-residue Smt3 (SUMO) construct from the prediction benchmark for the minibinder and CDR surveys. No target epitope was specified for the minibinder screen. The prediction benchmark used residues 21–96 of PDB 3QHT chain A for its reference alignment.

We compared X-token initialisation with Boltz-2, IntelliFold Flash and IntelliFold Full, OpenFold3, Protenix Mini, Constraint and v2, and ESMFold2-Full, using independent starting structures with (HK1) and without (HK0) helix suppression. HK1 biased the initial residue draw away from helix-prone residues and towards serine, with a further penalty for local runs of helix-prone residues. HK0 omitted this bias. OpenFold3 used supported amino acids at the spike positions. Subsequent SolubleMPNN redesign used its standard sampling weights. Each condition used 5 starts at each of 60, 70, 80, 90 and 100 residues. The initial 375-backbone survey included the first 7 prediction profiles and an RFD3 control; the ESMFold2-Full extension added 50 backbones, using 50% X tokens, 3 loops, 50 requested steps, a cached SUMO MSA capped at 128 rows and an empty binder MSA. We excluded separate pilots and incomplete blocks. Each backbone was used for 5 fixed SolubleMPNN proposals and 5 iterative cycles with its initialiser (Boltz-2 for RFD3), with additional ESMFold2-Fast and ESMFold2-Full refinement branches from Boltz and RFD3 starts.

In a larger follow-up (Supplementary Fig. S5b), we generated 100 starts per initialiser (Boltz HK1, Protenix v2 HK1 and RFD3) using the same length distribution from 65 to 100 residues and compared fixed-backbone redesign with 5 iterative cycles using Boltz-2, ESMFold2-Fast, ESMFold2-Full or Protenix v2. The RFD4 comparison also used 100 starts and included native assessment. Only complete length blocks were included, regardless of score. Smaller matched-refiner controls used 25 shared starts per initialisation condition (Boltz HK0, HK1 or RFD3) and compared Boltz-2, ESMFold2-Fast and ESMFold2-Full (Supplementary Table S3).

For CDR initialisation, we tested the 8 predictor profiles and ESMFold2-Fast using 25 starts per profile across the 8 frameworks (4 Vobarilizumab and 3 per remaining framework). All CDR positions were X tokens during initialisation. Each starting structure entered 4 branches, comparing AbMPNN and AntiFold with 5 fixed-backbone proposals or 5 iterative cycles. The first fixed and iterative sequences were shared. Each branch therefore comprised 1,125 redesigned outputs from 225 starts; the initial X-token predictions were excluded.

We assessed the redesigned candidates with ESMFold2-Full (3 loops, 50 requested steps; separate assessments used seed 314159). The CDR assessments used an MSA depth cap of 128, whereas ESMFold2-Fast refinement was sequence-only. We reused ESMFold2-Full search predictions where applicable; this was not an independent assessment of ESMFold2-guided refinement. Qualification required ipSAE(min) >0.5, with an additional exploratory >0.4 threshold for CDRs. We counted passing outputs without sequence deduplication. Search times on the M4 Max included initialisation, sequence design and refinement, including loading and reused calculations, but excluded separate common assessment. Some runs coincided with other computer activity.

Matched timing controls and assessment-inclusive comparisons are reported separately in Supplementary Table S3.

We assigned secondary structure with PDB-REDO DSSP 4.6.1 [49,50] on the complete complexes, grouping H/G/I as helix, E/B as sheet and remaining assigned states as coil, including PPII. We required complete assignments for the binder (chain A) and averaged per-structure fractions across redesigned outputs from cycles 1–5. Supplementary Fig. S5c shows the first 100-residue HK0 starting structure for each predictor, selected by run order before redesign, aligned on SUMO residues B21–96.

#### Statistical analysis of the predictor survey

We used exact two-sided permutation tests on the number of passing outputs per starting family (0–5), exchanging paired families for shared starts and permuting independent starts within length strata. We also tested the presence of at least 1 pass per family. Tests were specified after inspecting descriptive results and were not preregistered. Holm correction was applied separately to the 38 original contrasts for each endpoint and to the 6 larger follow-up contrasts. Marginal 95% percentile intervals used 20,000 whole-family bootstrap resamples preserving pairing and length allocation (seeds 20261005 and 20261007). Sensitivity analyses accounted for seed reuse, length blocks and previously used starts. These tests assume exchangeability of families or blocks, not independent campaign replication. Runtime comparisons and retrospective stopping analyses were descriptive (Supplementary Table S3).

### Prediction time, memory and reference agreement

We benchmarked 11 prediction profiles on a MacBook Pro with an M4 Max (40 GPU cores, 64 GB unified memory) and compared supported configurations on a dual-RTX 5090 workstation (32 GB device memory per GPU, 1 GPU per job). We measured 5 seeds (42–46) per condition after warmup, reporting mean request time ± sample s.d. Request time was synchronised wall-clock time including preparation and output writing, but excluding model loading, asset verification, warmup and MSA generation (Fig. 3a; Supplementary Fig. S7 and Table S4).

| Reference protein | Input length | Experimental reference and Cα alignment |
| --- | --- | --- |
| SUMO | 96 | 3QHT chain A, residues 21–96 |
| T4 lysozyme | 164 | 2LZM |
| Maltose-binding protein | 370 | 1OMP, whole chain |
| Citrate synthase dimer | 916 | 6K5V biological assembly 1, residues 23–452 per chain |

We calculated Cα RMSD using a single rigid-body fit, allowing permutation of the identical chains of the citrate synthase dimer (860 aligned Cα atoms). For maltose-binding protein we also fitted the domains independently using masks 1–108 and 263–311, and 113–258 and 320–370. All completed predictions were included, including those flagged for geometry problems. These measurements assess agreement with known reference structures rather than held-out prediction accuracy.

All Mac profiles ran on the 64 GB machine. The earlier SUMO comparisons separated implementation changes at matched settings from changes in inference budget (Supplementary Fig. S7b,c).

| Prediction profile | Precision and sampling | Input or memory setting |
| --- | --- | --- |
| Mac ESMFold2 | BF16 trunk, 3 loops, 50 requested steps, 1 sample | ESMFold2-Full used a cached alignment capped at 128 rows. Fast and Fast-600M used sequence alone. |
| Mac Fast-600M standard / low memory | Same sampling | Transition chunk size 0 / 32 and cache 4,096 / 512 MiB, respectively |
| CUDA comparable budget | Matched nominal sampling, 1 sample | MSA depth 128, Fast query-only |
| CUDA optimised | Fresh workers, seeds 1–5. Boltz, IntelliFold and Protenix used 200 steps. ESMFold2 used 3 loops and 50 steps. | Supplied MSA of 8,523 rows, subject to native preprocessing limits. Fast also received alignment-derived features. |

CUDA ESMFold2 used FP32 folding weights, BF16 ESMC and mixed-precision fused operations. Cold-worker measurements included loading. Kernels, precision and chunking differed across platforms. With comparable budgets, IntelliFold Full and Protenix Constraint each exhausted RTX 5090 memory on all 5 attempts. Of these, only IntelliFold Full completed under the separately optimised profile (Fig. 1c and Supplementary Fig. S7d–i). Untested conditions were recorded as missing.

Memory was sampled every 0.5 s, reporting the largest of the 5 per-request peaks in GiB. On the Mac we measured the Darwin accounted footprint of the process tree, including compressed memory and GPU/IOKit charges; on CUDA we measured device use or allocator allocation/reservation as specified in Supplementary Table S4 and Fig. S7. These quantities are not equivalent measures of physical residency, and brief peaks may be missed. They do not establish minimum RAM requirements for other Mac configurations.

### Retrospective experimental calibration

We evaluated 9 predictors on 563 designs from an earlier monoclonal primary screen. Cohort membership was fixed from the experimental records before scoring. Targets were SUMO (326 designs), ALFA (108), Myc (40), thioredoxin A (33), hTEV60 (33) and protein A (23). The set comprised 208 RFdiffusion designs, 133 BindCraft designs, 211 designs obtained by partial diffusion of BindCraft outputs and 11 AlphaProteo designs. We predicted each recorded design once per model and used the experimental affinity-validation flag as the positive endpoint (85 designs). A primary-screen signal alone did not qualify. We calculated pooled and target-specific average precision (AP) for ipTM, ipSAE(min) and BindCraft2's ipDAE [15], treating identical scores as ties. For ipDAE, we used 8 Å Cα interface contacts and PAE matrices; predictions without interface contacts ranked below scored designs. OpenFold3 lacked PAE and was evaluated using ipTM only. Myc was included in the pooled analysis but had no labelled hits for target-specific AP.

We used the highest pooled AP for each predictor to calculate precision and recall at shortlist sizes of 10, 25, 50, 100, 150, 250 and 563. Exact AP ties favoured ipTM, then ipSAE(min), then ipDAE. For ties across a shortlist boundary, we multiplied the remaining places by the hit fraction among tied designs. Metric selection and evaluation used the same labels. For ESMFold2-Full we also applied strict cutoffs of 0.1–0.9 in increments of 0.1 and at 0.65 (Supplementary Fig. S8). Precision was undefined for an empty shortlist.

| ESMFold2-Full ipSAE(min) | Precision (confirmed binders / shortlisted designs) | Recall (recovered / confirmed binders) |
| --- | --- | --- |
| >0.5 | 56/135 (41.5%) | 56/85 (65.9%) |
| >0.65 | 38/74 (51.4%) | 38/85 (44.7%) |

The Fast-600M comparison used the same sequences, seed 42, 1 sample, 3 recycles, 50 steps, empty MSAs, chunk size 0 and a 4,096 MiB cache in a resident model. The checkpoint included

Synthyra's adapted confidence head [51]; the effects of the encoder, folding model and confidence head were not isolated. Request times excluded loading and alignment generation.

### Shared-start Mac PD-L1 comparison

We compared native assessment, 5 iterative cycles and 7 beam cycles using the same 50 RFD4-generated 120-residue minibinder backbones on the M4 Max (50, 250 and 5,000 candidates, respectively). We used PD-L1 residues A17–132 from 5O45, mapped to B1–116, requiring a heavy-atom contact within 8 Å of each hotspot (Y40, M99 and Y107 in the crop). The Mac and workstation PD-L1 inputs shared identical coordinates for all 914 heavy atoms. The workstation input also contained 903 hydrogens. RFD4 used its full 60-step schedule with optimised Metal kernels. SolubleMPNN used temperature 0.1 with cysteine excluded, and ESMFold2-Full used resident BF16 trunk inference, 3 loops, 50 steps, seed 42, 1 sample, target MSA depth 128, empty binder MSA, chunk size 0 and a 4,096 MiB cache, processing 25 families per cycle wave.

All distinct ESMFold2-Full-qualified sequences received 5 AF3 samples, using the joint criteria above. Each method included the full shared generation cost and its active execution time; refinement reused search predictions without separately charging native assessment. The beam search coincided with other desktop CPU activity. The rates in Figs. 1c and 3b therefore describe complete design workflows (excluding separate AF3 time), not isolated hardware performance. We compared the laptop results with the RTX 5090 comparator campaigns using both the direct AF3 assessment of native selections (native pipeline cost only) and the common ESMFold2-Full/AF3 screen across all designs (including the common ESMFold2-Full assessment cost). Earlier Mac cohorts were not pooled with this comparison (Supplementary Tables S1 and S2).

### Local protein-target campaigns

All local campaigns used the M4 Max. Unless specified below, the reported workflow time included generation, search, assessment and production overheads, with shared costs counted as described above.

| Target | Source structure or sequence | Segment used | Site assessed |
| --- | --- | --- | --- |
| α-Bungarotoxin | Chain B of the supplied predicted partner-bound complex | B1–74 | Partner-binding surface (13 residues listed below) |
| HA tag | PDB 5XCS, chain C, residues 1–9 | YPYDVPDYA, positions 17–25 of a 41-residue construct | Any 5 of 9 core residues |
| Myc tag | PDB 2OR9, label chain E (author chain P), label residues 1–10 | EQKLISEEDL, positions 17–26 of a 42-residue construct | Any 5 of 10 core residues |
| Mal d 1, EP1 | ESMFold2-Full model of UniProt Q40280 | B1–159, including initiator Met | Any 2 of Thr11, Ser108 and Ile113 |
| Mal d 1, EP2 | Same model | B1–159 | Both Glu46 and Lys71 |

#### α-Bungarotoxin minibinders and nanobodies

We compared RFD3 fixed-backbone and iterative searches (248 and 184 starts; 5 fixed proposals and 7 iterative cycles) and used retrospective 4-hour allocations for RFD3 greedy and beam search. For the latter, we sampled whole families from their original 100-start pools in 10,000 outcome-blind allocations (seed 20261026). The central 95% ranges describe allocation variability rather than independently replicated campaigns. For RFD4, native, fixed, iterative and beam routes used

305, 157, 161 and 20 independently generated minibinder starts, or 232, 136, 136 and 24 nanobody starts, respectively. Fixed, iterative and beam searches used 7 proposals or cycles; nanobodies used AbMPNN, with 3 ESMFold2-Full recycles, 50 steps, cached target alignment and CDR-masked framework alignments capped at 128 rows. Matching framework alignments were reconstructed for AF3 because the original Mac files were unavailable. Qualification used ESMFold2-Full ipSAE(min) ≥0.5 or ≥0.65 and the common partner-binding patch contact criterion, followed by the joint AF3 screen. Patch contact required at least 1 of the specified target residues (B28, B29, B30, B31, B32, B33, B34, B36, B51, B52, B53, B54 and B56 in the 74-position target) within 5 Å of a binder heavy atom, excluding H and D; any binder residue could satisfy this criterion for nanobodies.

### HA and Myc tags

Both synthetic peptides carried the same 16-residue XTEN sequence (SGSETPGTSESATPES) on each side of the core. We omitted the terminal Asn of the 2OR9 peptide. Structure-conditioned generation preserved the internal geometry of the experimental core backbone (N, Cα, C and O), leaving the side chains and flanks flexible. In the fully flexible arm we supplied only the target sequence and the flank exposure conditions. In both arms, the Cα atoms of the three flanking residues on either side of the core were marked as exposed during generation. Neither arm specified individual tag residues as hotspots.

We generated 75–120-residue RFD4 binders against these constructs and used 7-cycle SolubleMPNN/ESMFold2-Full beam searches (3 recycles, 50 steps, 1 sample, query-only target alignment). We replaced ipSAE(min) with the confidence reward $Q = (\text{tag-core mean pLDDT}/100)/[1 + (\text{contact PAE}/5\ \text{Å})^2]$. Contact PAE was the larger of the 2 directional mean PAEs over contacting residue pairs. Qualification required tag-core mean pLDDT ≥60, contact PAE ≤8 Å and ≥5 tag-core residues contacting binder heavy atoms within 5 Å; the stricter screen used ≥70 and ≤5 Å with the same contact requirement.

For HA, we assessed 500 flexible and 100 structure-conditioned native sequences. Initial beam searches shared 21 selected flexible families; the stronger chemistry and chemistry-only comparisons used a prespecified random subset of 10 of these families. For Myc, we assessed 100 native sequences per conditioning mode and refined 8 flexible and 13 structure-conditioned families in a pooled campaign.

We defined H as the number of distinct tag polar sites hydrogen-bonded to the binder, U as the number of buried unsatisfied polar sites (Udeep + Uboundary) and Ueff = Udeep + 0.25 Uboundary. The rewards were:

| Selection | Reward |
| --- | --- |
| Confidence | Q |
| Initial chemistry control | Q + 0.10 H/(H+4) − 0.10 U/(U+4) |
| Revised chemistry control | Q + 0.05 H/(H+4) − 0.10 Ueff/(Ueff+4) |
| Confidence + chemistry (labelled ×4 in Supplementary Fig. S10) | Q + C |
| Chemistry only | C |

Here C = 0.20 H/(H+4) − 0.40 Ueff/(Ueff+4). Hydrogen bonds required a donor–acceptor heavy-atom distance ≤3.5 Å and a donor–H–acceptor angle ≥130°. Unsatisfied sites lost ≥1 $Å^2$ of SASA upon binding and had no qualifying intra- or intermolecular hydrogen bond. Deep sites had complex SASA ≤0.1 $Å^2$, and boundary sites >0.1 and ≤1 $Å^2$, including the attached hydrogens in the site SASA. The diagnostic hydrogen-bond count used nonterminal HA-core–binder pairs rather than distinct engaged tag sites. Binder burial included XTEN flanks; tag hydrogen-bond counts excluded them. For repeated sequences, we used the highest-Q qualifying pose for chemistry summaries of relaxed-screen passers, omitting unavailable chemistry measurements rather than assigning zero.

The HA campaign accounts included the full 500-start screen for the original searches, or 10/21 of that time for the 10-family extensions, plus their measured beam times. These are allocated screening costs, not directly measured subset campaigns. The campaign yields included eligible native-screen sequences from the relevant families. The matched comparison in Supplementary Fig. S10 uses beam candidates only, excluding the native-screen sequences, without assigning unmeasured subset runtimes. Myc included both 100-start screens and its pooled beam time.

#### Mal d 1 epitopes

We predicted the full canonical Mal d 1 sequence with ESMFold2-Full and used the same target coordinates for both epitopes. To retain the intended site, at least 2 specified target residues (2 of 3 for EP1 and 2 of 2 for EP2) had to lie within 5 Å of binder heavy atoms, and at least 3 distinct binder residues had to contact the specified hotspots within this distance. We also required ESMFold2-Full ipSAE(min) ≥0.5 or ≥0.65. After initial screening, we advanced the highest-scoring on-site candidate per family into up to 5 further iterative or 7 beam cycles. Direct searches included the opening redesign within the cycle budget. Beam searches retained up to 4 on-site candidates and stopped advancing a family if none of its new candidates retained the epitope. Previously passing candidates remained eligible. In the epitope-guided Boltz-2 route, Boltz predictions determined advancement, with separate unconstrained ESMFold2-Full assessment.

| Generator and route | EP1 starts | EP2 starts |
| --- | --- | --- |
| RFD3 initial screen (5 proposals per start) | 500 (121 advanced) | 500 (75 advanced) |
| RFD4 native | 127 | 311 |
| RFD4 fixed (5 proposals) | 58 | 311 |
| RFD4 direct iteration | 132 | 133 |
| RFD4 direct beam | 58 | 93 |
| RFD4 native + fixed screen, then beam | — | 311 (25 advanced) |
| RFD4 revised rigid-target screen, then beam | — | 100 (14 advanced) |

RFD3 beam search was not tested on EP1. The EP1 RFD4 fixed control used the 4 opening beam proposals and 1 additional fixed sample per start, with screened iteration from 9 on-site families. For the revised EP2 experiment, we held the target heavy atoms rigid and specified both hotspots (B46 and B71) at the whole-residue level, assessed native and 5 SolubleMPNN sequences per start, and continued beam search from the 14 on-site families. Screened searches included the full cost of the original screen, including unsuccessful starts. These campaigns used ESMFold2-Full without AF3 assessment (Fig. 3e; Supplementary Fig. S9b,c).

### Ligand specification, search and motif assessment

#### Chemical specification and geometry

| Target and campaign | Molecular input | Geometry used for assessment |
| --- | --- | --- |
| Fluorescein hydroxyethylamide (Fig. 4b) | Fluorescein derivative with an explicit hydroxyethylamide substituent, supplied as SMILES to Boltz (ligand chain B) | After alignment to the parent on protein Cα atoms, Cα RMSD <2.5 Å at every round and ligand heavy-atom RMSD <2.5 Å from round 3 |
| Free biotin, Boltz-guided NISE and modular searches (Fig. 4c–e) | D-biotin with a free terminal carboxyl group | Each specified core atom (C31, S20, C29, C32, N24, C30, N23, O17 and C21 in the campaign files) within 6 Å of a protein heavy atom, plus a viable carboxamide linker exit |

| Target and campaign | Molecular input | Geometry used for assessment |
| --- | --- | --- |
| Biotin, motif scaffolding (Fig. 4f) | Streptavidin biological assembly 1, PDB 3RY2, biotin BTN A5001 and its 9-residue pocket | The same biotin contact and exit criteria, with separate holo confidence and apo motif RMSD assessments |

We represented charge and stereochemistry with RDKit [42] and displayed ligands with 3Dmol.js [52]. A directed non-ring bond separated the recognition core from its presentation linker. Verified graph correspondence preserved atom selections through Boltz standardisation and visualisation. Users could select a computed conformer or an observed conformation from an exact-identity PDB match. RFD3 and RFD4 used SDF conformers. Boltz generated coordinates from SMILES.

| Biotin conformer analysis | Recorded setting |
| --- | --- |
| Embedding and minimisation | 100 ETKDGv3 embeddings, seed 20260811. MMFF94s with UFF fallback. |
| Strain and clustering | 61 conformers within 20 kcal/mol of the minimum. Butina clustering at 1.25 Å symmetry-aware core RMSD yielded 4 clusters. Each was represented by its lowest-energy member. |
| Allocation | The cluster fraction, floored at 0.05, was multiplied by 1 + min(2, ln(1 + number of exact-identity PDB matches)). We normalised these weights across eligible clusters. |

Generation conditioning and acceptance filters were specified separately. Each designated contact atom had to lie within the requested distance of protein heavy atoms. Relative atom exposure was the bound SASA divided by isolated-ligand SASA in the same conformation (1.4 Å probe). For free biotin, we evaluated the exit of a carboxamide linker rather than simply requiring the terminal acid oxygen to be exposed. We sampled trans amide extensions at 115°, 120° and 125° over 24 azimuths. An open exit required at least one eighth of the nominal 120° orientations to satisfy standard clash limits and admit a 1.4 Å solvent probe, with a forward-access check. A restricted exit admitted a 1 Å probe along at least one permissive straight or certified curved path. The production biotin filter rechecked initially non-open poses with 72 azimuths, 384 rays and a 0.5 Å grid. Open and restricted exits passed the linker criterion; blocked or unresolved exits failed. All other enabled contact and exposure criteria also had to pass. Supplementary Fig. S11 illustrates the classification using 24 sampled directions for streptavidin bound to free biotin (3RY2) or a biotin–fluorescein conjugate (4BX7); the experimental structures illustrate the geometry criterion, rather than validating designed pockets.

### NISE and alternative ligand selectors

We combined de novo pocket generation with NISE sequence expansion, prediction and selection [17]. The Boltz reward was $B = P(\text{bind}) + \text{ligand pLDDT}/100$ (range 0–2), where $P(\text{bind})$ is the predicted binding probability. The alternative NESSO reward [43] was $P(\text{bind}) + (1 - \text{cropped protein–ligand entropy})$, using the pocket-cropped distogram entropy normalised by the logarithm of the number of distance bins. These scores were analysed separately. For Fig. 4b,c we plotted the best geometry-eligible Boltz score at each observed cycle for 6 fluorescein hydroxyethylamide families (85 family-cycles) and 8 biotin families from each of Boltz X-token and RFD3 generation. For biotin, both searches requested 64 LASErMPNN proposals per parent in the opening round and 32 thereafter at temperature 0.5, retaining up to 3 parents per trajectory. The search allowed up to 30 rounds with a minimum improvement of 0.01 and patience of 4. In the RFD3-started run, the Boltz profile changed at cycle 4 from 200 to 25 diffusion steps and from an MSA-depth cap of 16,384 to 128, with 3 recycles throughout. The trajectories therefore illustrate within-run optimisation.

We also tested NESSO-guided NISE from the 8 shared Boltz X-token biotin starts, using Boltz for structure prediction where required: 736 of 4,128 proposals underwent Boltz structure prediction and none required Boltz affinity prediction. The objective improved in 6 families. Some original selected coordinates were unavailable for reassessment against later geometry criteria. This was separate from the ESMFold2-Fast/NESSO beam comparison below.

### Modular ligand searches

We required B ≥1.7 plus the specified pocket contacts and linker exit for Boltz qualification, or a NESSO score ≥1.3 and the geometry criteria for the ESMFold2-Fast/NESSO beam. The latter was not reassessed using the Boltz affinity model. All scored candidates, including those not advanced, were eligible for reporting within their respective searches.

| Generator and search | Starting families | Budget |
| --- | --- | --- |
| Boltz X-token or RFD3, fixed/iterative | 100 each | 5 outputs per start |
| RFD3, Boltz greedy | 100 | 10 cycles |
| RFD3, Boltz beam | 100 | 13 cycles |
| RFD4, native-seeded Boltz beam or ESMFold2-Fast/NESSO beam | 25 shared | 13 cycles (4,900 proposals per search) |
| RFD4, LASErMPNN-seeded Boltz beam | 25 sampled from 50 additional-conditioning starts | 4 seed proposals per start, then 13 cycles |
| RFD4, native/fixed pilots | 50 per conditioning mode | 1 native and 4 fixed sequences per start |
| RFD4, native latent search | 25 | 2 parents, 2 branches, 2 checkpoints; 250 assessed final outputs |

For LASErMPNN-seeded beam, we selected the seed with the highest B per family. Geometry was applied for reporting rather than seed selection or advancement in this route. In the hotspot-only and additional-ligand-conditioning native/fixed pilots, all 500 structures were predicted but only 246 affinity scores entered the pilot comparison; missing scores were not failures. Fig. 4d and Supplementary Fig. S12a,b show the resulting rates and cumulative yields. Supplementary Fig. S12c shows recovery of families failing geometry at their first assessed cycle, and the fraction subsequently satisfying both geometry and score.

Boltz-based timings on the M4 Max included generation, prerequisite predictions and structure/affinity assessment, allocating overlapping intervals without double-counting and excluding unrecorded preparation, loading/orchestration gaps and aborted work. ESMFold2 stages used synchronised model-call durations within these accounts. The LASErMPNN-seeded search included all 100 prerequisite structure and affinity assessments but counted only subsequent candidates in its yield; native latent timing already included its Boltz callbacks. The NESSO beam used a broader timing definition, including all active execution attempts, startup, CPU work and reporting, as well as generation and native-parent assessment, but excluding pauses and queue waits. Thus, the Boltz and NESSO throughputs are neither identically timed nor assessed against a common binding-confidence threshold.

### Motif scaffolding

We used 10 matched 175-residue RFD4 scaffolds containing 9 fixed residue identities from the streptavidin biotin pocket (1 generated on the Mac and 9 on CUDA). The reference pocket comprised Asn23, Ser27, Tyr43, Ser45, Trp79, Trp92, Trp108 and Asp128 from chain A and Trp120 from the symmetry-related copy of chain B in the biological assembly (3RY2 author numbering). Native sequences received 1 untemplated holo and 1 apo Boltz prediction. On RTX 5090 GPUs, we performed 13-cycle LASErMPNN beam searches for each of 3 rewards (1,960 candidates per reward), sharing the opening proposals and fixing motif identities. Motif-template-guided holo predictions supplied structures for further redesign, whereas separate untemplated holo and apo predictions supplied the ranking and reporting scores. The 3 rewards were $B/2$ for binding confidence, $R = 1/[1 + (\text{apo motif RMSD}/2\ \text{Å})^2]$ for apo recovery, and $0.5(B/2) + 0.5R$ for the combined search. We imposed no minimum quality gate for advancement.

Apo motif RMSD was calculated across 51 motif atoms using a proper-rotation fit, equal total weight per motif residue and the chemical symmetries of Asp and Tyr. Boltz-2 holo and apo structure predictions used 3 recycles, 25 steps, 1 sample and empty MSAs; holo affinity used 5 recycles, 50 steps and 1 sample. We reported designs meeting B ≥1.7, apo motif RMSD ≤2 Å, or both. Geometry-qualified endpoints additionally required the holo pose to satisfy all 9 specified ligand atom contacts (C2, S1, C6, C5, N1, C4, N2, O3 and C3 in the motif run’s atom naming) within 6 Å and the linker-exit criterion, including for the apo-only endpoint. Analyses with and without the geometry filter used identical time denominators (Fig. 4f; Supplementary Fig. S12d). Each search included generation, native assessment and its own full search and geometry calculations, including selected-parent template guidance; the unavailable Mac scaffold generation cost was excluded consistently. Native-only geometry time was attributed as the sum of per-pose calculations rather than measured as a separate end-to-end campaign.

### Molecular visualisation

We rendered structures in UCSF ChimeraX [53] from the scored PDB/mmCIF files, using rigid-body alignment only and matched orientation and scale where applicable. The workflow illustration in Fig. 1a uses a recorded PD-L1 starting design and its first redesigned candidate; the branching is schematic. The Mal d 1 overlay aligns 2 independently predicted complexes on all 159 target Cα atoms and is not a prediction of simultaneous binding. In Fig. 4f, the experimental streptavidin pocket (3RY2, both contributing subunits) and the selected binding-only candidate's predicted holo and apo structures are shown at the same scale after alignment on the motif backbone. For the illustrated NESSO example, we used a labelled Boltz re-prediction because the original coordinates were unavailable; that prediction contributed no reported score, yield or runtime.

### Application implementation and reproducibility

iProteinStudio connects pretrained models through a native SwiftUI application. ProteinMPNN and its soluble weights [54], AbMPNN [55] and AntiFold [56] supplied sequence proposals. LASErMPNN supplied ligand-conditioned proposals in NISE [17,57]. The predictor suite included Boltz-2 [58], IntelliFold [59], Protenix [60] and OpenFold3 [61]. We used the directional ipSAE definition [62] for protein interfaces. The local implementations included the OpenFold3 MLX port by Geoffrey Taghon and contributors, the ESMFold2 port by Fausto Milletari and contributors, and the RFdiffusion3 port by javierbq and contributors [63,64,65]. Chunking, model residency and prepared-input reuse reduced memory use or repeated work. The project maintains engine dependencies and model weights separately.

The graphical interface, standalone command line and MCP servers use the same job execution system. Input configurations, software identities, checkpoints and results are saved for reproducible execution and recovery. MCP provides separate inspection and execution permissions, and submitted job settings are validated before execution. Candidate exports preserve sequences, predicted structures, scores and ancestry; retrospective filtering does not change the original results. Prepared-input inference runs locally, whereas installation, optional remote alignment generation and external assistants may require network access.

For Fig. 1b, the assistant imported PD-L1 (5O45) and submitted a 3-start, 120-residue RFD4/SolubleMPNN/ESMFold2-Full beam search against Tyr56, Met115 and Tyr123. The graph shows median proposal scores across 5 cycles (204 proposals). The Studio viewer shows the highest-scoring candidate contacting all 3 hotspots within 5 Å. The 50-start benchmark used an 8 Å cutoff.

T.J.F. used AI assistants, including OpenAI Codex and Anthropic Claude, to help implement and test software and prepare figures, and used OpenAI tools to help draft and revise the manuscript. The authors directed the work and take responsibility for the code, analyses and manuscript.


### Prospective experimental characterisation

We ordered 14,346 designs across 8 targets, comprising 7,441 minibinders, 2,925 nanobodies and 3,980 ligand-binding proteins (Supplementary Table S5). Of these, 13,685 came from the pooled order and 661 fluorescein entries were matched to NISE selections by identifier and exact protein sequence. We counted each multi-route sequence once under its combined attribution. Experimental binding measurements are pending.

33. Apple. Accelerated PyTorch training on Mac. Apple Developer documentation. Source

34. Apple Machine Learning Research. MLX: an array framework for Apple silicon. Documentation. Source

41. Fry, B. CARPdock: GPU-accelerated docking onto protein backbones. Source repository (accessed 5 October 2026). Source

42. RDKit developers. RDKit: Open-Source Cheminformatics. Documentation (accessed 6 November 2026). Source

51. Synthyra developers. ESMFold2 confidence-head training and model contracts. Training and evaluation documentation (accessed 28 October 2026). Source

57. Polizzi laboratory. LASErMPNN: ligand-conditioned protein sequence design and sidechain packing. Software. Source.

58. Passaro, S. et al. Boltz-2: Towards Accurate and Efficient Binding Affinity Prediction. bioRxiv (2025). Source.

59. Qiao, L. et al. IntelliFold-2: Surpassing AlphaFold 3 via Architectural Refinement and Structural Consistency. bioRxiv (2026). Source.

60. Zhang, Y. et al. Protenix-v2: Broadening the Reach of Structure Prediction and Biomolecular Design. bioRxiv (2026). Source.

61. OpenFold Consortium and AlQuraishi laboratory. OpenFold3. Software. Source.

62. Dunbrack, R. L. Jr. Rēs ipSAE loquuntur: What’s wrong with AlphaFold’s ipTM score and how to fix it. bioRxiv (2025), version 2. Source.

63. Taghon, G. and contributors. OpenFold3 for MLX. Software. Source.

64. Milletari, F. and contributors. ESMFold2 for MLX. Software contribution. Source.

65. javierbq and contributors. RFdiffusion3 for MLX. Software. Source.
