## Supplementary for "Efficient search brings accessible protein design to the laptop"

### Supplementary Information

#### Supplementary Notes

##### Supplementary Note 1 | Structure predictors as X-token initialisers and refiners

Building on Protein Hunter [4], we tested whether 8 structure-prediction profiles could generate starting backbones for SUMO minibinders and whether 9 profiles could generate nanobody CDR structures. Within each profile, we used the same starting structures for fixed-backbone sampling and iterative refinement (Supplementary Fig. S5a,d).

After sequence redesign and assessment with ESMFold2-Full, the minibinders generated from IntelliFold backbones contained more β-sheet structure than those generated from Protenix Mini or ESMFold2-Full backbones (Supplementary Fig. S5a). To illustrate the differences in the starting structures themselves, we show the first 100-residue backbone generated by each profile without helix suppression (Supplementary Fig. S5c).

Helix suppression had mixed effects on the number of designs that passed our filters. For Boltz, it reduced the mean helical content from 47% to 30%, increased the β-sheet content from 8% to 13%, and increased the number of passing designs from 1 to 3 of 125 iterative outputs. OpenFold3 and IntelliFold Flash also produced less helical designs, but the numbers of passing designs fell from 4 and 2, respectively, to 0. The designs generated from ESMFold2-Full backbones remained approximately 46% helical under both conditions, with no passes among the 500 fixed-backbone and iterative outputs. The conditions with and without helix suppression used independently generated backbones. Of the X-token methods, Protenix v2 with helix suppression produced the most passing designs (6 of 125); the RFD3–Boltz control yielded 9 of 125 (Supplementary Fig. S5a).

When we started from RFD4 backbones, fixed-backbone redesign yielded 64 passing designs from 500 outputs, compared with 99 and 109 after iterative refinement with ESMFold2-Full and Protenix v2, respectively. However, fixed-backbone redesign was the most efficient of the 3 methods, yielding 73.3 passing designs per search hour, compared with 54.8 for ESMFold2-Full and 19.5 for Protenix v2 refinement (Supplementary Fig. S5b).

For nanobodies, we generated 25 starting structures per prediction profile across 8 frameworks, using X tokens in the CDRs. Of the 1,125 outputs from 225 starting structures per iterative method, 16 designs from 10 starts passed our filters with AbMPNN, compared with 1 design from 1 start with AntiFold. Fixed-backbone sampling yielded 2 passing designs with AbMPNN and none with AntiFold. Based on this comparison on SUMO, we chose AbMPNN for subsequent nanobody campaigns. The importance of considering the computational cost was again apparent for IntelliFold Full: iterative AbMPNN yielded 3 passing designs compared with 2 from fixed-backbone sampling, but at 0.41 rather than 1.62 designs per search hour (Supplementary Fig. S5d and Table S3).

We used a strict ESMFold2-Full ipSAE(min) cutoff of >0.5, and additionally show an exploratory cutoff of >0.4 for nanobodies (Supplementary Fig. S5d). Counts refer to passing outputs, which may include repeated sequences. Search time includes initialisation and refinement but excludes separate common assessment.

##### Supplementary Note 2 | Illustrative campaign costs

To illustrate the computational expense of published design campaigns, we used the GPU rental rates quoted by Lambda on 12 October 2026: US$4.29 per H100-SXM GPU-hour and US$1.99 per A100-SXM 40-GB GPU-hour [9]. The estimates below are rental equivalents rather than the authors’ actual expenditure.

| Workload | GPU-hours | Illustrative rental equivalent |
| --- | --- | --- |
| ESMFold2 higher-compute minibinder campaign, per target [8] | Approximately 2,400 H100-hours | US$10,296 |
| ESMFold2 higher-compute single-chain variable-fragment campaign, per target [8] | Approximately 7,700 H100-hours | US$33,033 |
| BoltzGen, 60,000 candidates at the representative 200-total-residue size [7] | Approximately 717 A100-hours | US$1,426 |

The ESMFold2 workloads include candidate generation and ensemble ranking. For each of its 10 novel targets, BoltzGen generated 60,000 nanobodies and 60,000 other protein binders [7]. For a representative 200-residue binder–target complex, the reported times were approximately 6 s for generation, 1 s for inverse folding and 36 s for refolding. For a set of 60,000 candidates, this corresponds to approximately 717 A100 GPU-hours (60,000 × 43 / 3,600). For both sets, the equivalent would be approximately 1,433 A100 GPU-hours, or US$2,852. The actual campaigns used different target lengths and numbers of stages, and the A100 memory variant was unspecified.

The estimates exclude training, any additional prediction stages, CPU filtering, setup, idle time, storage, data transfers, taxes and experimental validation. Differences in the hardware, utilisation and timing definitions prevent a direct comparison of these costs across studies or with the search-only runtimes reported here.

#### Supplementary Tables

The Supplementary Tables S1–S5 workbook (Excel) contains the full tables. Its Contents sheet lists the worksheets for each table. Selected results from Tables S1–S3 and the prediction and order summaries from Tables S4 and S5 appear below.

##### Supplementary Table S1 | Computational design benchmarks

The full table gives sampling budgets, design and family counts, and runtimes for the workstation and laptop campaigns. The Online Methods identify the target structures, residue numbering and contact criteria used in these benchmarks. The excerpt below shows the 120-residue RFD4–ESMFold2-Full beam search across the four monomeric targets on RTX 5090 GPUs. A sequence passed if both ESMFold2-Full and AF3 met the ipSAE(min) threshold of 0.5 and the epitope contact criteria. A productive family yielded at least one such sequence. Throughput excludes the separate AF3 assessment time.

| Target | Passing sequences | Productive families (of 100) | Passing sequences per GPU-hour |
| --- | --- | --- | --- |
| PD-L1 | 4,573 | 100 | 1,158.9 |
| IL-7Rα | 2,642 | 79 | 469.2 |
| Insulin receptor | 3,904 | 96 | 862.0 |
| PDGFRβ | 3,092 | 88 | 566.5 |

The workbook reports how many designs met the specified confidence and contact criteria with ESMFold2-Full alone and how many met them with both ESMFold2-Full and AF3. The Comparator AF3 throughput worksheet reports direct AF3 assessment of native selections and the common two-predictor screen across all available designs for BindCraft2, BoltzGen and Proteina-Complexa, with the corresponding workflow times. The Native subset ESMFold2 worksheet reports ESMFold2-Full passes among native-selected minibinders and PD-L1 nanobodies, using native pipeline time. A numeric 0 denotes a recorded zero yield; blank cells denote unavailable or inapplicable measurements. The 2 screening routes can yield overlapping sets of sequences. Their counts and the runtimes reported at different thresholds should not be summed.

#### Supplementary Table S2 | AF3 assessment and confirmation

Supplementary Table S2 reports the AF3 confirmation counts, sequence-level fractions and family-balanced fractions shown in Supplementary Fig. S3a,b. For each 120-residue minibinder comparator, the denominator is either its native-selected sequences (assessed directly with AF3 regardless of their ESMFold2-Full results) or the sequences that passed ESMFold2-Full across all available designs. The fractions therefore measure agreement conditional on the upstream screen, rather than the fraction of all generated designs that pass AF3. We report the corresponding yields and workflow rates separately in Supplementary Table S1.

The results of the laptop PD-L1 comparison using 50 shared starting backbones are summarised below. We assessed all the designs that passed ESMFold2-Full with AF3; the confirmation rates are descriptive. The score thresholds also require the specified binding-site contacts.

| Route | Cutoff | ESMFold2-Full sequences | Joint sequences / families | Confirmation | Accounted hours | Joint sequences/h |
| --- | --- | --- | --- | --- | --- | --- |
| Native | 0.5 | 21 | 17 / 17 | 81.0% | 0.7505 | 22.65 |
| Native | 0.65 | 16 | 13 / 13 | 81.2% | 0.7505 | 17.32 |
| Iterative | 0.5 | 101 | 67 / 25 | 66.3% | 1.0805 | 62.01 |
| Iterative | 0.65 | 69 | 47 / 19 | 68.1% | 1.0805 | 43.50 |
| Beam | 0.5 | 3,243 | 2,284 / 49 | 70.4% | 9.4808 | 240.91 |
| Beam | 0.65 | 2,488 | 1,498 / 43 | 60.2% | 9.4808 | 158.00 |

#### Supplementary Table S3 | Predictor survey and matched-refiner controls

Supplementary Table S3 in the workbook reports the SUMO minibinder and CDR surveys, the matched-refiner comparisons, runtimes and statistical analyses. The CDR sequence-designer comparison is summarised below. The counts include all passing outputs, which may contain repeated sequences; they do not represent experimentally validated binders.

| Predictor | Fixed AbMPNN | Iterative AbMPNN | Fixed AntiFold | Iterative AntiFold |
| --- | --- | --- | --- | --- |
| Boltz | 0/125 | 1/125 | 0/125 | 0/125 |
| ESMFold2-Fast | 0/125 | 0/125 | 0/125 | 0/125 |
| ESMFold2-Full | 0/125 | 1/125 | 0/125 | 0/125 |
| IntelliFold Flash | 0/125 | 0/125 | 0/125 | 0/125 |
| IntelliFold Full | 2/125 | 3/125 | 0/125 | 1/125 |
| OpenFold3 | 0/125 | 0/125 | 0/125 | 0/125 |
| Protenix Constraint | 0/125 | 2/125 | 0/125 | 0/125 |
| Protenix Mini | 0/125 | 1/125 | 0/125 | 0/125 |
| Protenix v2 | 0/125 | 8/125 | 0/125 | 0/125 |

#### Supplementary Table S4 | Prediction time, agreement with reference structures and memory requirements

The measurements were made on an Apple M4 Max (40 GPU cores, 64 GB unified memory) and, where available, an NVIDIA GeForce RTX 5090 (32 GB device memory). The prediction times and $C\alpha$ RMSDs are reported as the mean ± sample s.d. across 5 measured seeds (42–46) per successful condition. Times exclude model loading, warmup and alignment search. Memory is the maximum of the 5 per-request peaks. The Mac measurements report the Darwin accounted footprint of the process tree, including compressed memory and GPU charges; the RTX 5090 measurements report device memory only. These measures are not directly equivalent, and the 0.5 s sampling interval may miss brief peaks.

The RMSDs report agreement with the experimental reference structures using the alignments specified in the Online Methods. All completed predictions are included, including the Protenix Mini dimer flagged for geometry problems. This is not a held-out benchmark of prediction accuracy.

The standard and low-memory ESMFold2Fast-600M settings used transition chunk sizes of 0 and 32 and caches of 4,096 and 512 MiB, respectively. Both settings were changed together. The prediction budgets and other inference settings are described in the Online Methods. For the RTX 5090 monomer measurements, only the summary statistics were available; the individual requests were not reconstructed.

**OOM** denotes 5 out-of-memory attempts without a completed prediction; no RMSD or successful-run memory measurement is available. **—** denotes an unsupported or unmeasured condition. We obtained predictions for 44 Mac conditions (220 predictions) and 26 RTX 5090 conditions (130 predictions); 2 RTX 5090 conditions failed with OOM. The 600M model was not benchmarked on the RTX 5090.

##### SUMO (96 residues)

| Model / setting | Mac time (s) | Mac RMSD (Å) | Mac memory (GiB) | 5090 time (s) | 5090 RMSD (Å) | 5090 memory (GiB) |
|---|---|---|---|---|---|---|
| Boltz-2 | 2.500 ± 0.145 | 2.260 ± 0.088 | 4.773 | 1.170 ± 0.116 | 2.168 ± 0.207 | 3.451 |
| IntelliFold Flash | 3.704 ± 0.011 | 2.298 ± 0.028 | 4.310 | 7.828 ± 0.161 | 2.297 ± 0.017 | 1.711 |
| IntelliFold Full | 29.028 ± 0.132 | 2.316 ± 0.060 | 7.208 | 14.073 ± 0.182 | 2.308 ± 0.022 | 4.873 |
| OpenFold3 | 3.329 ± 0.013 | 2.389 ± 0.324 | 7.854 | — | — | — |
| Protenix Mini | 0.715 ± 0.060 | 2.319 ± 0.057 | 4.783 | — | — | — |
| Protenix Constraint | 4.149 ± 0.162 | 2.232 ± 0.075 | 6.135 | 1.714 ± 0.048 | 2.228 ± 0.085 | 2.784 |
| Protenix v2 | 8.733 ± 0.058 | 2.119 ± 0.032 | 6.586 | 2.030 ± 0.043 | 2.113 ± 0.035 | 3.149 |
| ESMFold2-Fast | 0.855 ± 0.007 | 2.385 ± 0.252 | 18.960 | 0.534 ± 0.033 | 2.321 ± 0.143 | 25.987 |
| ESMFold2-Full | 1.182 ± 0.007 | 2.395 ± 0.241 | 19.715 | 0.662 ± 0.047 | 2.367 ± 0.140 | 26.167 |
| ESMFold2Fast-600M — standard | 0.726 ± 0.007 | 2.244 ± 0.104 | 6.643 | — | — | — |
| ESMFold2Fast-600M — low memory | 0.774 ± 0.002 | 2.244 ± 0.104 | 5.689 | — | — | — |

##### T4 lysozyme (164 residues)

| Model / setting | Mac time (s) | Mac RMSD (Å) | Mac memory (GiB) | 5090 time (s) | 5090 RMSD (Å) | 5090 memory (GiB) |
|---|---|---|---|---|---|---|
| Boltz-2 | 7.318 ± 0.097 | 0.413 ± 0.036 | 4.787 | 1.715 ± 0.137 | 0.403 ± 0.011 | 3.821 |
| IntelliFold Flash | 7.134 ± 0.650 | 1.085 ± 0.127 | 4.417 | 10.665 ± 0.159 | 1.072 ± 0.101 | 2.056 |
| IntelliFold Full | 92.972 ± 2.808 | 2.146 ± 0.315 | 8.315 | 22.841 ± 0.147 | 2.235 ± 0.213 | 5.737 |
| OpenFold3 | 7.072 ± 0.165 | 0.569 ± 0.070 | 8.032 | — | — | — |
| Protenix Mini | 1.226 ± 0.031 | 1.681 ± 0.469 | 4.770 | — | — | — |
| Protenix Constraint | 10.875 ± 0.050 | 2.342 ± 0.575 | 6.072 | 2.398 ± 0.038 | 2.388 ± 0.245 | 3.126 |
| Protenix v2 | 26.827 ± 1.672 | 1.614 ± 0.844 | 7.242 | 4.753 ± 0.042 | 1.751 ± 0.639 | 3.726 |
| ESMFold2-Fast | 1.616 ± 0.005 | 0.390 ± 0.054 | 19.219 | 0.598 ± 0.002 | 0.378 ± 0.047 | 26.019 |

| Model / setting | Mac time (s) | Mac RMSD (Å) | Mac memory (GiB) | 5090 time (s) | 5090 RMSD (Å) | 5090 memory (GiB) |
|---|---|---|---|---|---|---|
| ESMFold2-Full | 2.644 ± 0.050 | 1.364 ± 0.425 | 19.671 | 0.721 ± 0.002 | 1.190 ± 0.304 | 26.198 |
| ESMFold2Fast-600M — standard | 1.473 ± 0.008 | 0.420 ± 0.041 | 7.095 | — | — | — |
| ESMFold2Fast-600M — low memory | 1.463 ± 0.006 | 0.420 ± 0.041 | 5.723 | — | — | — |

#### MBP (370 residues)

| Model / setting | Mac time (s) | Mac RMSD (Å) | Mac memory (GiB) | 5090 time (s) | 5090 RMSD (Å) | 5090 memory (GiB) |
|---|---|---|---|---|---|---|
| Boltz-2 | 55.026 ± 1.207 | 0.570 ± 0.174 | 9.688 | 7.848 ± 0.243 | 0.616 ± 0.086 | 6.554 |
| IntelliFold Flash | 45.151 ± 0.172 | 1.289 ± 0.452 | 7.521 | 19.527 ± 0.355 | 1.896 ± 0.267 | 3.446 |
| IntelliFold Full | 509.042 ± 4.126 | 0.782 ± 0.230 | 16.010 | 89.940 ± 0.166 | 1.083 ± 0.234 | 10.534 |
| OpenFold3 | 43.614 ± 0.459 | 0.661 ± 0.100 | 16.243 | — | — | — |
| Protenix Mini | 12.132 ± 0.128 | 1.486 ± 0.464 | 9.014 | — | — | — |
| Protenix Constraint | 86.510 ± 3.346 | 0.746 ± 0.398 | 10.067 | 13.597 ± 0.122 | 1.517 ± 1.290 | 6.706 |
| Protenix v2 | 207.382 ± 0.442 | 0.566 ± 0.130 | 13.749 | 29.361 ± 0.210 | 0.576 ± 0.102 | 9.188 |
| ESMFold2-Fast | 6.589 ± 0.250 | 0.599 ± 0.103 | 20.323 | 1.463 ± 0.030 | 0.513 ± 0.049 | 27.331 |
| ESMFold2-Full | 11.349 ± 0.065 | 2.335 ± 1.210 | 22.294 | 2.043 ± 0.027 | 3.397 ± 0.699 | 27.511 |
| ESMFold2Fast-600M — standard | 5.981 ± 0.060 | 0.581 ± 0.154 | 9.619 | — | — | — |
| ESMFold2Fast-600M — low memory | 6.301 ± 0.142 | 0.581 ± 0.154 | 6.620 | — | — | — |

#### Citrate synthase (916 residues)

| Model / setting | Mac time (s) | Mac RMSD (Å) | Mac memory (GiB) | 5090 time (s) | 5090 RMSD (Å) | 5090 memory (GiB) |
|---|---|---|---|---|---|---|
| Boltz-2 | 530.699 ± 7.093 | 1.800 ± 0.150 | 26.393 | 72.607 ± 1.213 | 1.709 ± 0.080 | 15.429 |
| IntelliFold Flash | 500.495 ± 1.915 | 1.653 ± 0.235 | 24.290 | 69.809 ± 0.278 | 1.725 ± 0.177 | 11.994 |
| IntelliFold Full | 4924.834 ± 86.787 | 2.617 ± 0.479 | 61.009 | OOM | — | OOM |
| OpenFold3 | 442.452 ± 9.233 | 2.774 ± 1.601 | 78.513 | — | — | — |
| Protenix Mini | 110.005 ± 2.244 | 5.531 ± 2.150 | 43.525 | — | — | — |
| Protenix Constraint | 769.866 ± 6.260 | 2.292 ± 0.782 | 47.944 | OOM | — | OOM |
| Protenix v2 | 1965.572 ± 155.533 | 1.114 ± 0.116 | 47.666 | 278.355 ± 0.799 | 0.980 ± 0.172 | 19.816 |
| ESMFold2-Fast | 42.751 ± 1.207 | 2.080 ± 0.670 | 30.822 | 6.901 ± 0.057 | 2.018 ± 0.765 | 28.821 |
| ESMFold2-Full | 81.716 ± 1.437 | 1.662 ± 0.518 | 42.775 | 10.880 ± 0.042 | 1.752 ± 0.298 | 31.122 |
| ESMFold2Fast-600M — standard | 39.124 ± 0.146 | 2.499 ± 0.120 | 19.450 | — | — | — |
| ESMFold2Fast-600M — low memory | 43.540 ± 1.616 | 2.499 ± 0.120 | 14.252 | — | — | — |

### Supplementary Table S5 | Designs ordered for experimental characterisation

The table reports the numbers of protein designs ordered for prospective experimental characterisation in the 2 synthesis orders, excluding designs from other projects. No experimental results from this cohort are included in the present version.

| Target | Minibinders | Nanobodies | Ligand-binding proteins | Total designs |
| --- | --- | --- | --- | --- |
| PD-L1 | 1,967 | 2,376 | 0 | 4,343 |
| TNFα | 310 | 448 | 0 | 758 |
| α-Bungarotoxin | 2,465 | 101 | 0 | 2,566 |
| HA | 615 | 0 | 0 | 615 |
| Myc | 1,194 | 0 | 0 | 1,194 |
| Mal d 1 | 890 | 0 | 0 | 890 |
| Biotin | 0 | 0 | 3,319 | 3,319 |
| Fluorescein | 0 | 0 | 661 | 661 |
| **Total** | 7,441 | 2,925 | 3,980 | 14,346 |

### Supplementary figures

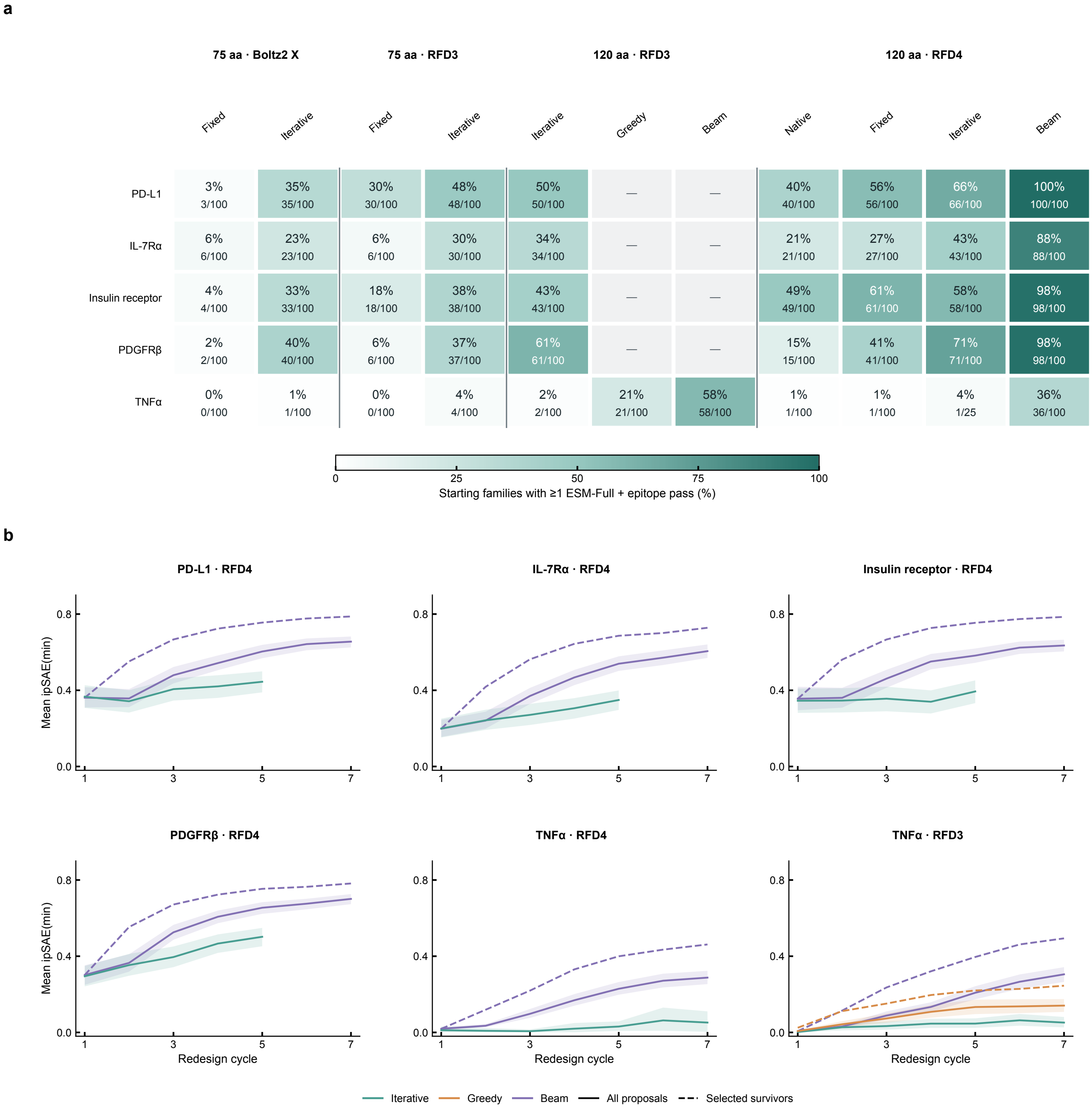

**a**

| | 75 aa · Boltz2 X | | 75 aa · RFD3 | | 120 aa · RFD3 | | | 120 aa · RFD4 | | | |
| --- | --- | --- | --- | --- | --- | --- | --- | --- | --- | --- | --- |
| | Fixed | Iterative | Fixed | Iterative | Iterative | Greedy | Beam | Native | Fixed | Iterative | Beam |
| PD-L1 | 3%<br>3/100 | 35%<br>35/100 | 30%<br>30/100 | 48%<br>48/100 | 50%<br>50/100 | — | — | 40%<br>40/100 | 56%<br>56/100 | 66%<br>66/100 | 100%<br>100/100 |
| IL-7Rα | 6%<br>6/100 | 23%<br>23/100 | 6%<br>6/100 | 30%<br>30/100 | 34%<br>34/100 | — | — | 21%<br>21/100 | 27%<br>27/100 | 43%<br>43/100 | 88%<br>88/100 |
| Insulin receptor | 4%<br>4/100 | 33%<br>33/100 | 18%<br>18/100 | 38%<br>38/100 | 43%<br>43/100 | — | — | 49%<br>49/100 | 61%<br>61/100 | 58%<br>58/100 | 98%<br>98/100 |
| PDGFRβ | 2%<br>2/100 | 40%<br>40/100 | 6%<br>6/100 | 37%<br>37/100 | 61%<br>61/100 | — | — | 15%<br>15/100 | 41%<br>41/100 | 71%<br>71/100 | 98%<br>98/100 |
| TNFα | 0%<br>0/100 | 1%<br>1/100 | 0%<br>0/100 | 4%<br>4/100 | 2%<br>2/100 | 21%<br>21/100 | 58%<br>58/100 | 1%<br>1/100 | 1%<br>1/100 | 4%<br>1/25 | 36%<br>36/100 |



**Supplementary Figure S1 | Population improvement and starting-family recovery**

**a,** Fraction of the original starting families that yielded at least 1 passing design, grouped by generator, binder length and search strategy. Each method used its full sampling budget. **b,** Mean ESMFold2-Full ipSAE(min) across the cycles, weighting each starting family equally. Solid lines show all scored candidates, including discarded candidates and those that did not contact the intended epitope; dashed lines show those selected for further redesign. The 95% confidence intervals are based on 2,000 bootstrap resamples of the starting families. Cycle 1 is the first round of sequence redesign and prediction. The fraction of productive families measures recovery of the starting backbones, not structural diversity or throughput.

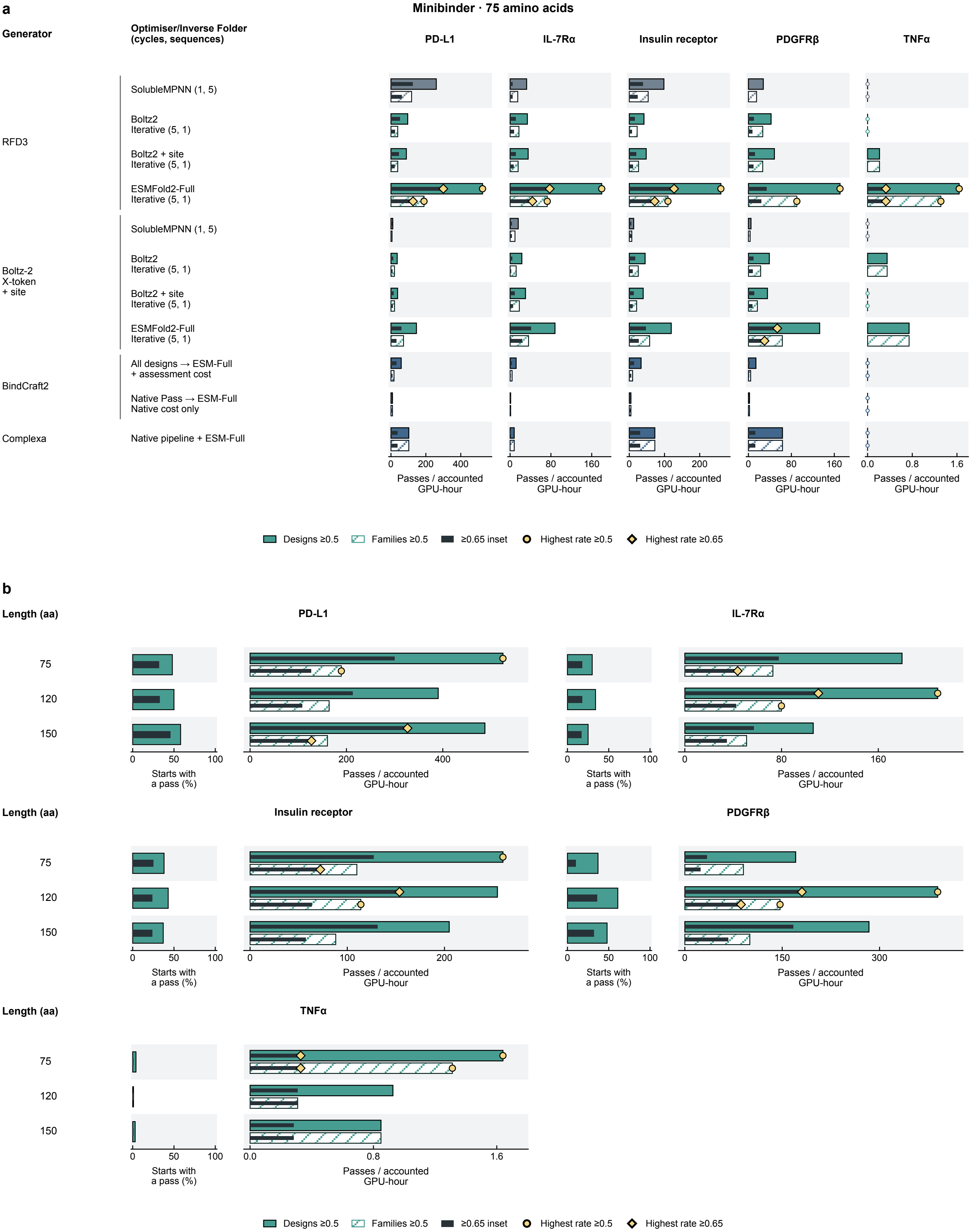


**Supplementary Figure S2 | Generator portability and binder length**

**a,** Comparison of generators and structure predictors for 75-residue minibinders. **b,** Comparison of RFD3–ESMFold2-Full at binder lengths of 75, 120 and 150 residues after 5 cycles. The filled and hatched bars show the numbers of distinct passing sequences and productive starting families per GPU-hour, respectively. Designs had to have ESMFold2-Full ipSAE(min) ≥0.5 and contact the intended epitope; the dark insets use ≥0.65. Dashes denote untested conditions. The numerical results are in Supplementary Table S1.

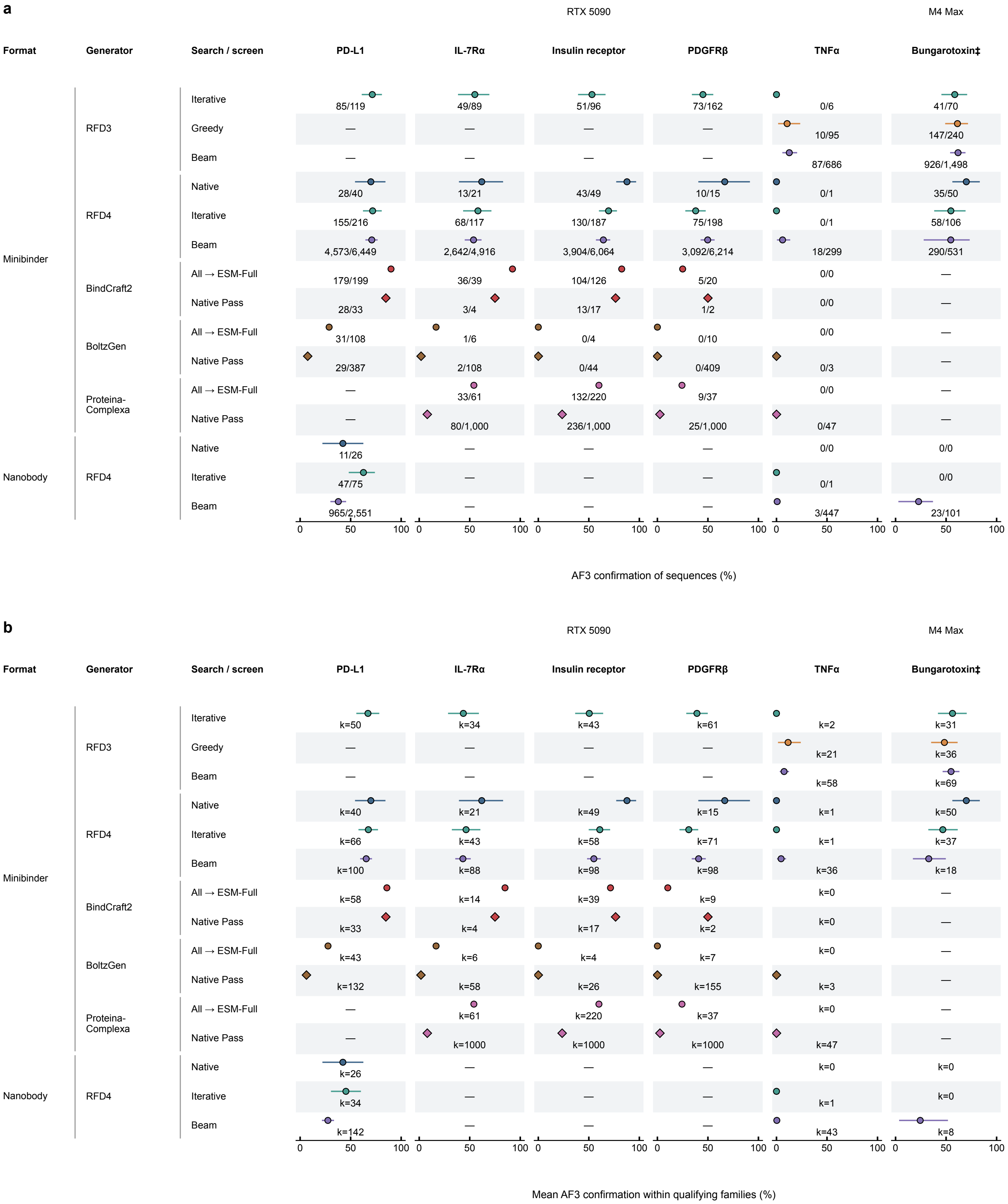


**Supplementary Figure S3 | Orthogonal AF3 confirmation**

**a,b,** Fraction of qualifying sequences confirmed by AF3 (a) and mean confirmation within qualifying starting families, giving each family equal weight (b). For BindCraft2, BoltzGen and Proteina-Complexa, diamonds show direct AF3 assessment of native selections (Accepted designs, native-filter passes and selected replicas, respectively). Circles show AF3 confirmation among designs passing ESMFold2-Full (for comparators, screened across all available designs). Native selections need not pass ESMFold2-Full. Where applied, each predictor used ipSAE(min) ≥0.5 and the specified contacts, with at least 3 of 5 AF3 poses meeting both criteria. Counts give confirmed/qualifying sequences (a) or qualifying families (b). A zero denominator gives an undefined fraction. Dashes mark unavailable conditions. Where shown, 95% intervals use 10,000 linked-family bootstrap draws. ‡ denotes the toxin partner-patch contact rule.

### Supplementary Figure S4 · 1 of 3

**a**

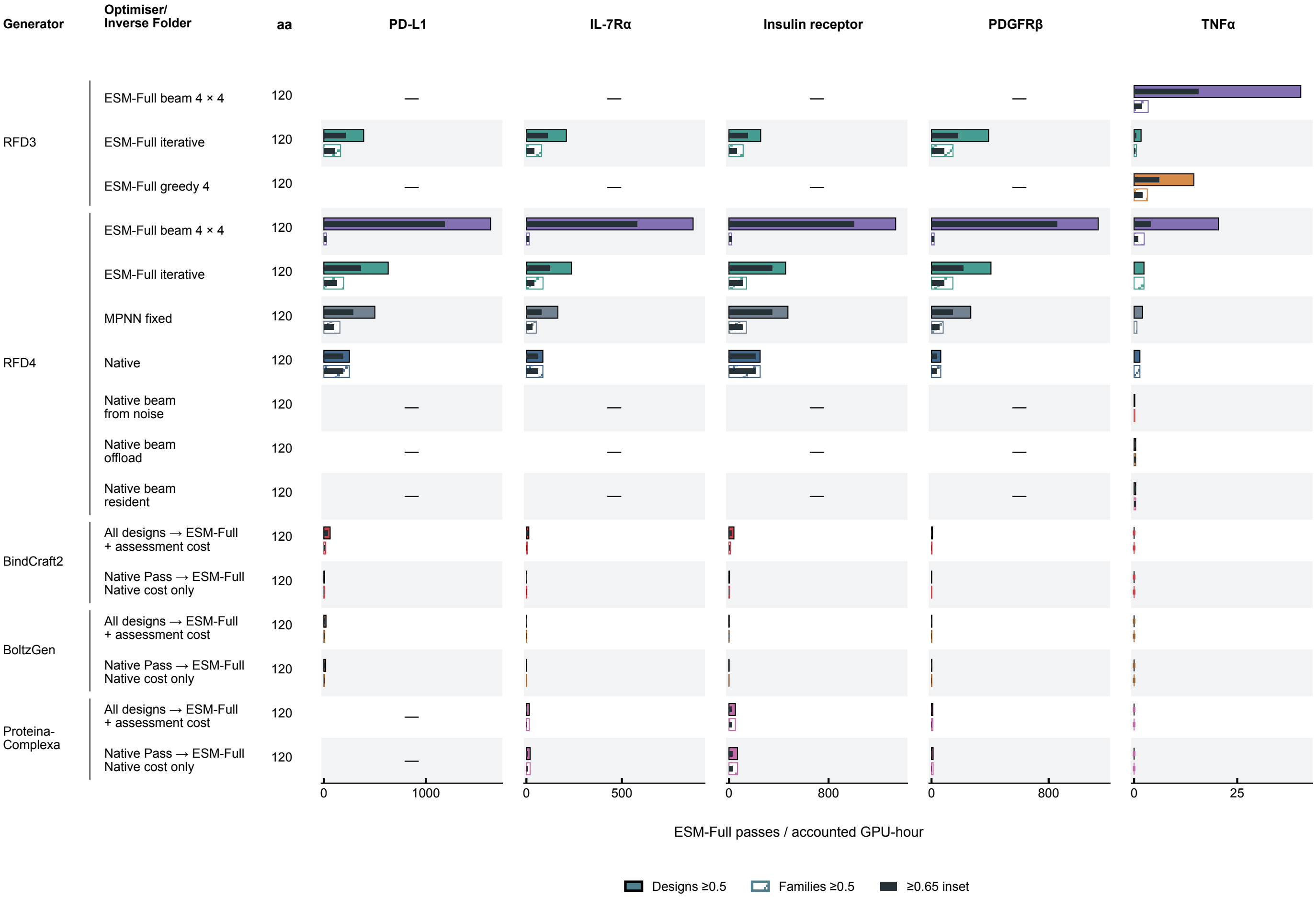

### Supplementary Figure S4 · 2 of 3

**b**

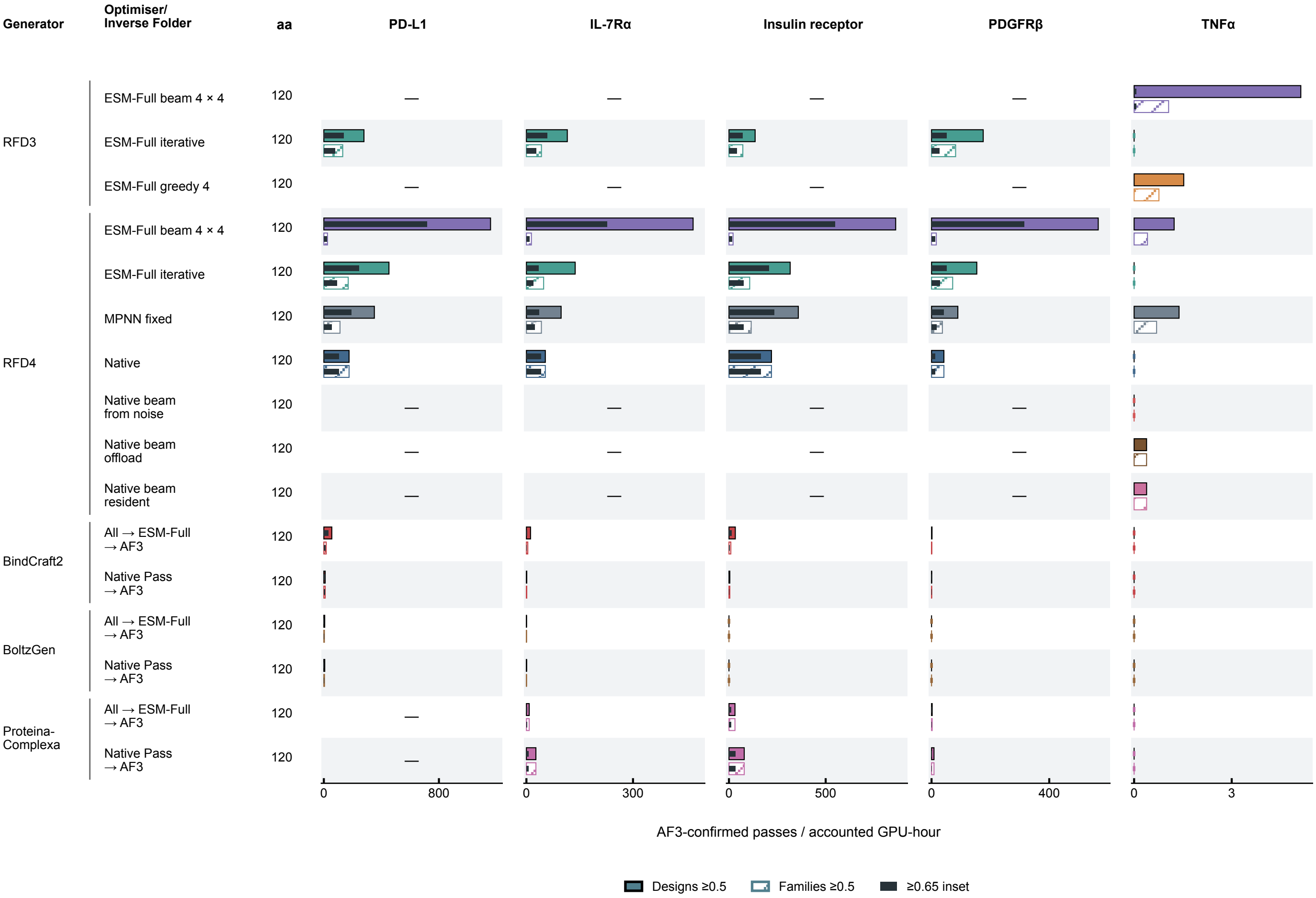


**c**

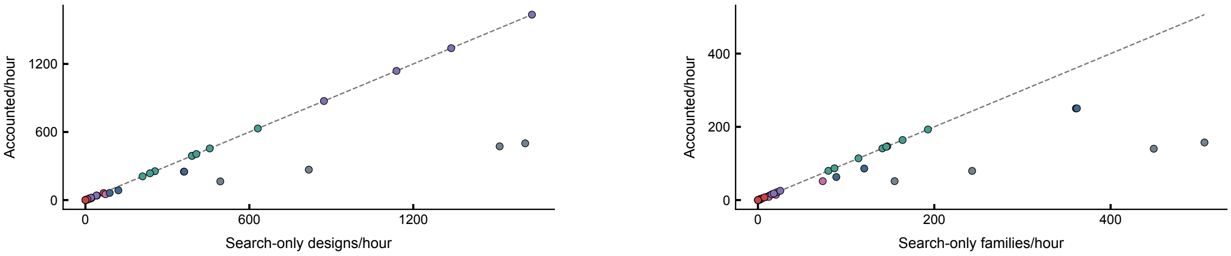

### Supplementary Figure S4 · 3 of 3

**d**

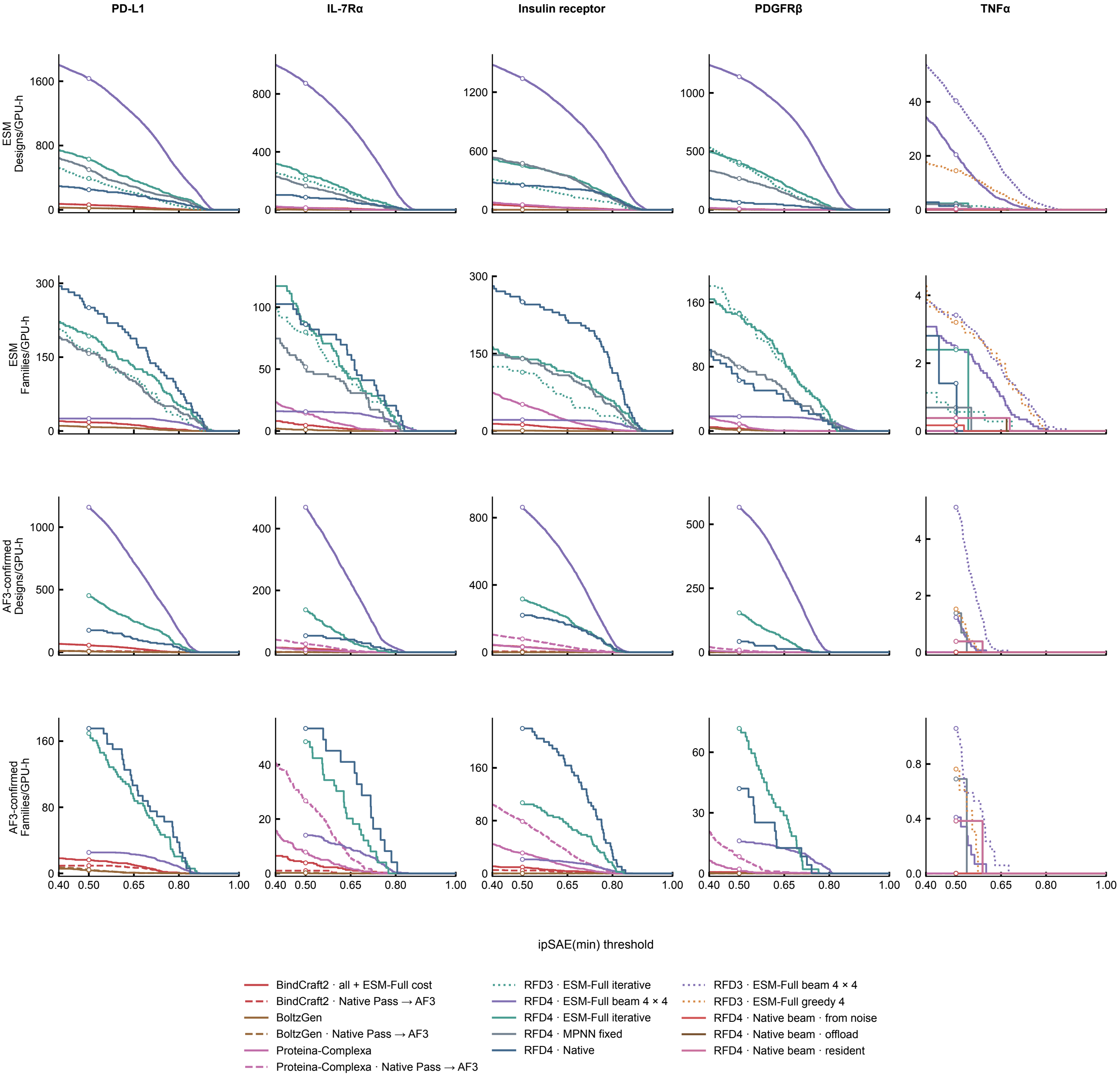


**Supplementary Figure S4 | Complete productivity and accounting comparisons**

**a,** ESMFold2-Full throughput for 120-residue minibinders. Each comparator was assessed across all available designs (including common ESMFold2-Full assessment time) and within its native selections (native pipeline time only). **b,** AF3-confirmed throughput for 2 routes per comparator. Native selections went directly to AF3 without requiring an ESMFold2-Full pass and were charged the full native pipeline time. The all-design route required both predictors to pass and included common ESMFold2-Full assessment time. **c,** Effect of including common assessment time for the same ESMFold2-Full passes. **d,** Target-specific throughput as the ipSAE(min) threshold increases. Native-direct curves vary the AF3 cutoff alone. Joint curves apply the same cutoff to both predictors. Filled and hatched bars show distinct designs and productive families, respectively, at ≥0.5 (outer bars) and ≥0.65 (insets). Each predictor must recover the specified epitope, with at least 3 of 5 AF3 poses meeting both criteria. Separate AF3 runtime is excluded throughout.

### Supplementary Figure S5 · 1 of 2

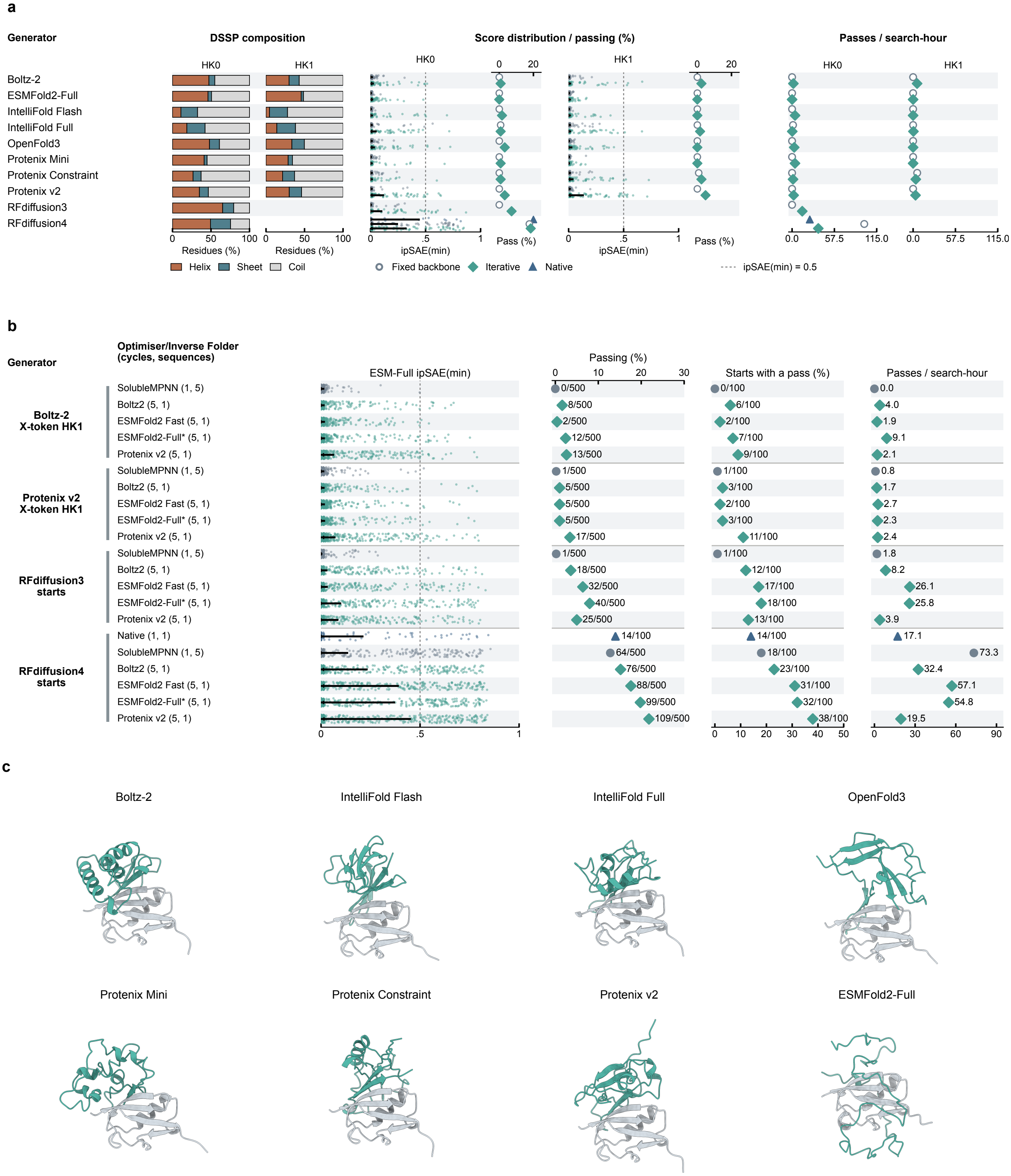

### Supplementary Figure S5 · 2 of 2

**d**

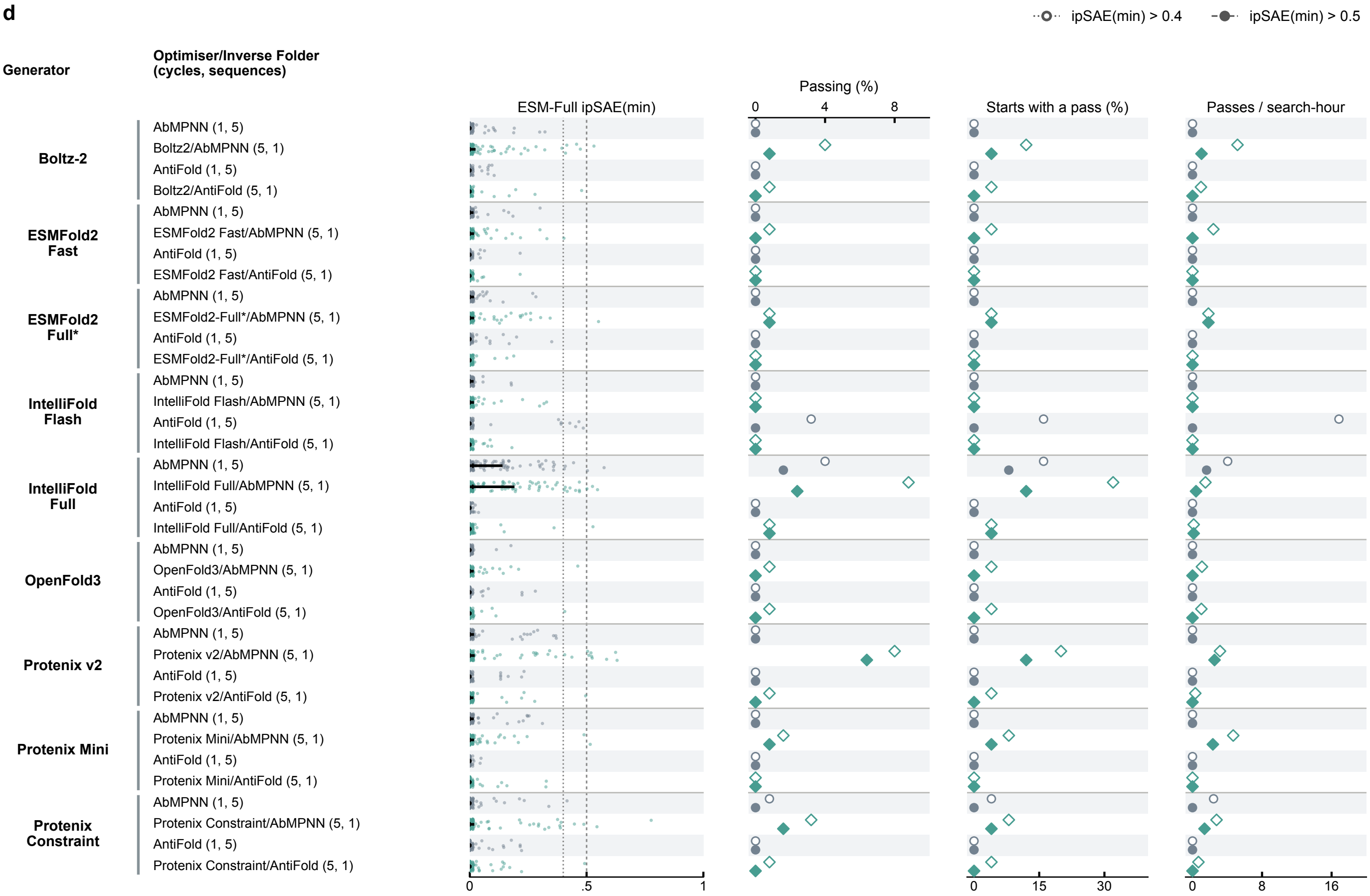


**Supplementary Figure S5 | Structure predictors as generators and refiners**

**a,** Secondary-structure composition and throughput of SUMO minibinders after sequence redesign and ESMFold2-Full assessment. HK0 and HK1 denote initialisation without and with helix suppression, respectively, using independently generated starting structures. Each X-token fixed-backbone or iterative method yielded 125 outputs from 25 starts. The RFD4 row uses the 25-start survey: 25 native sequences and 125 outputs each from fixed-backbone sampling and Boltz-2 iteration. Helix suppression applies only to X-token initialisation. **b,** Larger comparison of generators and refiners for SUMO, including native RFD4 sequences: 100 starts per method and 5 outputs per start (a single output for native assessment). **c,** The first 100-residue HK0 backbone from each profile, selected by run order before sequence redesign. All views use the same target orientation and scale (binder, teal; SUMO core, grey). **d,** Comparison of 9 CDR initialisation profiles with fixed-backbone sampling or iterative refinement using AbMPNN or AntiFold. Within each profile, the methods shared 25 starts and produced 5 outputs per start. Filled symbols use ESMFold2-Full ipSAE(min) >0.5; open symbols in d use >0.4. Search time includes initialisation and refinement but excludes separate common assessment; some runs took place while the Mac was also used for other tasks. Asterisks denote refinement and assessment with ESMFold2-Full. Passing outputs may include repeated sequences. See Supplementary Note 1 and Table S3.

### Supplementary Figure S6 · 1 of 2

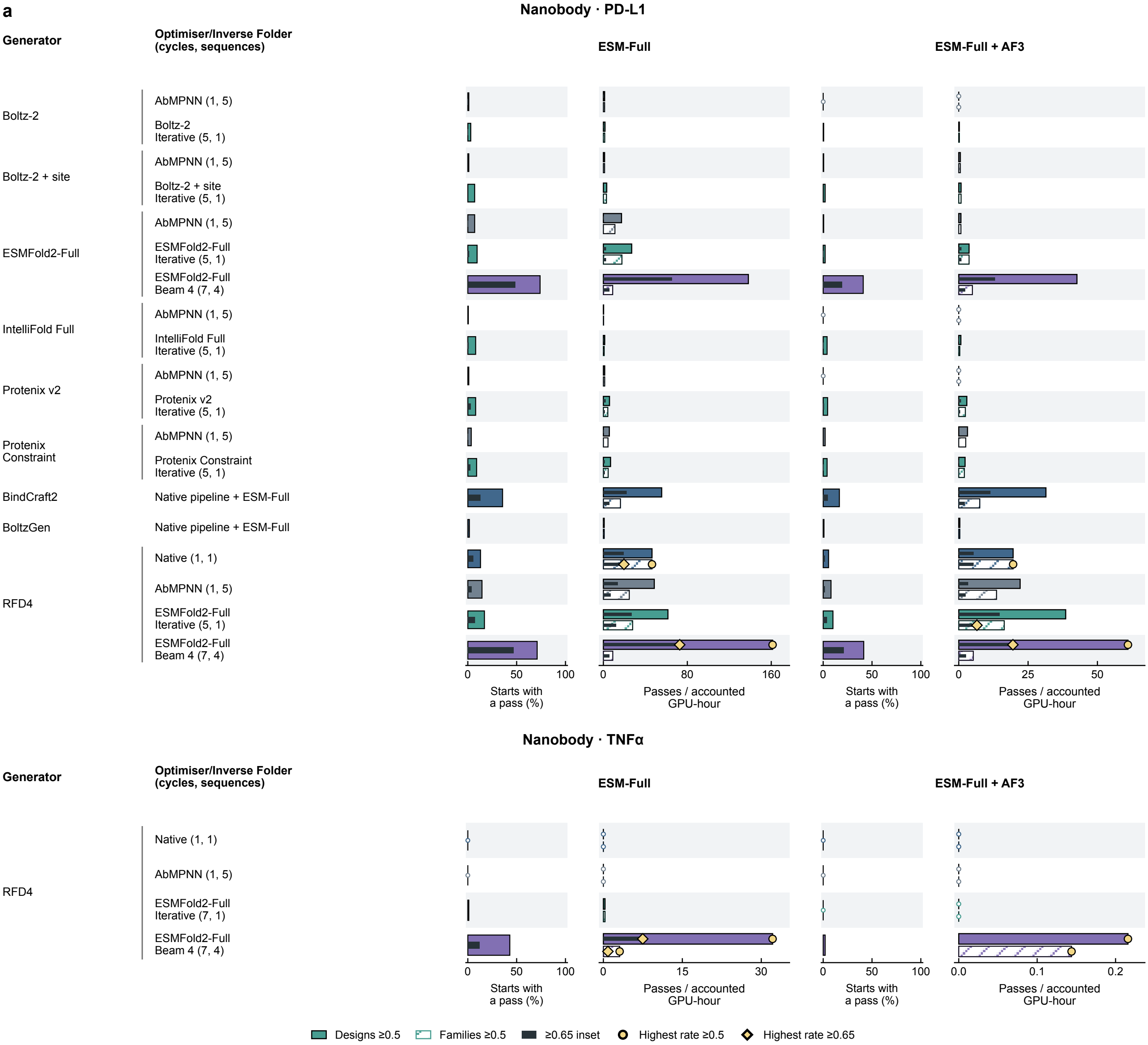

### Supplementary Figure S6 · 2 of 2

**b**

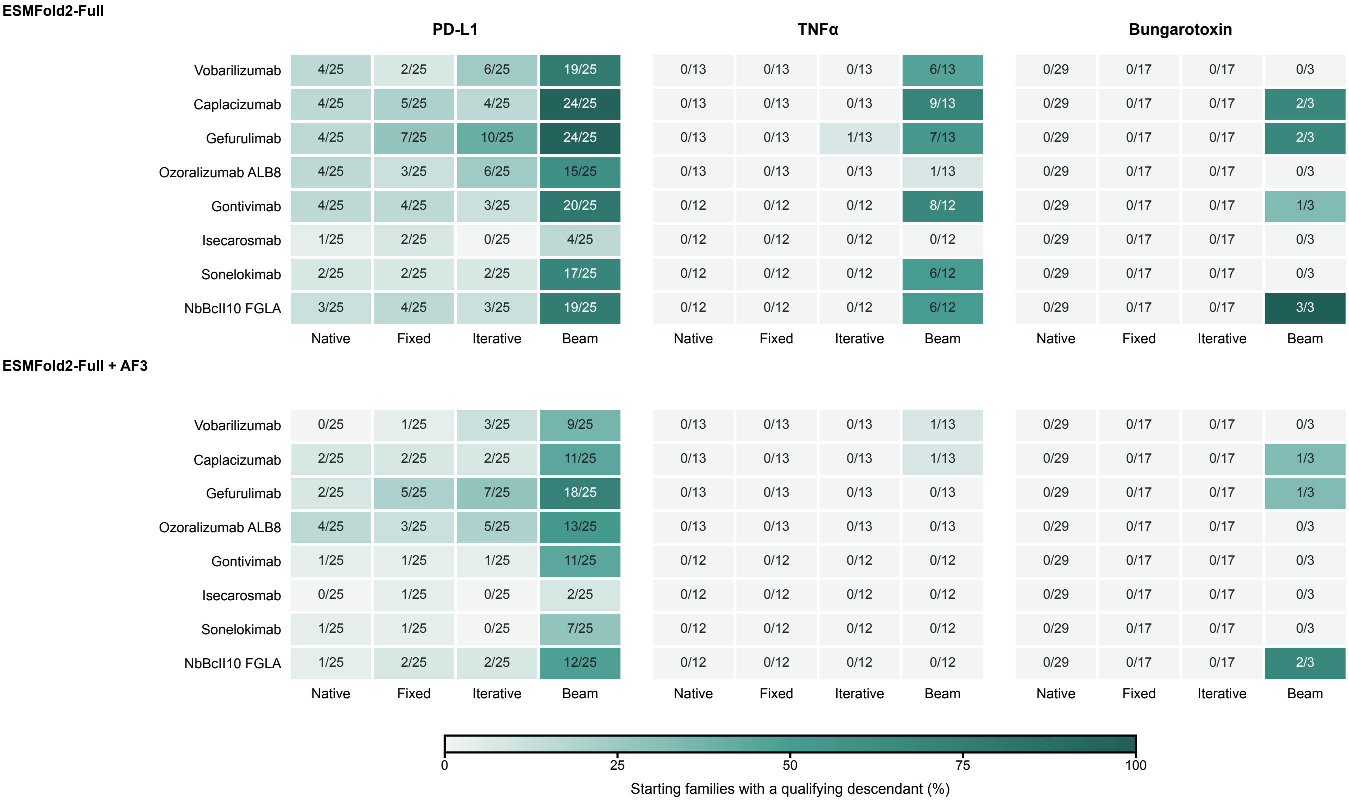

**ESMFold2-Full**

| | PD-L1 | | | | TNFα | | | | Bungarotoxin | | | |
|---|---|---|---|---|---|---|---|---|---|---|---|---|
| | Native | Fixed | Iterative | Beam | Native | Fixed | Iterative | Beam | Native | Fixed | Iterative | Beam |
| Vobarilizumab | 4/25 | 2/25 | 6/25 | 19/25 | 0/13 | 0/13 | 0/13 | 6/13 | 0/29 | 0/17 | 0/17 | 0/3 |
| Caplacizumab | 4/25 | 5/25 | 4/25 | 24/25 | 0/13 | 0/13 | 0/13 | 9/13 | 0/29 | 0/17 | 0/17 | 2/3 |
| Gefurulimab | 4/25 | 7/25 | 10/25 | 24/25 | 0/13 | 0/13 | 1/13 | 7/13 | 0/29 | 0/17 | 0/17 | 2/3 |
| Ozoralizumab ALB8 | 4/25 | 3/25 | 6/25 | 15/25 | 0/13 | 0/13 | 0/13 | 1/13 | 0/29 | 0/17 | 0/17 | 0/3 |
| Gontivimab | 4/25 | 4/25 | 3/25 | 20/25 | 0/12 | 0/12 | 0/12 | 8/12 | 0/29 | 0/17 | 0/17 | 1/3 |
| Isecarosmab | 1/25 | 2/25 | 0/25 | 4/25 | 0/12 | 0/12 | 0/12 | 0/12 | 0/29 | 0/17 | 0/17 | 0/3 |
| Sonelokimab | 2/25 | 2/25 | 2/25 | 17/25 | 0/12 | 0/12 | 0/12 | 6/12 | 0/29 | 0/17 | 0/17 | 0/3 |
| NbBcII10 FGLA | 3/25 | 4/25 | 3/25 | 19/25 | 0/12 | 0/12 | 0/12 | 6/12 | 0/29 | 0/17 | 0/17 | 3/3 |

**ESMFold2-Full + AF3**

| | | | | | | | | | | | | |
|---|---|---|---|---|---|---|---|---|---|---|---|---|
| Vobarilizumab | 0/25 | 1/25 | 3/25 | 9/25 | 0/13 | 0/13 | 0/13 | 1/13 | 0/29 | 0/17 | 0/17 | 0/3 |
| Caplacizumab | 2/25 | 2/25 | 2/25 | 11/25 | 0/13 | 0/13 | 0/13 | 1/13 | 0/29 | 0/17 | 0/17 | 1/3 |
| Gefurulimab | 2/25 | 5/25 | 7/25 | 18/25 | 0/13 | 0/13 | 0/13 | 0/13 | 0/29 | 0/17 | 0/17 | 1/3 |
| Ozoralizumab ALB8 | 4/25 | 3/25 | 5/25 | 13/25 | 0/13 | 0/13 | 0/13 | 0/13 | 0/29 | 0/17 | 0/17 | 0/3 |
| Gontivimab | 1/25 | 1/25 | 1/25 | 11/25 | 0/12 | 0/12 | 0/12 | 0/12 | 0/29 | 0/17 | 0/17 | 0/3 |
| Isecarosmab | 0/25 | 1/25 | 0/25 | 2/25 | 0/12 | 0/12 | 0/12 | 0/12 | 0/29 | 0/17 | 0/17 | 0/3 |
| Sonelokimab | 1/25 | 1/25 | 0/25 | 7/25 | 0/12 | 0/12 | 0/12 | 0/12 | 0/29 | 0/17 | 0/17 | 0/3 |
| NbBcII10 FGLA | 1/25 | 2/25 | 2/25 | 12/25 | 0/12 | 0/12 | 0/12 | 0/12 | 0/29 | 0/17 | 0/17 | 2/3 |
| | Native | Fixed | Iterative | Beam | Native | Fixed | Iterative | Beam | Native | Fixed | Iterative | Beam |



#### Supplementary Figure S6 | Nanobody design and starting-backbone recovery

**a,** Comparison of nanobody design methods against PD-L1 and TNFα. Filled and hatched bars show distinct passing sequences and productive families per workflow hour, with the stricter threshold shown in the insets. Designs had to have ESMFold2-Full ipSAE(min) ≥0.5 or ≥0.65 and contact the intended epitope; the joint comparison applies the same criteria to AF3. BindCraft2 and BoltzGen are assessed across all available designs here, including common ESMFold2-Full assessment time; their native-selected ESMFold2-Full yields are shown separately in Fig. 2e. All scored beam candidates were eligible. Sampling protocols, budgets and axes differ between targets. **b,** Fraction of original RFD4 starting structures that yielded at least 1 passing design for each nanobody framework and target at ipSAE(min) ≥0.5, assessed with ESMFold2-Full alone (top) or both ESMFold2-Full and AF3 (bottom). The cells report the number of productive families out of the original starting families; the colour represents the percentage. Counts include designs not selected for further redesign. The fractions reflect the unequal sampling budgets and do not measure throughput or structural diversity. The SUMO CDR survey is shown in S5d.

### Supplementary Figure S7 · 1 of 2

**a**

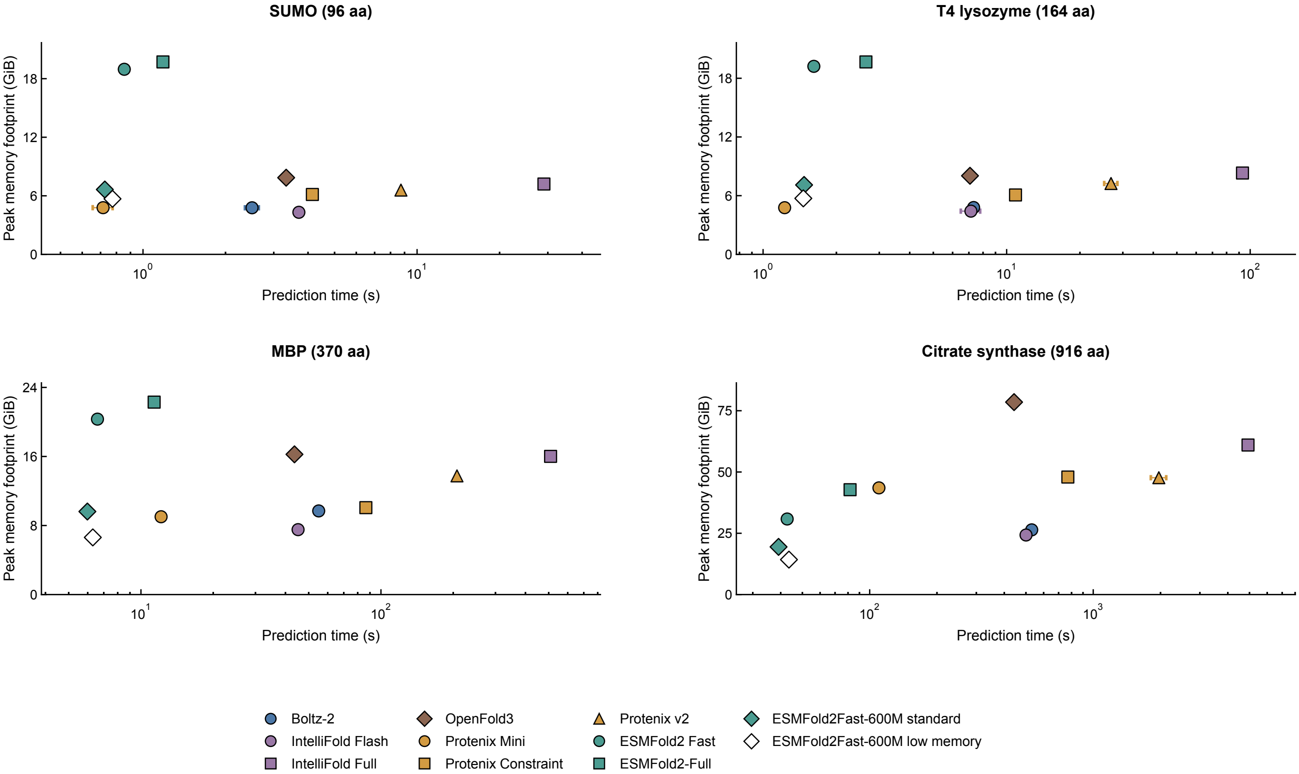

### Supplementary Figure S7 · 2 of 2

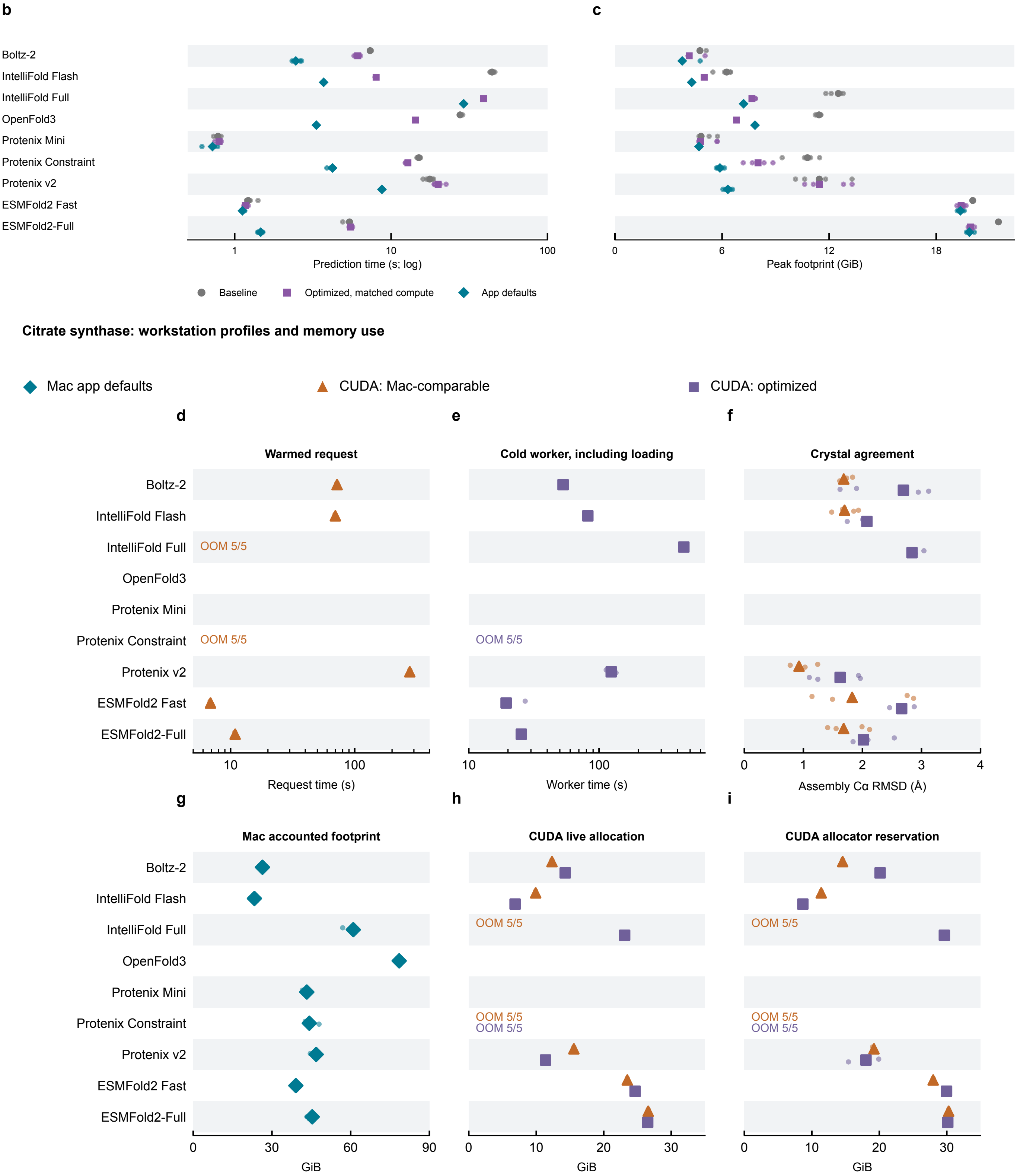



**Supplementary Figure S7 | Local prediction and memory capacity**

**a,** Prediction times and peak process footprints for the 11 Mac prediction profiles across the 4 benchmark proteins. Times are the mean ± sample s.d.; memory is the largest peak across 5 seeds. The 4 ESMFold2 profiles use the BF16-trunk measurements; the other 7 profiles use their original measurements. These are not paired comparisons of numerical precision. **b,c,** Comparison of implementations and inference profiles using SUMO. **d–i,** Prediction time, agreement with reference structures and memory requirements for the citrate synthase dimer, using comparable-budget and separately optimised CUDA settings. See Supplementary Table S4 and the Online Methods for the timing and memory definitions. The measurements do not establish the memory requirements on other Mac configurations.

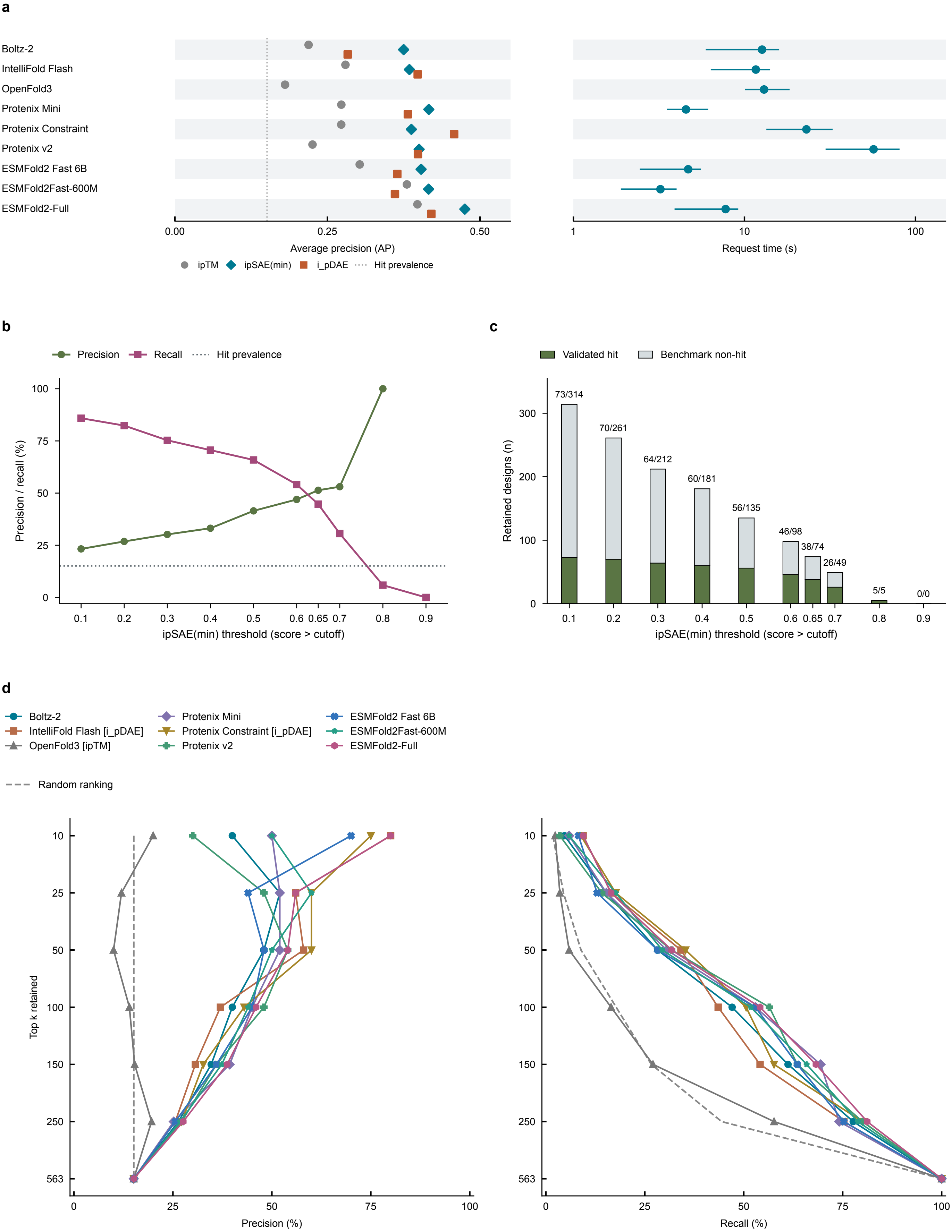


**Supplementary Figure S8 | Retrospective experimental calibration**

**a,** Ranking of 563 previously tested designs, including 85 confirmed binders, using different structure predictors and interface scores. Designs not labelled as hits were not necessarily confirmed nonbinders. **b,c,** Precision, recall and numbers of designs retained at different strict ESMFold2-Full confidence thresholds. **d,** Precision and recall at different shortlist sizes. The calibration is specific to this retrospective dataset and does not validate the newly generated designs experimentally.

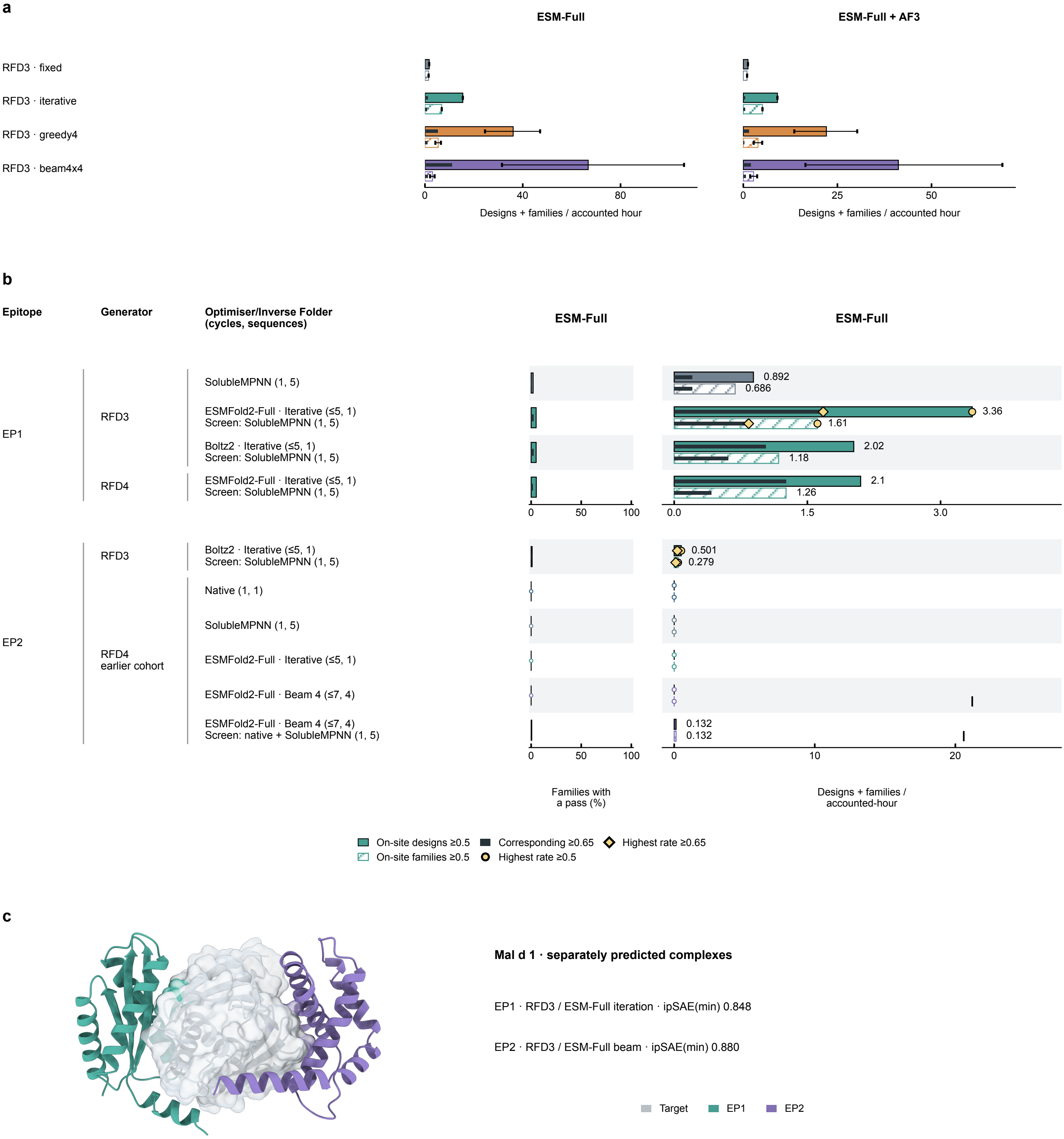


**Supplementary Figure S9 | Local application controls**

**a,** Comparison of fixed-backbone, iterative, greedy and beam search for α-bungarotoxin using RFD3 and the common partner-binding patch contact criterion. The ranges show the variability of retrospective 4-hour allocations. **b,** Additional Mal d 1 comparisons, including an earlier direct beam search that yielded no passing designs and a search following an initial screen, which yielded 2 passing designs under different conditioning settings. **c,** Predicted complexes of Mal d 1 with binders against EP1 (RFD3 iteration) and EP2 (RFD3 beam search), aligned on the target. The overlay does not establish simultaneous binding. Filled and hatched bars show distinct passing sequences and productive families, with the stricter threshold in the insets. See Supplementary Fig. S3 for toxin confirmation and Fig. 3b for the Mac PD-L1 benchmark.

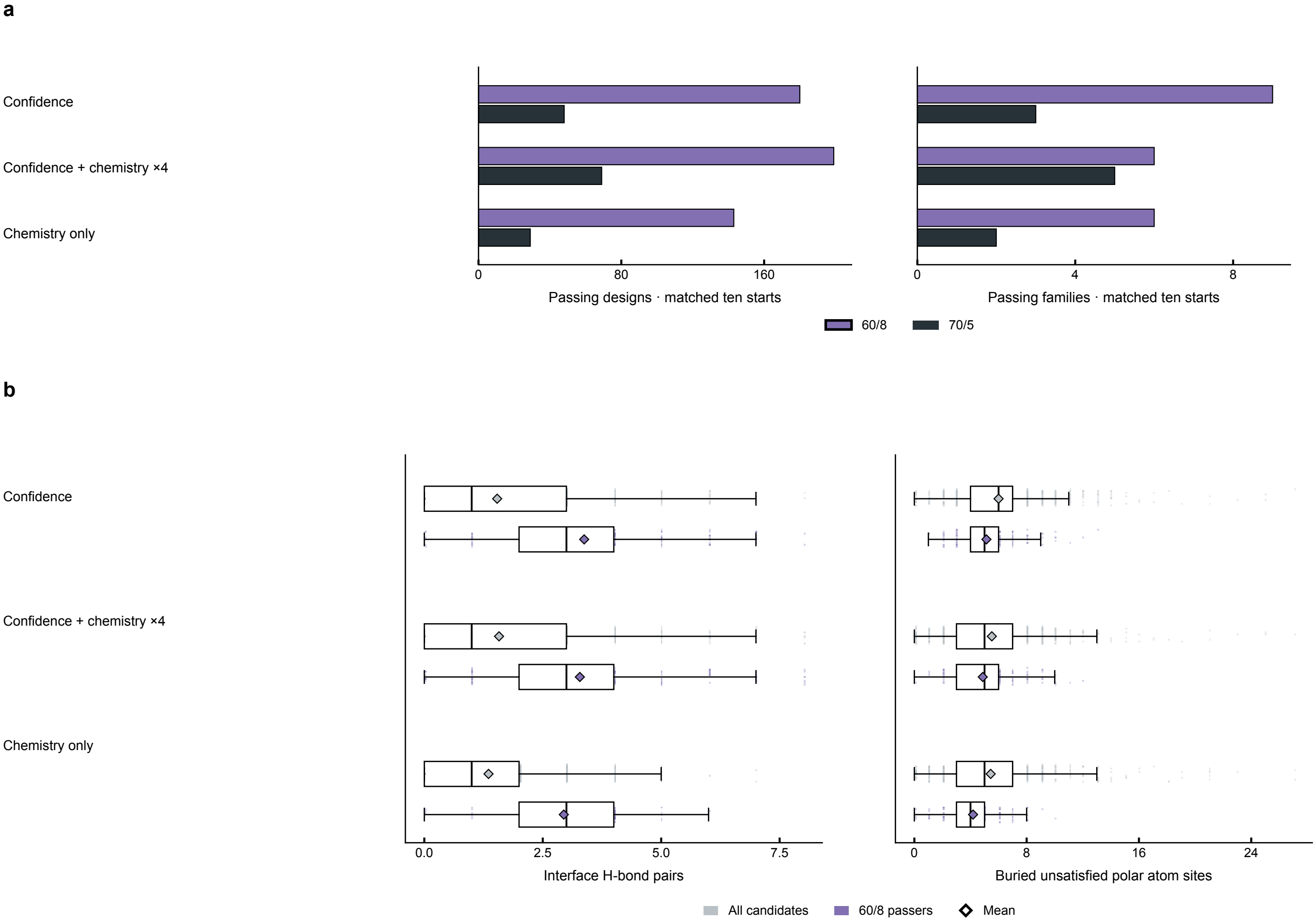


**Supplementary Figure S10 | Alternative rewards for tag interfaces**

**a,** Beam searches guided by confidence, Confidence + chemistry ×4, or chemistry alone, using the same 10 HA starting families. **b,** Distributions of hydrogen-bond pairs and buried unsatisfied polar sites for all candidates and for those that passed the broader filters. Boxes span the interquartile range, the centre line marks the median and diamonds mark means. Whiskers reach the most extreme observations within 1.5 interquartile ranges of either quartile. Points show individual measured candidates. In the order shown, chemistry measurements were available for 991, 994 and 993 proposals, including 179, 198 and 143 that passed the broader filters. Designs had to have a mean tag pLDDT ≥60, contact-interface PAE ≤8 Å and at least 5 contacting tag-core residues; the stricter thresholds were ≥70 and ≤5 Å, with the same contact requirement. The comparisons include only the candidates generated during the matched beam searches. The chemical measures describe the predicted geometry, not measured binding affinity. The complete campaign results, alternative rewards and timing definitions are in Supplementary Table S1 and the Online Methods.

### Supplementary Figure S11 · 1 of 2

**a**

#### Molecule shapes and binding site

Analyse checks the supplied chemical structure, generates candidate 3D shapes and groups similar shapes. With PDB search enabled, it also looks for matching experimental ligand structures. You can then choose shapes and their share of the design budget. It does not start protein design or predict binding.

☐ Look for experimental structures of this molecule in the PDB

**Experimental structures provide observed bound shapes; they do not establish which shape dominates in your assay. PDB search needs an internet connection.**

☐ This molecule is attached to something (a protein, a surface, a bead)

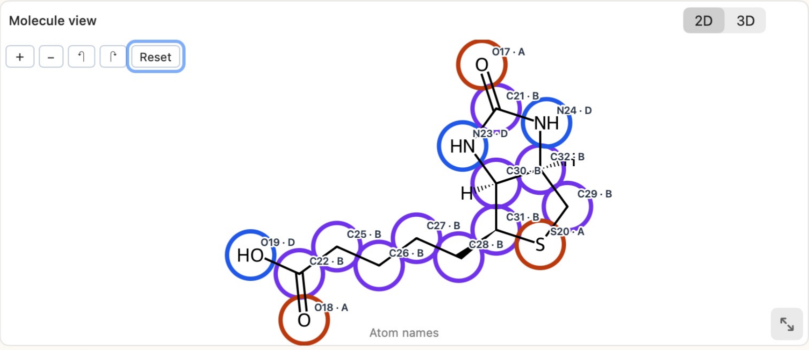


**B · Buried** | **E · Exposed** | **D · Ligand donor** | **A · Ligand acceptor** | **H · Hotspot**

Coloured rings show your atom conditions. Split rings and letter labels show multiple roles on the same atom.

Clear all atom conditions

Analyse this molecule

Inspect atoms for binding-site conditions

Inspect reads atom names and chemical roles from your SMILES and opens the condition checklist. It does not select conditions or run a design.

Bury/expose use RFD4's native solvent-accessibility bins. Hotspot asks for a contact; donor/acceptor describe the ligand atom. These conditions guide generation, not the predictor's ranking score.

Preview suggested atom conditions

Suggestions propose buried non-polar atoms, donor/acceptor roles for your supplied chemical state, and exposure of an analysed linker. They do not guess hotspots. Review the proposal before replacing your selections.

| | | | | | |
|---|---|---|---|---|---|
| S20 | ☐ Bury | ☐ Expose | ☐ Ligand donor | ☑ Ligand acceptor | ☐ Hotspot |
| C28 | ☑ Bury | ☐ Expose | ☐ Ligand donor | ☐ Ligand acceptor | ☐ Hotspot |
| C27 | ☑ Bury | ☐ Expose | ☐ Ligand donor | ☐ Ligand acceptor | ☐ Hotspot |
| C26 | ☑ Bury | ☐ Expose | ☐ Ligand donor | ☐ Ligand acceptor | ☐ Hotspot |
| C25 | ☑ Bury | ☐ Expose | ☐ Ligand donor | ☐ Ligand acceptor | ☐ Hotspot |
| C22 | ☑ Bury | ☐ Expose | ☐ Ligand donor | ☐ Ligand acceptor | ☐ Hotspot |
| O18 | ☐ Bury | ☐ Expose | ☐ Ligand donor | ☑ Ligand acceptor | ☐ Hotspot |
| O19 | ☐ Bury | ☐ Expose | ☑ Ligand donor | ☐ Ligand acceptor | ☐ Hotspot |
| N23 | ☐ Bury | ☐ Expose | ☑ Ligand donor | ☐ Ligand acceptor | ☐ Hotspot |
| C21 | ☑ Bury | ☐ Expose | ☐ Ligand donor | ☐ Ligand acceptor | ☐ Hotspot |
| O17 | ☐ Bury | ☐ Expose | ☐ Ligand donor | ☑ Ligand acceptor | ☐ Hotspot |
| N24 | ☐ Bury | ☐ Expose | ☑ Ligand donor | ☐ Ligand acceptor | ☐ Hotspot |

**b**

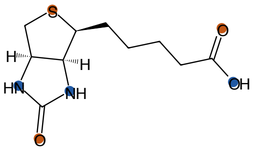


H-bond donor

H-bond acceptor

**Carboxamide attachment**

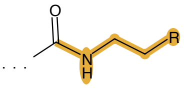


**c**

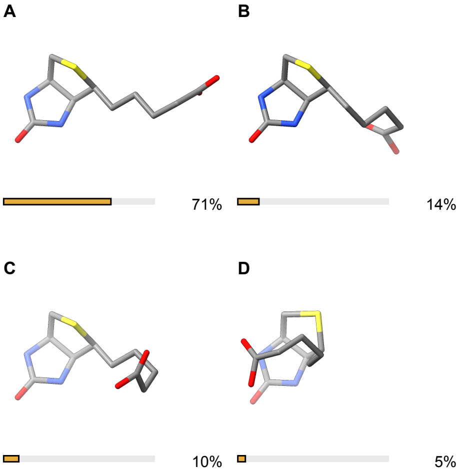


Design-budget allocation

**d**

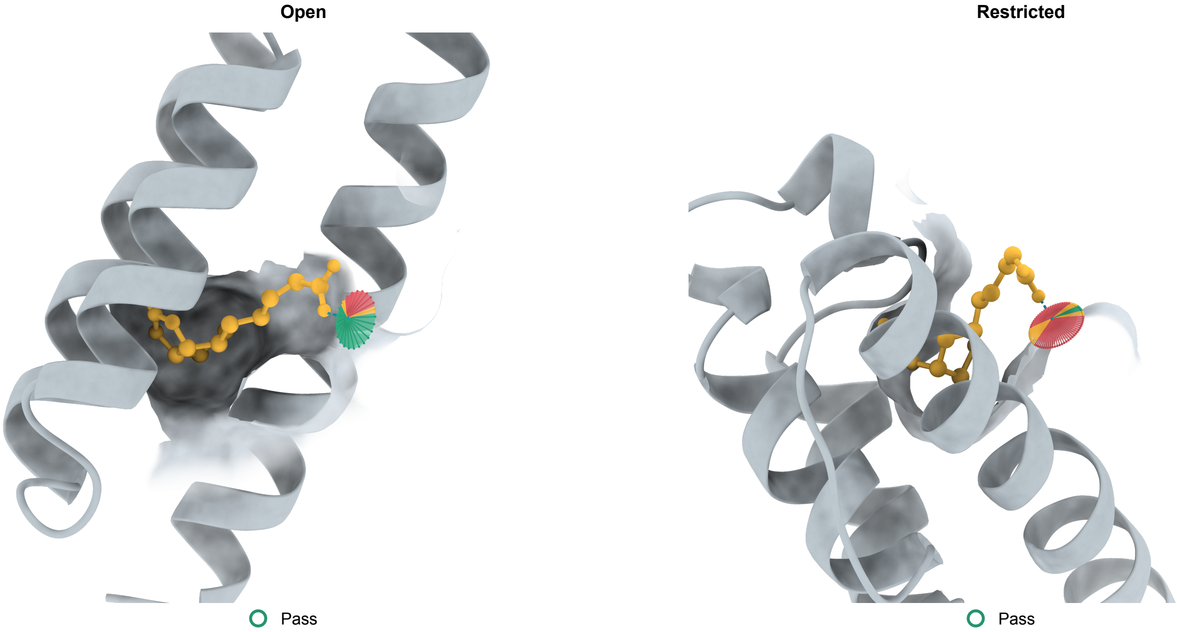


Fit + broad exit

Fit + limited clearance

Steric clash

### Supplementary Figure S11 · 2 of 2

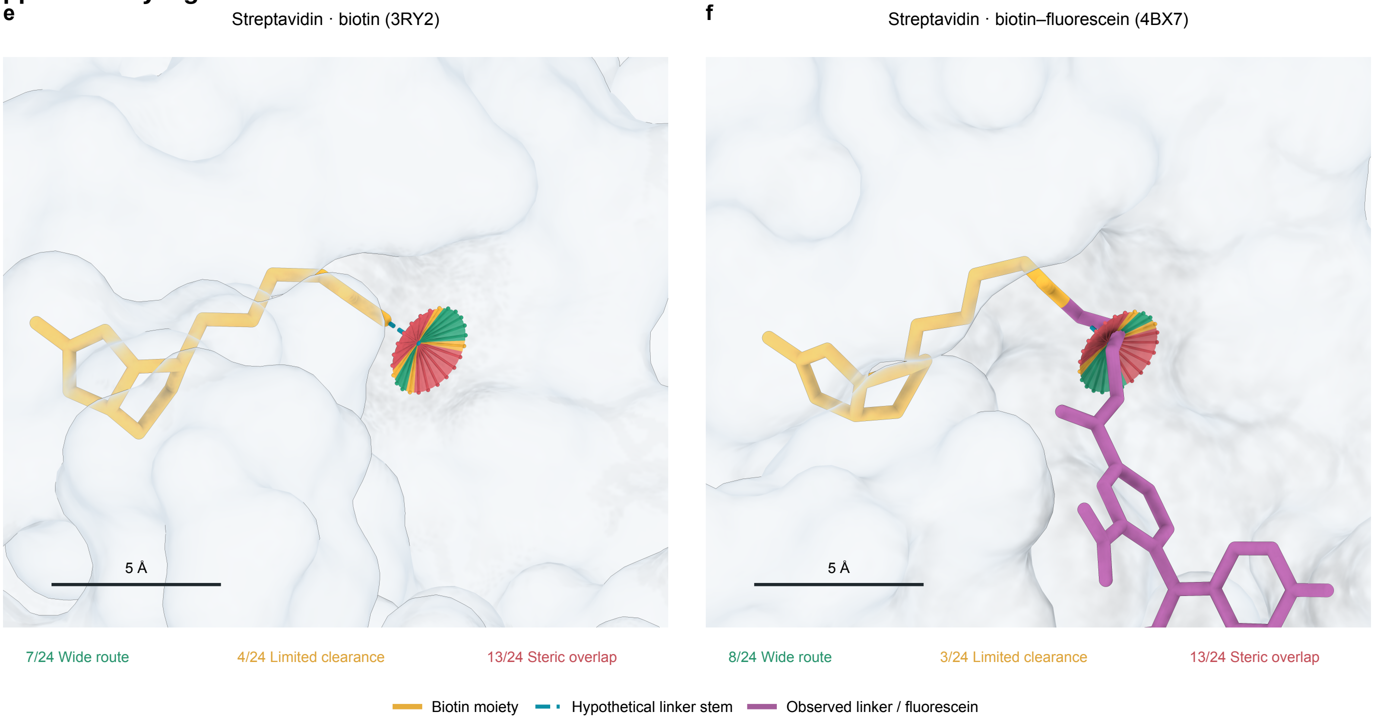


**Supplementary Figure S11 | Ligand specification and geometry**

**a,** Interface for specifying the ligand. **b,c,** Chemical roles, linker attachment and the allocation of conformers. **d,** Predicted binding pockets with hypothetical linker exits. **e,f,** Experimental structures of streptavidin bound to free biotin (3RY2) and to a biotin–fluorescein conjugate (4BX7). Green, amber and red indicate broad clearance, restricted clearance and steric overlap, respectively. Both open and restricted exits pass the linker filter if the other geometry criteria are also met. The conformer allocation weights are heuristic and do not represent populations of conformers. The experimental structures illustrate the geometry criterion rather than validating the designed pockets.

### Supplementary Figure S12 · 1 of 2

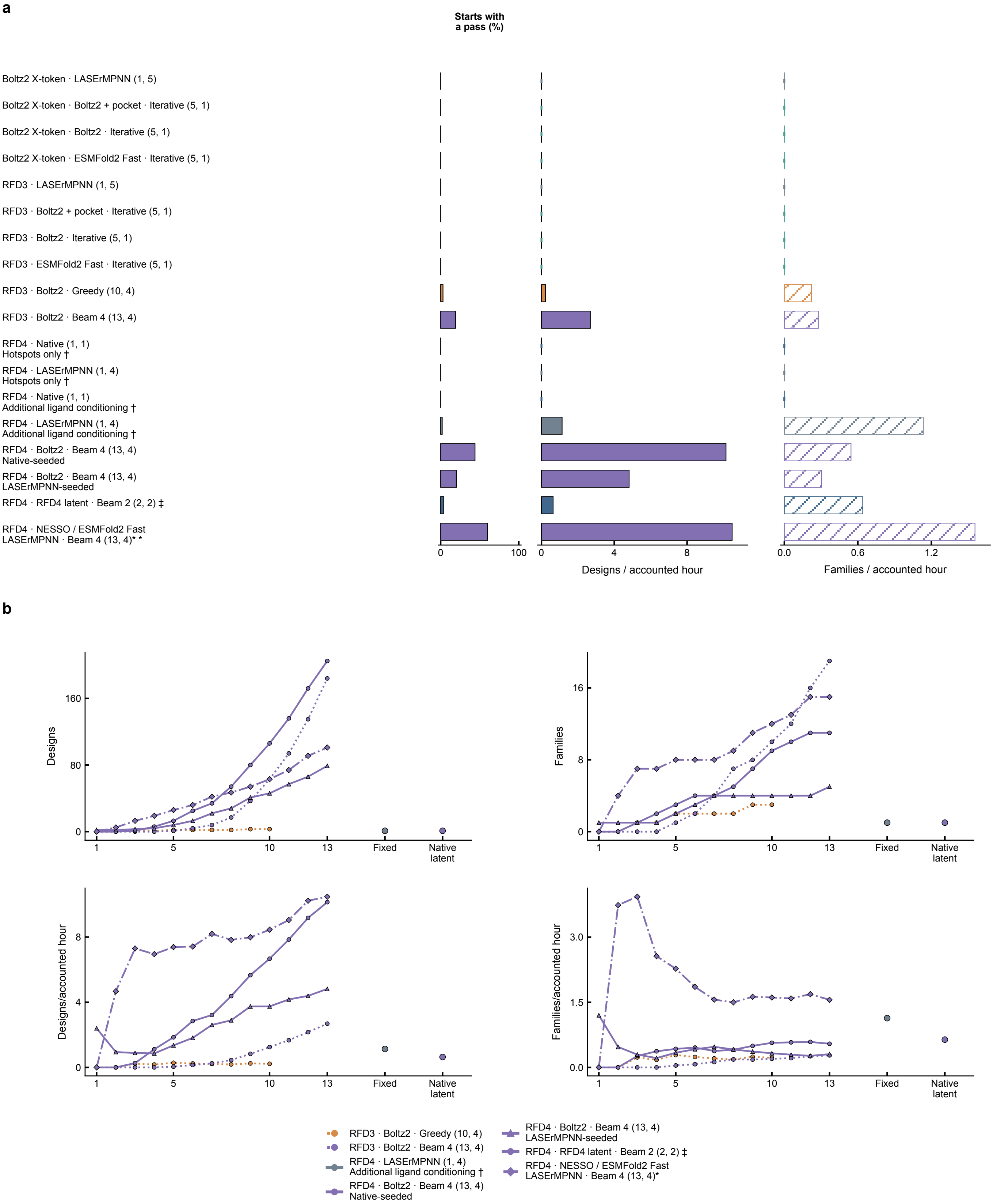

### Supplementary Figure S12 · 2 of 2

**c**

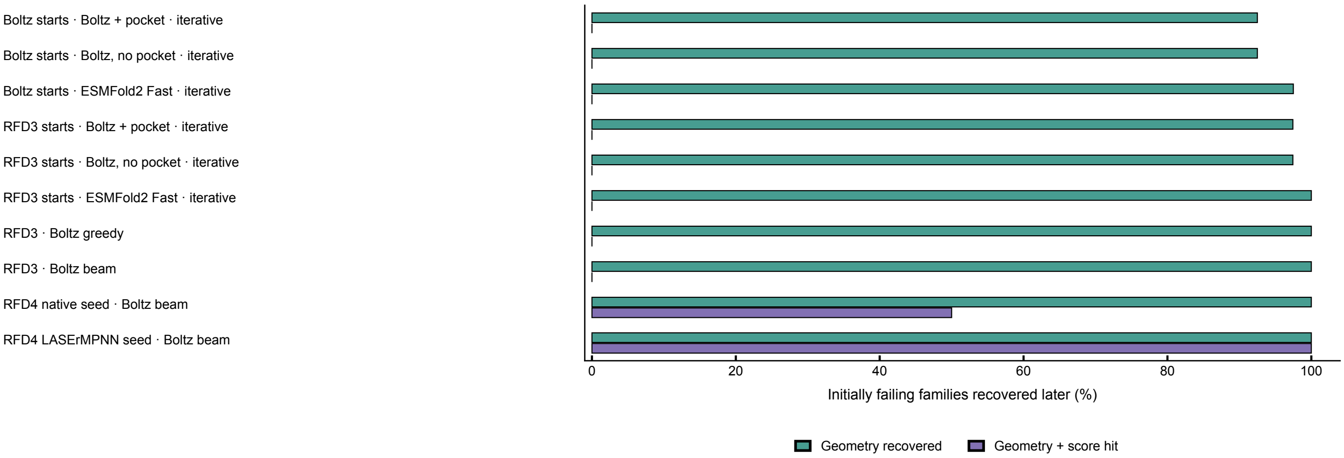


**d**

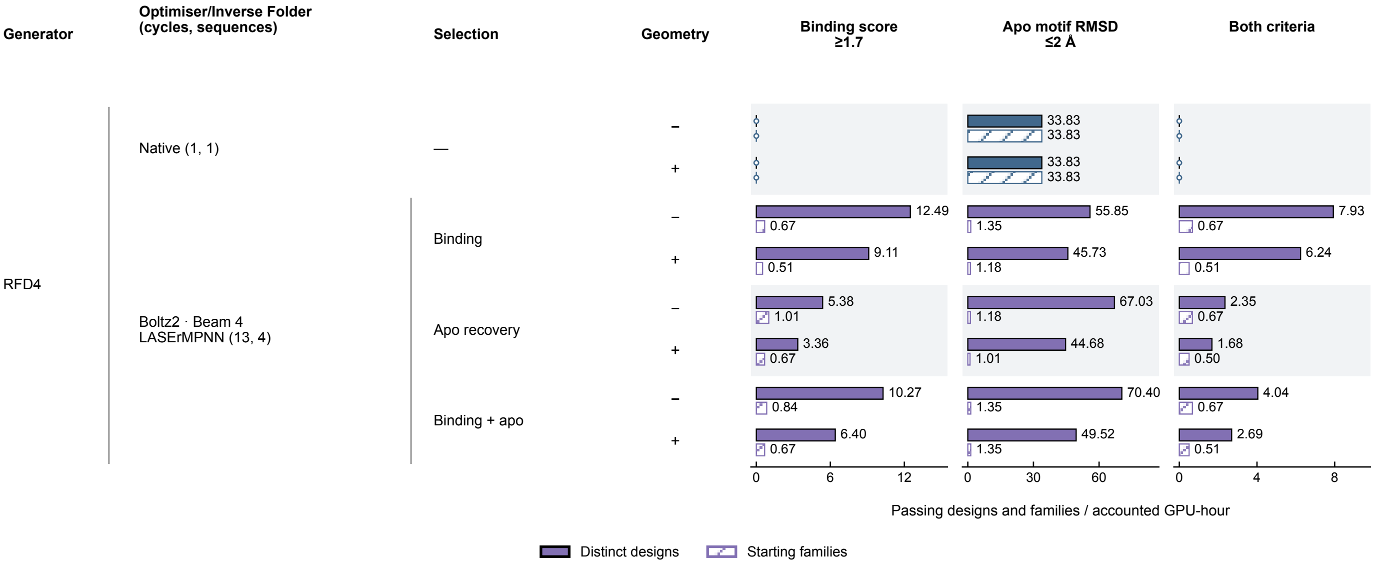


#### Supplementary Figure S12 | Ligand and motif search controls

**a,** Comparison of ligand design methods and scoring functions, including those that yielded no passing designs. **b,** Cumulative numbers of passing sequences and productive families and their respective rates through the redesign cycles. The fixed-backbone and native latent search results are plotted separately, rather than as additional cycles. † Additional ligand conditioning; ‡ search within RFD4 generative trajectories, counting the final exported designs; * ESMFold2-Fast with NESSO scoring, using a different score threshold. **c,** Recovery of starting families that did not pass the geometry filter in their first assessed cycle. **d,** Comparison of motif-scaffolding rewards with and without the geometry filter, using the same runtimes. Boltz and NESSO use different scores and thresholds, so their throughputs do not establish equivalent predictive accuracy.

33. Apple. Accelerated PyTorch training on Mac. Apple Developer documentation. Source

34. Apple Machine Learning Research. MLX: an array framework for Apple silicon. Documentation. Source

41. Fry, B. CARPdock: GPU-accelerated docking onto protein backbones. Source repository (accessed 5 October 2026). Source

42. RDKit developers. RDKit: Open-Source Cheminformatics. Documentation (accessed 6 November 2026). Source

51. Synthyra developers. ESMFold2 confidence-head training and model contracts. Training and evaluation documentation (accessed 28 October 2026). Source

57. Polizzi laboratory. LASErMPNN: ligand-conditioned protein sequence design and sidechain packing. Software. Source.

58. Passaro, S. et al. Boltz-2: Towards Accurate and Efficient Binding Affinity Prediction. bioRxiv (2025). Source.

59. Qiao, L. et al. IntelliFold-2: Surpassing AlphaFold 3 via Architectural Refinement and Structural Consistency. bioRxiv (2026). Source.

60. Zhang, Y. et al. Protenix-v2: Broadening the Reach of Structure Prediction and Biomolecular Design. bioRxiv (2026). Source.

61. OpenFold Consortium and AlQuraishi laboratory. OpenFold3. Software. Source.

62. Dunbrack, R. L. Jr. Rēs ipSAE loquuntur: What’s wrong with AlphaFold’s ipTM score and how to fix it. bioRxiv (2025), version 2. Source.

63. Taghon, G. and contributors. OpenFold3 for MLX. Software. Source.

64. Milletari, F. and contributors. ESMFold2 for MLX. Software contribution. Source.

65. javierbq and contributors. RFdiffusion3 for MLX. Software. Source.
